# *Pastri*: Haplotype-resolved detection of short tandem repeat instability using personalized genome assemblies

**DOI:** 10.64898/2026.11.27.769818

**Authors:** Suhas Rao, Caitlin F Harrigan, Peter J. Park, Vinayak V. Viswanadham

## Abstract

Short tandem repeats (STRs) expand and contract across familial generations and in somatic tissue, driving human traits and diseases. Errors linked to using a standardized reference genome (GRCh38) impede accurate detection of STR instability, but recent advances in long-read genomics now allow for personalized genome assembly (PGA) to capture a diploid set of germline alleles. Here, we benchmark how PGA-based genotyping improves analyses of STR instability by resolving shortcomings in GRCh38. We show that PGAs reduce misrepresentations of repeat expansions and failures in matching flanking sequences caused by erroneous alignments to GRCh38, removing up to 50% of GRCh38-identified candidate STR expansions. PGAs accurately phase STR alleles with precision and recall near 90% on either ONT or PacBio platforms, overcoming limitations in traditional phasing approaches. We also present strategies to model platform-specific stutter artifacts and accurately lift over STR catalogs to PGAs. Our overall approach, Pastri (<u>p</u>ersonal <u>a</u>ssembly for <u>s</u>hort <u>t</u>andem repeat inference), recalibrates *de novo* STR instability rates across reference pedigrees, showing that existing GRCh38-based estimates undercount transmissions. We reproduce previous findings on paternal bias in STR instability and increased expansion rates at long uninterrupted motif runs. Finally, Pastri resolves both germline and somatic instabilities at STR loci, identifying recurrent FGF14 STR instabilities across pedigrees and quantifying motifs’ tendencies towards somatic or germline expansion. Overall, Pastri provides accurate estimates of germline and somatic STR instability through PGAs.

## Introduction

Short tandem repeats (STRs) are repeats of 1-6 base pair (bp) motifs and collectively occupy 3% of the genome, double the genomic footprint of protein-coding regions (Tanudisastro et al., 2024; Weisburd et al., 2026). STRs influence gene expression and population-level variation in human traits, and their somatic expansions are linked to several neurological disorders, e.g., Huntington’s disease (Genetic Modifiers of Huntington’s Disease (GeM-HD) Consortium, 2019; Gymrek et al., 2016; Handsaker et al., 2025; Hannan, 2018; Hujoel et al., 2026; Kashin et al., 2026; J. H. Kim et al., 2024; Lamkin & Gymrek, 2024; Mitra et al., n.d.; Rajan-Babu et al., 2024; Zhou et al., 2022). While the pathogenic length thresholds for many disease-associated STR loci have been roughly established, long STR expansions are difficult to measure precisely. These expansions often exceed the length of short reads used in Illumina-based whole-genome sequencing (100-300 bp). Moreover, many STRs sit within regions of the genome that are often difficult to map with short reads (Uguen et al., 2024). Additionally, standardized human reference genomes, e.g., GRCh38, inadequately represent human variation at and surrounding repeat loci. These limitations hinder studies into fundamental properties of STR loci and their connection to disease.

Long-read whole-genome sequencing has emerged as a powerful tool for studying STRs, producing reads between 10 kb and 100 kb long, fully capturing expanded STR alleles. STR detection algorithms for long reads have been developed (Dolzhenko et al., 2024); however, current benchmarking studies of repeat genotypers are restricted to isolated loci with no neighboring repeats (Aliyev et al., 2026; Lougheed et al., 2025). These simplified loci do not capture the more complex sequence space of pathogenic loci: 58 out of 82 known pathogenic repeat loci fall in highly polymorphic STRs, clusters of adjacent repeats, or segmental duplications. As a result, benchmarks on simplified repeat loci can overestimate genotyper performance and provide an insufficient view of how genotypers perform in challenging, yet clinically relevant repeat regions.

Personalized genome assemblies (PGAs) can now be readily constructed from long reads to represent an individual’s (near-)complete, diploid germline genome (Cheng et al., 2026; Liao et al., 2023; Logsdon et al., 2025; Stanojević et al., 2026). Here, we show that PGAs correct many alignment- and phasing-related errors that confound repeat genotyping against a standard reference genome such as GRCh38. We analyze STR genotypes and instability across a catalog that we constructed from 332,320 GRCh38 STR loci with 3–6 bp motifs, drawn from TRExplorer v2.1 and EnsembleTR and including all 82 pathogenic loci in STRchive v2.27 (Hiatt et al., 2025). Using the Q100 diploid assembly of HG002 as a truth set (Hansen et al., 2026), we show how PGAs resolve alignment artifacts and how existing methods misreport somatic expansions due to incorrect genotyping. We also demonstrate how PGAs enable finer resolution of per-platform sequencing artifacts at repeats. Using 232 assemblies from the Human Pangenome Reference Consortium (HPRC) (Lucas et al., 2026) for population-level STR haplotypes and nine samples from the Human Genome Structural Variation Consortium (HGSVC3) (Logsdon et al., 2025), we develop *Pastri-Lift* to transfer STR catalogs across assemblies at STR loci, where existing liftover methods often fail. We then leverage PGA-based genotyping to estimate germline *de novo* mutation rates in the CEPH/Utah “Platinum Pedigree” K1463 (CEPH-1463) (Kronenberg et al., 2025) and 12 trios of different ancestries from the Genome in a Bottle (GIAB) Consortium (Zook et al., 2016), 1000 Genomes (1000 Genomes Project Consortium et al., 2010), HPRCr2, and HGSVC3. Finally, we extend our pipeline to characterize somatic instability in these cohorts and tissues from the Somatic Mosaicism Across Human Tissues (SMaHT) Network (Somatic Mosaicism across Human Tissues Network, 2026).

## Results

### Personalized genome assemblies resolve alignment difficulties that confound instability estimates near repeats

First, we examined how analyzing alignments of long reads to a reference genome, such as GRCh38, could lead to inaccurate measurements of STR expansions. We focused on two types of error: premature soft-clipping of expansions, and misalignment due to incorrect flank-matching. In premature soft-clipping, long-read aligners such as minimap2 will soft-clip reads at a certain length beyond the boundary of the repeat represented on the reference (Li, 2018). If GRCh38 represents a shorter reference repeat allele than the donor’s germline allele as determined by a PGA, then soft-clipping underestimates the repeat expansion (**Fig. 1A**). The true germline allele from a PGA allows reads to map more closely to the reference sequence, often eliminating soft-clipping and allowing the full extent of an expansion to be detected. We demonstrate a case of premature soft-clipping of reads harboring long expansions in NA19240, the child of a Yoruba trio in 1000 Genomes (**Fig. 1B**). GRCh38 represents a shorter form of the GTG repeat at locus chr2:51,805,321–51,805,437, creating a 1,819-bp soft-clip. Aligning the soft-clipped read to Haplotype 1 of the PGA allowed for a cleaner alignment, revealing a 439-bp insertion on top of a 1,088-1,090 bp germline allele. Examining all GRCh38-aligned reads mapped to STR tracts at our loci in the SMaHT p25 collection (Somatic Mosaicism across Human Tissues Network et al., 2026), we found that as the tract length grows, more expansion-harboring reads are missed, especially at repeat lengths exceeding 500 bp (**Fig. 1C**).

**Figure 1.**
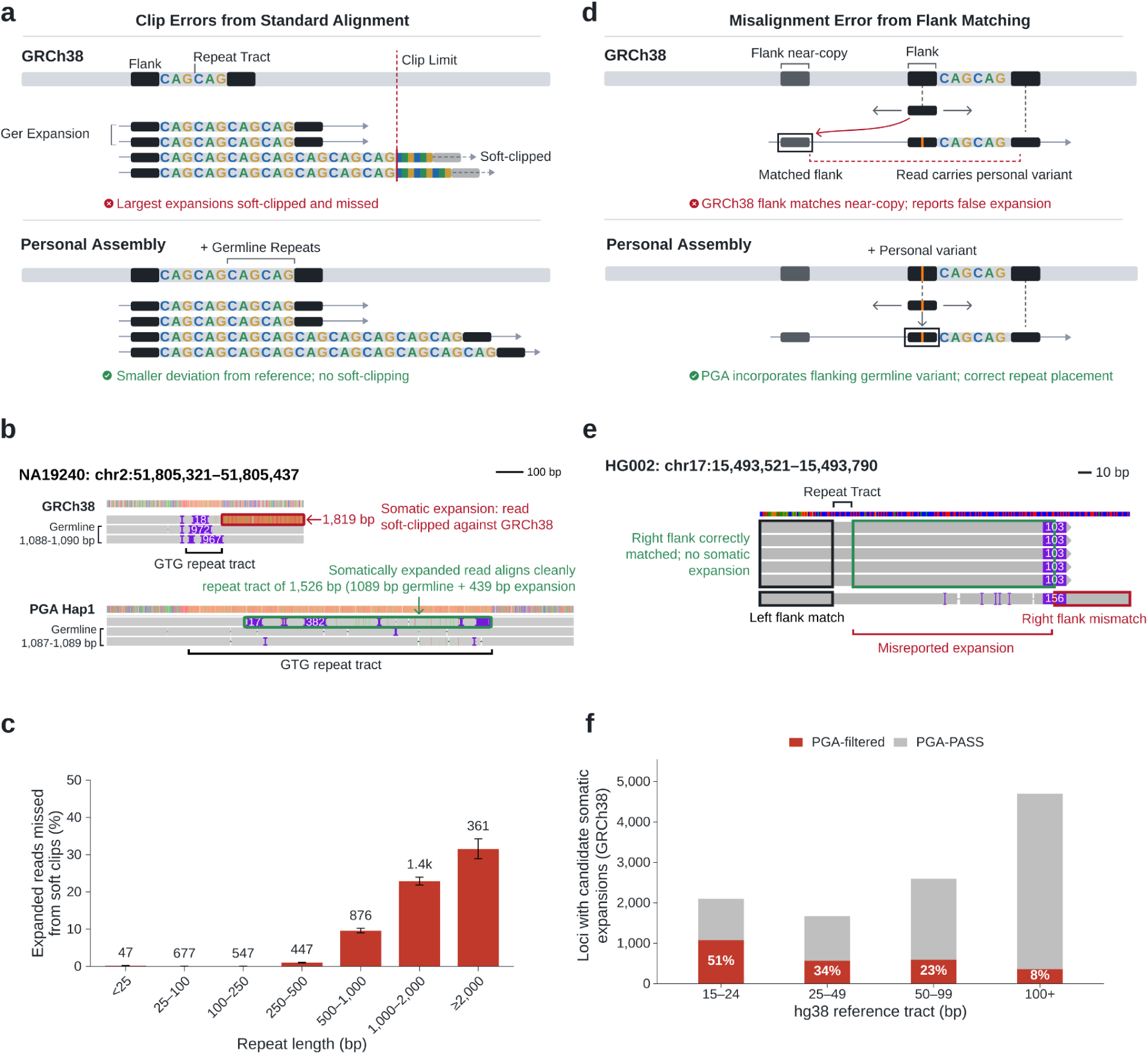
Alignment difficulties near repeats confound instability estimates; personalized genome assemblies (PGA) resolve these. a. Large expansions deviate from the reference and are prone to soft-clipping, which hides repeat-spanning reads in standard alignments. b. IGV example at the chr2:51,805,321-51,805,437 GTG repeat (NA19240, HiFi; germline allele 1,088-1,090 bp). GRCh38 produces a 1,819 bp soft clip; the PGA haplotype 1 read aligns through with a 1,526 bp insertion (+439 bp over the germline). c. Percentage of expanded reads soft-clipped against GRCh38, by tract length (Wilson 95% intervals; SMaHT HiFi, 14 donors, 151 samples). Soft-clipping is rare below 250 bp but affects 22.9% of expanded reads at 1-2 kb and 31.5% above 2 kb. d. Reference flanks often contain germline variants in polymorphic regions, so flank anchoring misplaces the flank and yields false-positive somatic calls. e. IGV example of GRCh38 flank misanchoring that produces a misreported expansion; with the flank matched correctly, no expansion is called. f. Candidate somatic expansions on GRCh38 (at least 3 reads at least 2 motif units beyond their TRGT-genotyped allele; 9 donors with Verkko assemblies) that are PGA-filtered (red) or PGA-PASS (grey), by GRCh38 tract length. The PGA-filtered share is 51% at 15-24 bp and falls to 8% at 100 bp or more.

Next, we assessed errors from incorrectly matching the flanking sequence of the reference allele. STR flanks themselves are often low-complexity sequences (Zhang et al., 2024), and subtle differences between the reference and personal germline flanks may lead a genotyping algorithm to incorrectly choose suboptimal distal sequences on the read that adhere more closely to the reference genome sequence than the true germline. Subsequently, a long inter-flank sequence will be falsely identified as an expansion (**Fig. 1D**). We identified such examples within HG002 (**Fig. 1E**). A PGA avoids flank-mismatch errors by correctly representing all potential flank options, some of which may not be available in the reference sequence (**Fig. 1D**). Using PGAs of 9 SMaHT donors with Verkko assemblies, we measured how many repeat expansions involving motifs of different lengths would be filtered out (“PGA-filtered”) because the candidate somatic expansion was accurately resolved as germline repeat sequence when mapped to the PGA. Regardless of motif size, repeat alleles 15-24 bases in length harbored the most PGA-filtered candidates (**Fig. 1F**), and the fraction of PGA-filtered candidates decreased with increased repeat length. This trend suggests that longer repeats are as readily distinguishable by their flanking sequences on GRCh38 as they are in a PGA, making them easier to resolve. However, reference repeat sequences less than 50 bases long account for a majority of candidate loci in our catalog (Supplementary Fig. S1). As most of the PGA-filtered candidate expansions fall within these reference repeat sequences, we conclude that flank-mismatch errors due to GRCh38 are a significant source of false-positive somatic repeat expansion identifications for approaches relying on GRCh38-aligned reads.

### Personalized genome assemblies overcome difficulties in phasing repeat alleles

Algorithms to detect somatic mutations from long-read WGS increasingly employ phasing (Gao et al., 2026; Keskus et al., 2025; J. Kim, 2026; Simpson, 2024), which involves assigning reads supporting a candidate somatic mutation to one of the two germline haplotypes. A common phasing strategy is to cluster reads into haplotypes expected to have the same repeat allele length (“length-based clustering”, **Fig. 2A**). In the presence of sequencing errors or somatic expansion and contractions, length-based clustering is vulnerable to misphasing when there are not two clear clusters of repeat tract lengths (**Fig. 2A**). We observe an example of a length-based clustering failure in the GIAB HG002 sample where repeat expansion length is incorrectly estimated, leading to a discordant haplotype based on the assembly-defined alleles (**Fig. 2B**). An alternate common phasing strategy involves exploiting the length of reads to physically link germline heterozygous alleles on the same read to identify haplotypes (Supplementary Fig. S2). While this approach has high specificity (Bohrson et al., 2019), physical linkage relies upon a locally high density of germline heterozygous mutations, which varies by ancestry (Logsdon et al., 2025). While density of heterozygous sites near all STR loci was similar to genome-wide rates, pathogenic loci showed noticeable depletion (Supplementary Fig. S3).

**Figure 2.**
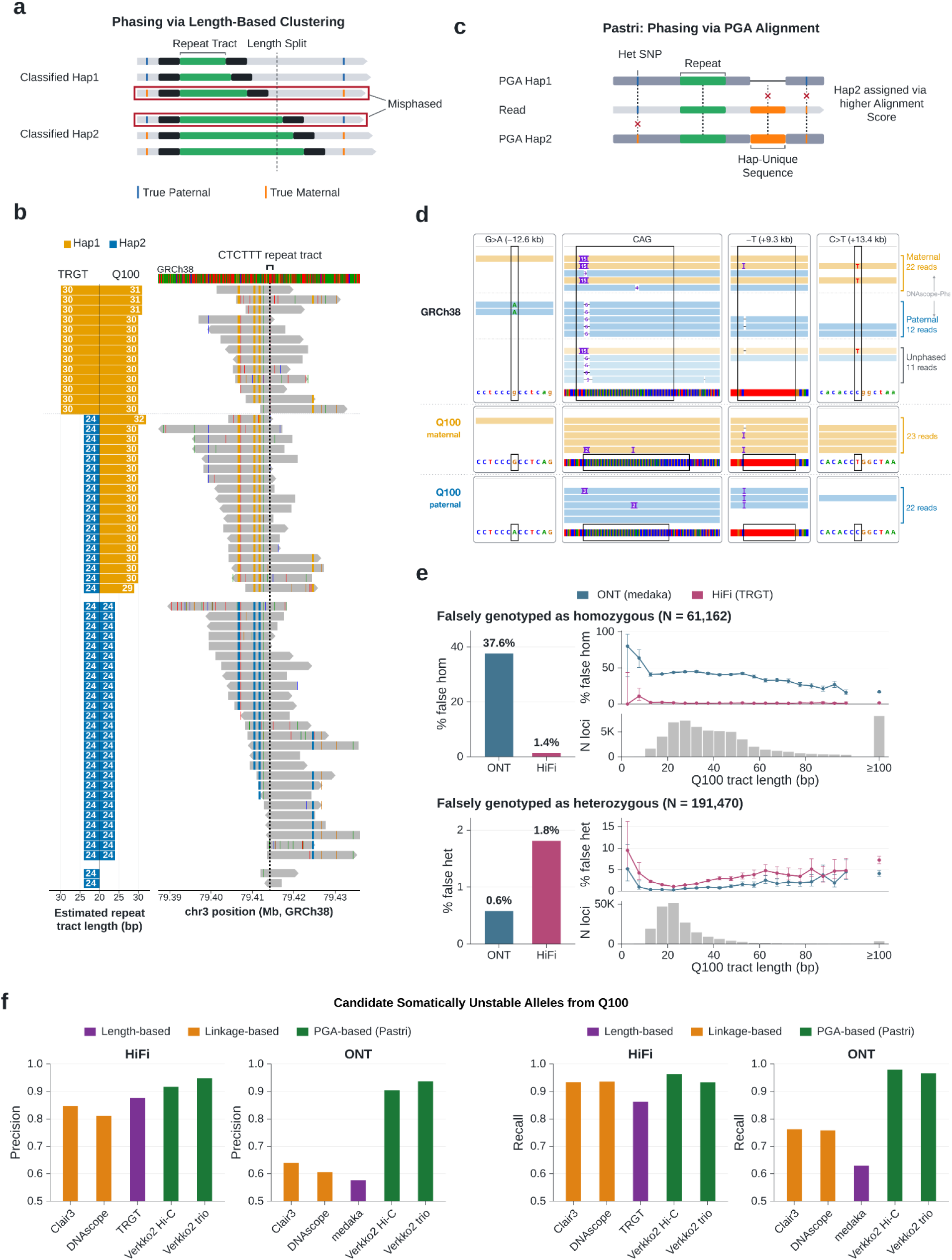
PGA phasing vs. existing genotypers. a. A diagram of length-based genotyping, in which it misphases true somatic expansions and contractions. b. An example in HG002 where length-based genotyping (TRGT) fails to phase reads by underestimating germline repeat tract lengths. c. Diagram of assigning reads to each haplotype of a personalized genome assembly separately. Haplotype assignment is chosen based on which alignment receives the higher alignment score. d. An example in HG002 where linkage-based phasing (DNAscope SNVs with WhatsHap haplotagging) fails to phase reads at the Huntington’s CAG expansion locus, with both misphased and unphased reads. e. Incorrect zygosity calls by TRGT (PacBio) and medaka (ONT) against Q100 truth, with sequence deviations flagged beyond length. GIAB HiFi + ONT read sets used for this analysis were not used in Q100 polishing. f. Incorrect somatic allele calls (>5% of reads showing at least 2 motif deviations from assigned germline) based on true Q100 allele lengths. SNPs were called with (1) Clair3 or (2) DNAscope Hybrid, then reads were assigned with WhatsHap haplotag. PGAs used were HPRCr2’s Verkko v2.2.1 trio-phased assembly (July 2024), and the T2T Consortium’s HG002 v1.1 polishing development assembly with Hi-C phasing only (Feb 2025). Genotypers used were TRGT for PacBio and medaka for ONT.

We propose that a PGA would represent not only heterozygous variants represented in population databases but also unique and more complex heterozygous variants, allowing for a more exact matching of long reads to germline alleles. We developed Pastri (<u>p</u>ersonal <u>a</u>ssembly for <u>s</u>hort <u>t</u>andem repeat inference), a pipeline to apply PGAs towards germline and somatic STR detection (**Fig. 2C**). Using high-quality PGAs of HG002 from the Q100 project (Hansen et al., 2026), we found that Pastri assigned parental-allele-of-origin to all 45 reads at the Huntington’s CAG locus, including 11 which were unphased and 2 misphased on GRCh38, allowing for a more complete representation of parentally-inherited repeat alleles (**Fig. 2D**). Moreover, Pastri allowed clearer distinction of the parental alleles, a 107-bp repeat allele from the mother and 86-bp allele from the father, versus the 92-bp allele in GRCh38.

Thus, long insertions from maternally-phased, GRCh38-aligned reads at the repeat locus were determined to be part of the germline sequence based on the PGA, resolving shorter somatic insertions on both haplotypes.

We further measured how often Q100 PGAs of HG002 would flag sites falsely genotyped as homozygous (i.e., the locus contains two different germline alleles) or heterozygous (i.e., the locus contains one germline allele on both genome copies) based on poor alignments to GRCh38. We evaluated two length-based clustering algorithms: medaka (Aliyev et al., 2026) and TRGT (Dolzhenko et al., 2024), taking the Q100 genotypes as ground truth. The most common mis-genotyping occurred using medaka on ONT reads, at loci heterozygous on Q100 (**Fig. 2E**). ONT reads contributed to more false homozygous genotypes than PacBio reads, regardless of the length of the Q100 repeat tract. False heterozygous genotypes were much rarer across either ONT (0.6%) or PacBio (1.8%), rising only at the tails of the repeat tract length.

Because somatic repeat expansions occur on top of the existing germline tracts, genotyping errors propagate downstream to increase errors in somatic allele calling. To estimate the severity of this effect, we benchmarked how various STR genotyping methods, run with GRCh38 as a reference, performed when recovering true Q100 alleles as a reference. In addition to medaka and TRGT, we evaluated two linkage-based phasing approaches: Clair3 (Zheng et al., 2026) and DNAscope (Freed et al., 2022), as well as Pastri (**Fig. 2F**). In place of GRCh38, Pastri was evaluated using two different PGAs, both constructed using Verkko2 (Antipov et al., 2025) with either Hi-C data or trio data. For expanded alleles at Q100 heterozygous loci, length-based and linkage-based algorithms performed better on HiFi than ONT. In contrast, Pastri displayed high precision and recall across both sequencing platforms (**Fig. 2F**). Overall, we concluded that PGA-based genotyping can improve somatic repeat instability detection by reducing mis-phasing and is robust to sequencing technology.

### Platform-specific artifacts hinder the detection of natural repeat interruptions and long expansions

Natural interruptions in repeat sequences can influence the expansion rates of pathogenic loci and severity of expansion-driven disease (Aston & Dion, 2025; Genetic Modifiers of Huntington’s Disease (GeM-HD) Consortium, 2019). However, sequencers and DNA amplification can cause “stutter” at repetitive sequences, where erroneous short sequences are repeated on the same read (Gymrek, 2016; Hujoel et al., 2026; Sehgal et al., 2024; Sina Booeshaghi & Pachter, 2022; Willems et al., 2017). While long-read error rates at homopolymers are well documented (Delahaye & Nicolas, 2021; Hansen et al., 2026; Wenger et al., 2019), repeats at larger motif units remain poorly characterized. We analyzed stutter by building a model that segments each reference locus into uninterrupted runs of repeat units and the scattered, natural interruptions between them (**Fig. 3A**). We then leveraged personalized assemblies to increase the set of confidently phasable alleles for training two models: a repeat-unit model for reads containing whole-repeat-unit variation, and an interruption model for non-whole-repeat-unit indels (**Fig. 3B**). We applied the HG002 Q100 assembly to examine deviating reads across HiFi, ONT, Illumina, and Element.

**Figure 3.**
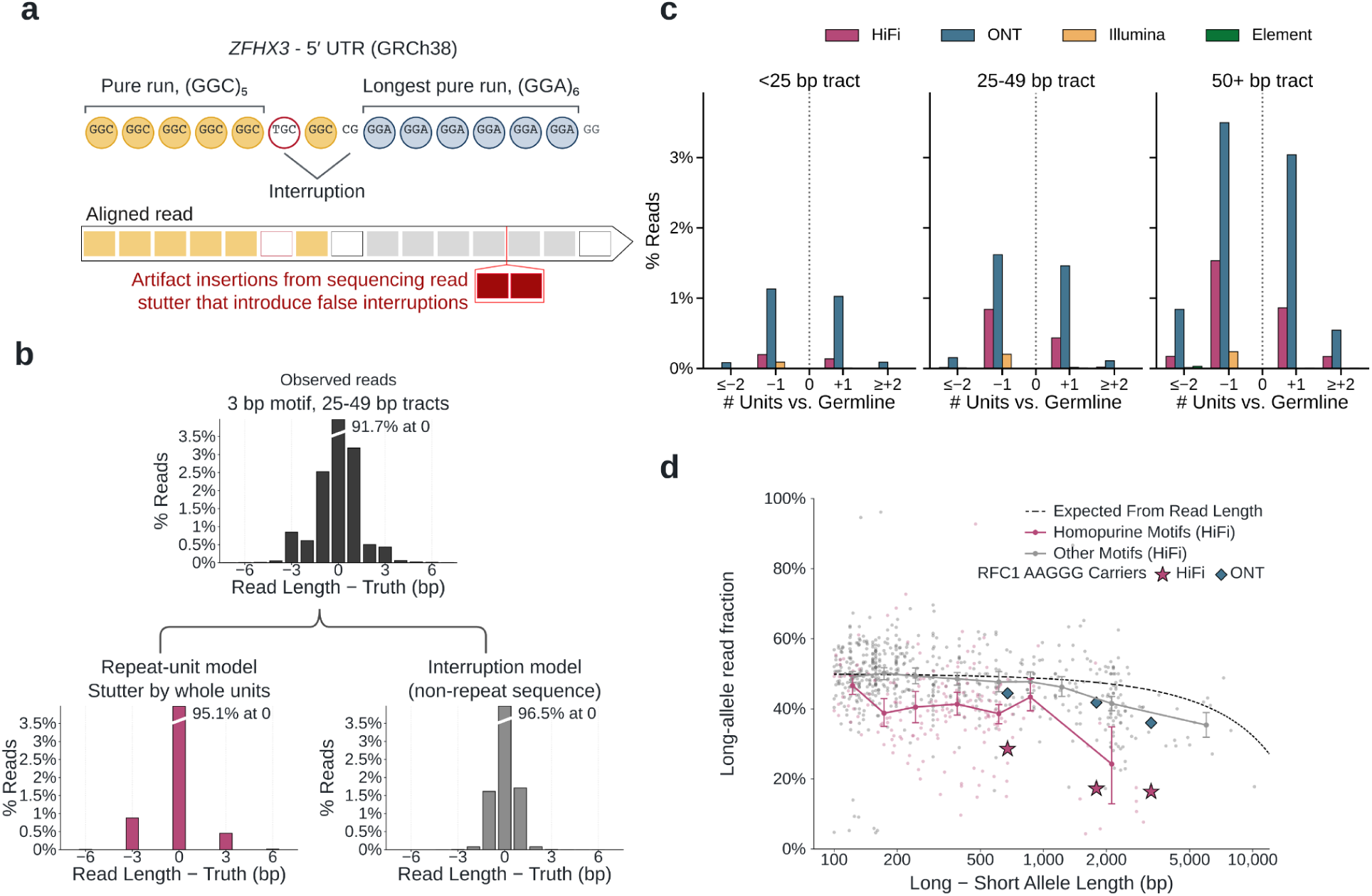
Sequencing error profiles. a. Example at the ZFHX3 5′ UTR. A pure (GGC)5 run, a TGC interruption, and the longest pure run, (GGA)6. In the aligned read, false insertions from sequencing-read stutter introduce false interruptions. b. We separately model platform error as repeat-specific stutter vs. scattered indels, which contribute disproportionately to observed read deviations. c. Percent of HG002 reads differing from Q100 truth by whole repeat units at 3 bp-motif repeats (32,633), by tract length. Contractions outnumber expansions in HiFi, ONT, and Illumina but not Element; at 50+ bp, -1 unit occurs in 3.5% (ONT), 1.5% (HiFi), 0.24% (Illumina), and <0.01% (Element). d. Homopurine motifs (A/G or C/T only) lose expanded-allele reads in HiFi. Long-allele share of HiFi spanning reads at heterozygous alleles in HPRCr2 (STRchive v2.27 loci; 765 calls whose alleles differ by ≥100 bp, 226 samples, 30 loci). Points are calls; lines are pooled shares per allele-length bin, with 95% bootstrap intervals over calls. Alleles with a long homopurine allele (magenta) have lower coverage of that allele than alleles of other motifs (grey), and than expected from read length alone (dashed line; median HiFi read 19.8 kb) in every bin. At 1,500–3,000 bp the pooled share is 24% (9 homopurine calls) vs 42%. *RFC1* (AAGGG motif) carriers HG01175, HG04228, and NA20752 had long alleles (>500 bp) with a read share of 16–29% on HiFi (stars) and 36-44% on ONT (diamonds).

We analyzed autosomal loci with identical tract sequence on both Q100 haplotypes. Controlling for motif and total tract length, interrupted tracts exhibited fewer deviating reads than uninterrupted tracts, and the relative rates varied by platform. HiFi sequencing on interrupted tracts had 0.33× (0.31-0.35, 95% CI) the number of reads deviating by ±1 repeat unit as uninterrupted tracts, while the ratio for ONT was 0.87× (0.84-0.91, 95% CI, Supplementary Fig. S4). Relying on allele length rather than separating repeat motifs from interruptions would obscure these platform-specific patterns, underscoring the need for run-aware error modeling.

We quantified platform-specific stutter propensity using the repeat-unit model and Q100 ground truth. Across 32,633 trinucleotide loci per platform, after removing reads from individual-specific paralogs and other locus- and read-level artifacts (<u>Supplementary Methods</u> <u>S4.2–S4.3</u>, Supplementary Fig. S5), whole-repeat-unit deviations were biased towards contractions in HiFi (62%), ONT (52%), and Illumina (93%), but not in Element (38%) (**Fig. 3C**). We also observed that short-read platforms had elevated substitution rates immediately after sequencing a repeat, extending previous reports on A, AC, and AT repeats in plasmids using PCR-free Illumina libraries (Fungtammasan et al., 2015; Jeanjean et al., 2025). For tracts 50 bp or longer, the substitution rate in the 20 bp after the repeat was 1.6-2.2× (Illumina) and 2.1-6.5× (Element) the rate of substitution in the 20 bp before the repeat, adjusted for read position (Supplementary Fig. S6; <u>Supplementary Methods S4.5</u>). As flanks are essential for identifying repeat tracts, adjusting for these error profiles is necessary for robust repeat identification.

We identified additional platform-specific artifacts that cause dropout of repeat expansions. From HPRCr2 HiFi genotype calls, we found that HiFi data exhibit allelic dropout of expanded alleles from GA-rich motifs, generalizing an observation previously made in HiFi WGS (Tesi et al., 2024) to other homopurine loci and establishing that dropout further magnifies as the length of the expanded allele increases. In *RFC1* AAGGG expansion carriers from HPRCr2 (Lucas et al., 2026), 16-29% of HiFi reads captured the expanded allele versus 36-44% of ONT reads (Fig. 3D). Platform-specific allelic dropout impacts accurate estimation of repeat expansions and has implications for clinical study design, as it may hinder identification of disease-associated long alleles.

Analyzing HG002, reads that lost an interruption through a single-base substitution had low base quality at the interruption site: below Q30 in 78.0% of HiFi and 95.7% of ONT losses, against about 5% in interruption-preserving reads (Supplementary Fig. S7; <u>Supplementary Methods S4.6</u>). At 3,315 sites, both long-read platforms recurrently gained the same non-motif segment, mostly a one-base insertion or deletion in a long homopolymer at the end of a motif run; at 84% of these sites, no Illumina or Element read supported the gain (Supplementary Fig. S8; <u>Supplementary Methods S4.7</u>). We used this signal in *Pastri* at loci that read phasing could not resolve, by discounting edits from bases below Q40 when comparing each read’s repeat tract with candidate alleles (Supplementary Fig. S9). Germline interruption structures and these sequencing artifacts at interruptions provide us with additional signals to leverage during our read-level genotyping (in the absence of a PGA).

### Liftovers of STR catalogs introduce errors in locating unstable repeats

To perform cross-PGA analyses of STR instability, loci must be compared across different genomic coordinate systems. Many traditional STR catalogs, for example TRExplorer (Weisburd et al., 2026), EnsembleTR (Ziaei Jam et al., 2023), and STRchive (Hiatt et al., 2025), are annotated using GRCh38. Coordinate liftover is typically applied to re-map annotations between assemblies. However, in many genomic locations, a repeat unit can be arbitrarily placed at multiple locations and still achieve the same alignment score, making liftover approaches error-prone in repetitive regions and at segmental duplications. We investigated simple STRs (those which have no other repeat unit within 250 bp), as well as three classes of complex STRs: polymorphic STRs, loci whose allele-length SD is at least 0.5 repeat units (Danzi et al., 2025), variation clusters (STRs surrounded by other polymorphic sequence) (Weisburd et al., 2026), and segmental duplications. We found that complex STRs are overrepresented in pathogenic loci (**Fig. 4A**), implying that the most clinically important loci are also the most challenging to reliably liftover.

**Figure 4.**
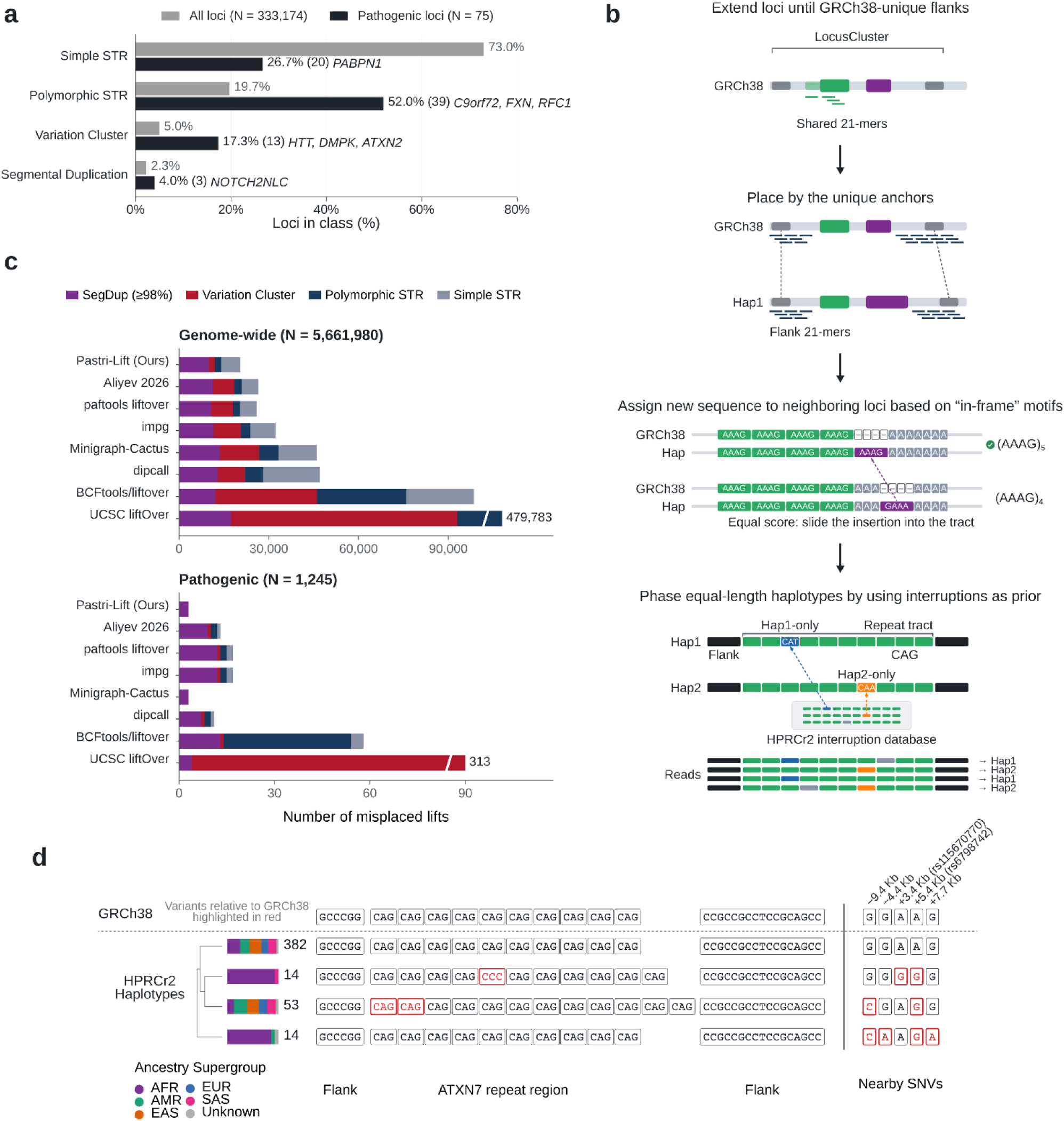
Existing liftover methods struggle near STRs, requiring a new approach for cross-assembly comparisons. a. Pathogenic STRs are biased towards difficult regions. Of 75 STRchive v2.27 loci with 3-6 bp motifs in our 332,320-locus catalog, 26.7% are simple STRs versus 73.0% of all loci (Fisher odds ratio 0.13), and more are polymorphic STRs (52.0% vs 19.7%) or variation clusters (17.3% vs 5.0%). b. Repeat-aware liftover as implemented in Pastri-Lift. Loci are extended until they share no 21-mers with their flanks, clustered, and anchored by unique 50 bp flanks (98% identity), with collinear 21-mer chains as a fallback; clusters are split back into motif loci by a TRF-style scan. c. Misplaced lifts of the catalog onto 18 Verkko haplotypes of 9 HGSVC3 samples (5,661,980 haplotype-loci; 1,245 at 75 pathogenic loci). *Pastri*-*Lift* misplaces 0.36% genome-wide (*paftools* 0.46%, *impg* 0.57%) and 3 of 1,245 pathogenic loci, all at GOLGA8A (Minigraph-Cactus 3, dipcall 11). d. ATXN7 CAG repeat haplotypes in 463 HPRCr2 haplotypes: a UPGMA tree from 222 flanking variants gives clades of at least 8 haplotypes. The (CAG)4 CCC (CAG)6 allele is the most common allele of a 14-haplotype clade (13 AFR, 1 SAS); all 9 CCC carriers support the derived allele at *rs115670770*.

We created Pastri-Lift, a liftover approach designed to resolve these challenges and annotate STRs accurately on a PGA (**Fig. 4B**). *Pastri-Lift* (**Methods**) overcomes low-complexity context by extending a large window outward from a locus to find 50 bp anchors unique across GRCh38. We found these anchors to be highly conserved (>88% across all haplotypes in our cohorts), which made this strategy effective for confidently placing repeats within GRCh38 and a PGA. For the remaining haplotypes in which an anchor was unmatched, locus placement was attempted in the PGA using the longest collinear chain of 21-mers found in the locus’s GRCh38 flanks (**Fig. 4B**).

*Pastri-Lift* misplaced the fewest catalog loci genome-wide (0.36%) and tied Minigraph-Cactus at pathogenic sites (3 of 1,245), in liftovers from GRCh38 to PGAs compared to other approaches (**Fig. 4C**). Although PGAs recovered repeat alleles more accurately than GRCh38, assembly in repetitive regions remains error-prone, particularly with low sequencing coverage or lack of orthogonal assays. Therefore, when identifying potentially misassembled STR loci, we performed read-based genotyping. Potential genotypes were corrected according to the technology-specific sequencing stutter error rates we previously estimated (**Fig. 3**). STR boundaries were then defined within the PGA coordinates by extending each tract over adjacent exact copies of its motif (<u>Supplementary Methods S1.1</u>). We also found that clustering on interruption patterns, in addition to repeat tract length, was helpful for separating haplotypes accurately. Interruption patterns were more unique in longer repeat tracts (Supplementary Fig. S10) and have been associated with ancestry supergroups (Rajan-Babu et al., 2026), as we illustrate in HPRC data at the ATXN7 locus (**Fig. 4D**). Overall, our approach for lifting GRCh38 catalogs to PGAs enables accurate annotation transfer and improved genotype inference at pathogenic and non-pathogenic loci.

### PGAs and error modeling improve estimation of de novo repeat instability

Alignment and phasing difficulties affect accurate estimation of *de novo* repeat instabilities across family trees. A recent analysis of *de novo* STR instabilities within trios from the “Platinum Pedigree” CEPH/Utah K1463 (CEPH-1463) (Porubsky et al., 2025) applied a length-based genotyping pipeline across four generations to identify *de novo* recurrent germline mutations at tandem repeat locations. Using Pastri, we resolved inheritance and *de novo* mutational patterns at repeats previously missed in CEPH-1463. For example, at chr13:56,999,093 in NA12879, the published pipeline rejected a one-unit (TTA)_15_ to (TTA)_16_ expansion as a result of incorporating GRCh38-based flanking sequence into genotyping. A paternal read with (TTA)15 units was incorrectly scored as matching the child’s *de novo* allele; Pastri’s genotyping via PGA accurately resolved this read and validated the call with Element reads (Supplementary Fig. S11). Element was used for validation due to its superior accuracy near homopolymers versus other whole-genome-sequencing platforms (Arslan et al., 2024).

Pastri similarly rescued several de novo mutations within multiple members of G3 (third generation) in CEPH-1463 (**Fig. 5A**). Our calls included 54 of the 59 *de novo* calls Porubsky et al. published for G3 at our loci and a further 148 orthogonally-validated calls not in their set (Supplementary Fig. S12). Of the five published calls we did not make, one was supported by short reads, two were contradicted, and two were too long to be assessed. We estimate between 12 and 72 de novo STR mutations (validated by Element or G4-transmission) per G3 donor from CEPH-1463 at our loci, many more than the 3-10 per donor from previously published callsets (Kronenberg et al., 2025; Porubsky et al., 2025). We identified 66 loci that were recurrently mutated in more than one CEPH-1463 individual, where at least one event could be validated via Element or G4-transmission. Further applying our pipeline to 12 public trios across GIAB, Human Genome Structural Variation Consortium (HGSVC3), 1000 Genomes, and HPRC, for which no prior *de novo* rates have been established, we estimate 4–56 validated *de novo* repeat instabilities per child (**Fig. 5A**).

**Figure 5.**
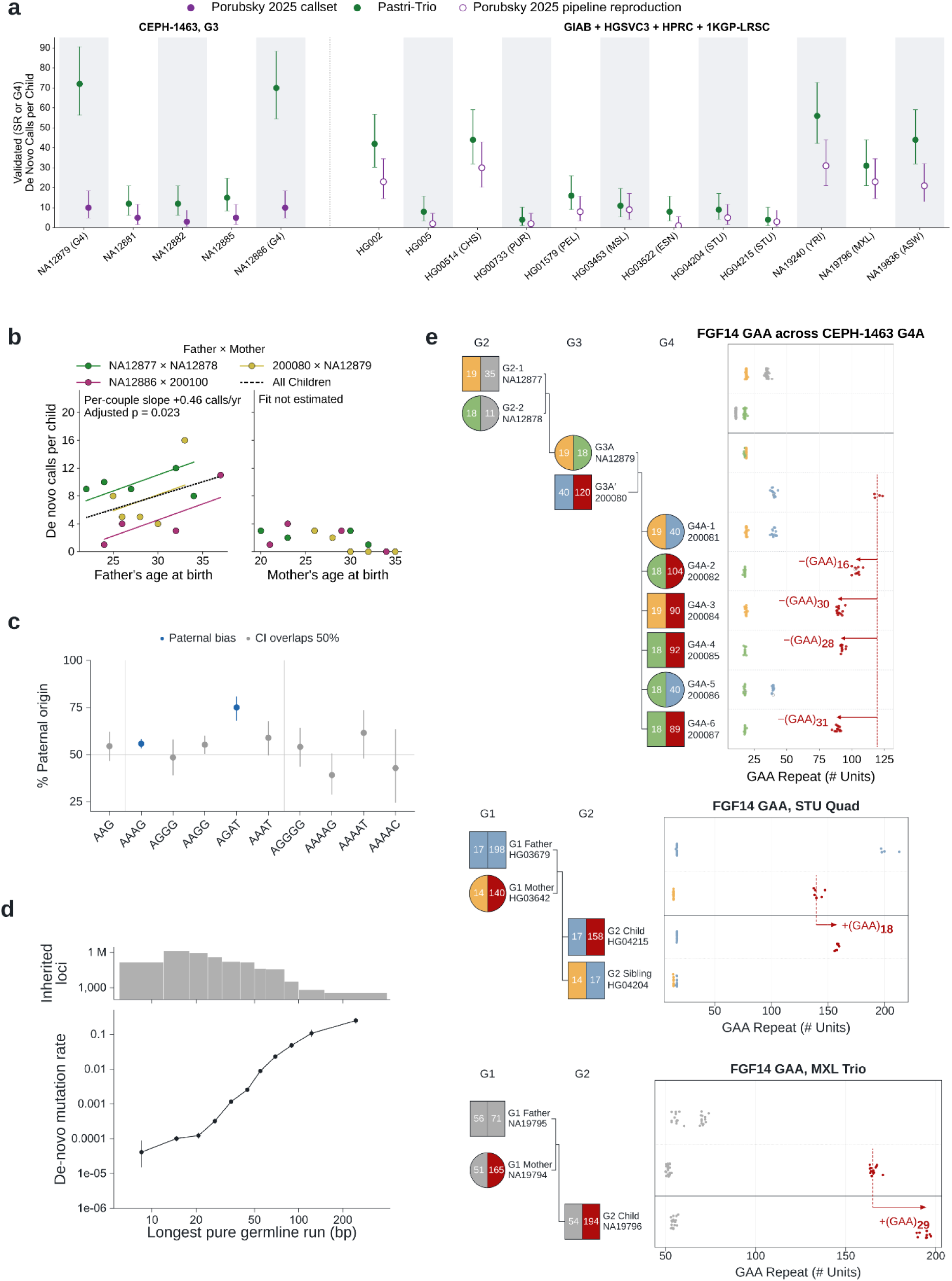
Re-estimating patterns of *de novo* repeat instability. a. Validated (short-read or G4 transmission) *de novo* calls per child, Pastri-Trio vs Porubsky 2025 under the same tests (exact Poisson 95% intervals; calls with disputed phasing are filtered). Pastri-Trio has 12-72 per CEPH-1463 G3 child versus 3-10 (181 vs 33 in total: 63 SR-validated, 118 G4-validated), and 277 SR-validated calls in 12 public trios. b. SR-validated *de novo* calls per child against parental age at birth (14 CEPH-1463 children, 3 couples). Paternal calls rise by 0.46 per year (95% CI 0.06-0.86, dispersion-adjusted p < 0.05; Poisson identity link, one baseline per couple); the maternal fit is not estimable. Child 200081 is excluded (absent from the release’s haplotagged alignments and joint variant calls). c. Percent of *de novo* loci of paternal origin, by motif (Wilson 95% intervals; blue, Bonferroni-corrected p < 0.05 over 10 motifs; 352 tied loci omitted). AGAT (129 of 172, 75.0%) and AAAG (845 of 1,514, 55.8%) are paternally biased. d. *De novo* rate per transmission by germline longest uninterrupted run in CEPH-1463 G3 (Garwood 95% intervals). The rate is about 1.1 × 10^-4^ up to 24 bp and 228-fold higher at 60-100 bp than at 12-24 bp (95% CI 198-262). e. Recurrent FGF14 GAA *de novo* mutations in the CEPH-1463 pedigree, the STU quad and the MXL trio.

Leveraging pedigree information, we examined parent-of-origin biases for *de novo* repeat instabilities. Among phaseable events, the paternal share was 80.8% (105/130) for SR-validated calls in CEPH-1463 (G3 and G4), and 65.0% (178/274) for SR-validated calls in the public trios (Supplementary Fig. S13). Removing any single locus changed the paternal share of any call set by at most 1.3 percentage points, indicating robust estimates. Our validated paternal calls per child increased with paternal age (**Fig. 5B**; +0.46 calls per year, 95% CI 0.06-0.86; Poisson identity-link regression with a callable-loci covariate, dispersion-adjusted p < 0.05). A/G motifs were the most frequently mutated during transmission (80% of *de novo* loci vs. 28% of callable haplotypes), and among all calls, only loci with AGAT and AAAG motifs showed paternal bias (75% and 55.8% paternal, respectively; Bonferroni-corrected p < 0.05 over 10 motifs) (**Fig. 5C**). Previous studies have identified a mixed level of parental bias towards some expansions, such as at HTT, C9orf72, FMR1, and DMPK (Aziz et al., 2011; Joosten et al., 2020; Rautila et al., 2026). Our rates indicate that STR loci genome-wide exhibit a stronger paternal bias towards instability.

After accounting for repeat interruptions, Pastri accurately identified repeat expansions within uninterrupted runs. In CEPH-1463, the germline *de novo* rate increased once the longest uninterrupted run of repeat units crossed 24 bp (**Fig. 5D**). This rate quickly accelerates as the uninterrupted allele length increases, reaching 228-fold higher (95% CI 198-262) for alleles at 60-100 bp than at 12-24 bp. Similarly, at SMaHT tissues, the fraction of reads exhibiting somatic deviations of at least 2 whole motif units increased with the longest uninterrupted run of repeats within a germline allele (Supplementary Fig. S14). Previous studies of spinocerebellar ataxias have shown how the loss of interruptions in (CAG)_n_ repeat tracts within SCA1 and SCA2 genes increases intergenerational repeat expansion (Choudhry et al., 2001; Chung et al., 1993; Vinther-Jensen et al., 2013), and our results suggest a similar mechanism across STRs genome-wide.

We developed a trio-calling pipeline (*Pastri-Trio*, **Methods**) and identified additional loci with recurrent *de novo* mutations across CEPH-1463 and our 12 public trios. We found four separate, previously unreported *de novo* germline contractions transmitted from one G3 father of CEPH-1463 at the FGF14 intron 1 GAA repeat (**Fig. 5E**), which is highly unstable during intergenerational transmission (Pellerin et al., 2025). Within the STU quad and MXL trio, we observed maternal expansions of 18 and 29 FGF14 GAA units, respectively. Our cases are consistent with past findings that alleles above 30 repeats typically contract during paternal transmission and expand during maternal transmission (Iruzubieta et al., 2025; Pellerin et al., 2024).

### Improved repeat genotyping quantifies somatic mutation rates at pathogenic and non-pathogenic repeats

Finally, we explored somatic instability within loci containing recurrent *de novo* mutations. Genotyping all loci studied in family trees for somatic instabilities across 133 HiFi somatic tissue samples across 14 donors (5 of which had PGAs) (Somatic Mosaicism across Human Tissues Network et al., 2026) (**Methods**), we found that most loci appeared modestly somatically expanded despite high germline *de novo* instability (**Fig. 6A**), although loci in some genes appeared to show tissue-shared (e.g., *SHROOM2* intron, Supplementary Fig. S15) or tissue-specific somatic expansions (e.g., KCNIP4 in testis, Supplementary Fig. S16). Overall, loci with *de novo* mutations were more somatically unstable in SMaHT tissues than loci without such calls (matched on motif, repeat length and read depth), and recurrent *de novo* loci more so (2.25-fold, 95% CI 2.07–2.46, versus 1.56-fold, 1.48–1.66, for single *de novo* loci; **Fig. 6B**). Pastri also identified an extreme somatic expansion of CAG repeats in the TCF4 locus in lung and colon tissue of SMaHT benchmarking donor ST002 (**Fig. 6C**), with multiple reads across HiFi and ONT reporting >500 bp CAG insertions relative to the estimated germline of ∼300 bp. Both platforms included a read with a >5000 bp repeat allele at the locus.

**Figure 6.**
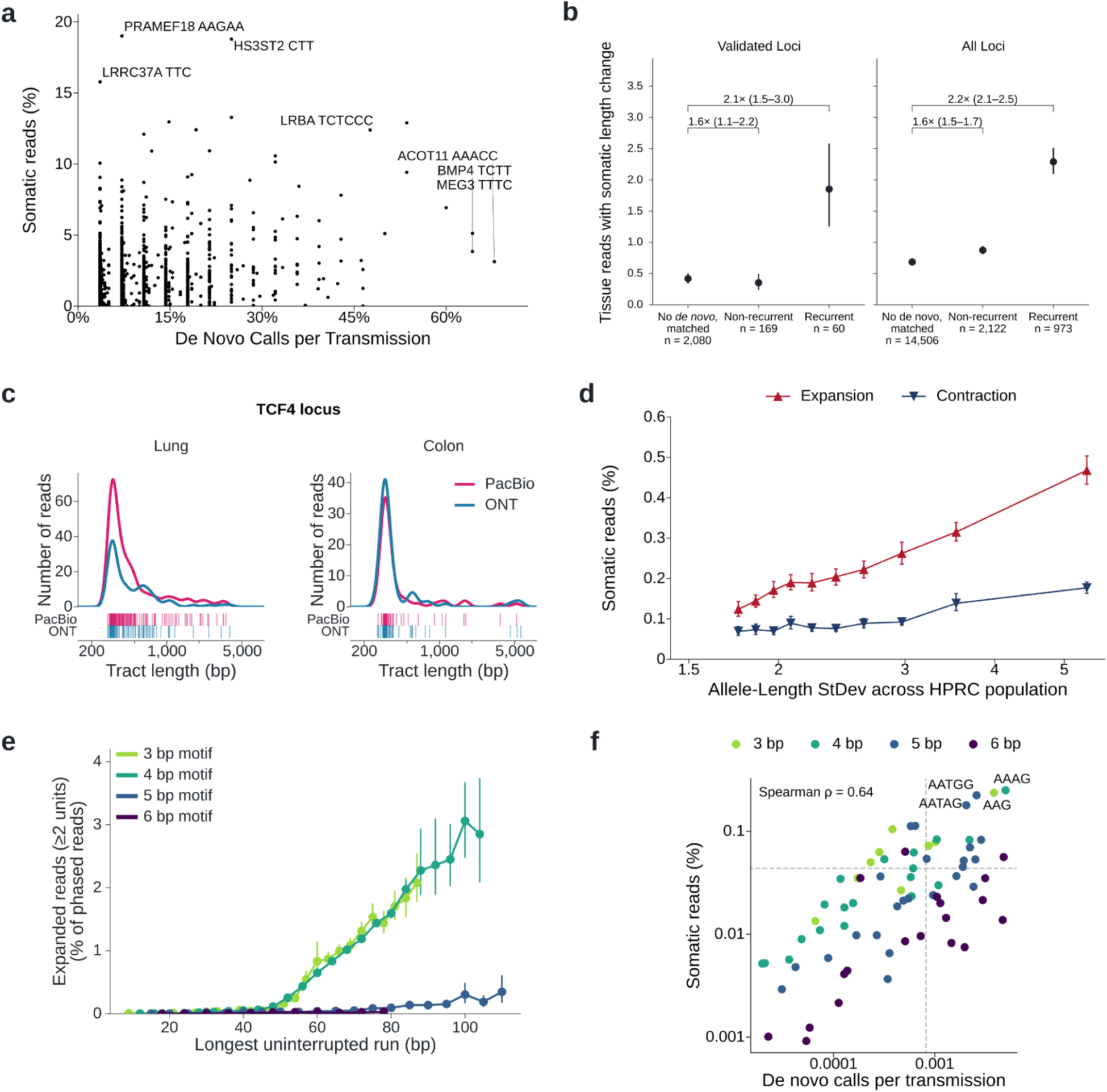
Personal assemblies and long reads uncover new insights into somatic instability. a. Germline *de novo* calls per callable transmission against % somatic reads per locus (3,093 loci; Spearman rho = 0.33; segmental duplication and low-mapping-quality loci excluded). Labels mark the highest somatic (PRAMEF18, HS3ST2, LRRC37A), germline (ACOT11, BMP4, MEG3), and combined (LRBA) loci. b. Somatic reads at single-motif *de novo* loci against matched loci without a call (matched on motif, uninterrupted-run bin and depth; 95% bootstrap over *de novo* loci): 1.6-fold at single and 2.2-fold at recurrent *de novo* loci (all loci; per-locus excess, recurrent vs single, Mann-Whitney P < 1 × 10^-50^). c. TCF4 CTG repeat lengths on the expanded allele in ST002 lung and colon, PacBio HiFi vs ONT; median lung 364 vs 389 bp, colon 317.5 vs 316.5 bp. Individual reads exceed 500 bp, reaching about 5 kb in colon. d. Expansion and contraction rates (at least 2 whole motif units from the blood-gated germline) by HPRC allele-length SD, top 10% of loci (19,612 loci; 95% locus-bootstrap intervals; QC-pass alleles). Expansions exceed contractions 1.8- to 2.8-fold in every bin, opposite to the contraction bias in Fig. 3C. e. Expanded reads (at least 2 units) by germline longest uninterrupted run, for 3-6 bp motifs (14 donors; 95% locus-bootstrap intervals; QC-pass alleles). For 4 bp motifs, the rate rises from 0.002% at 3 copies to 3.1% at 25 copies; all 3-6 bp motifs pooled are in Supplementary Fig. S14. f. *De novo* calls against somatic event reads per motif (116 motifs; raw counts; Spearman rho = 0.64).

We then examined correlates of increased somatic repeat instability. We compared rates of somatic read deviation across tissues versus the standard deviation of germline allele lengths, a measure of length polymorphism, across HPRCr2. Both expansion and contraction rates increased with length polymorphism, with expansions exceeding contractions 1.8- to 2.8-fold at every level (**Fig. 6D**), suggesting that repeats unstable enough to be highly variable across the population may also be unstable within somatic cells. Building on our observation of elevated *de novo* instability at longer uninterrupted runs, the rate of somatic read expansion increased with the length of the longest uninterrupted run (**Fig. 6E**). Additionally, somatic deviation at 3-6 bp repeats in normal tissue rose with uninterrupted run length (similar to *de novo* germline variation), was elevated in every tissue at loci with recurrent germline de novo mutations and shared similar motif specificity, and was not higher at disease-associated loci than at other loci with the same motif (Supplementary Fig. S17). Across 33 CGG and CAG pathogenic loci, somatic deviations in SMaHT tissues were rare, and matched loci deviated in at most 0.1% of alleles across our cohorts. A notable exception was at *FMR1*, with 2-unit CGG deviations in 6 of 29 LCL alleles against under 1% of length-matched CGG loci, but in none of the SMaHT tissue and blood alleles we assessed.

We further examined which repeat motifs had the highest relative somatic instability versus matched motifs of the same length. AAAG (about 10-fold) and AAG (about 6-fold) showed the highest relative somatic rates, while A-rich 5-6 bp motifs and G-rich motifs such as AGGG and AGGGG fell below the rate of other motifs (Supplementary Fig. S18). Of the motifs that had a germline transmission in trio data, somatic and germline mutation rates were positively correlated (**Fig. 6F**). Motifs that we observed with significantly elevated somatic expansion rates are also found in 6 of the 82 pathogenic loci in STRchive v2.27 (Hiatt et al., 2025): *FXN* (Friedreich ataxia), *FGF14* (SCA27B), *DMD*, *ATXN10* (SCA10), *GOLGA8A*, and *TYMS*. More than 30% of the polymorphic STRs in our input catalogs intersected with Alu elements, whose polyA tails degrade into AAAG/AAAC/AAAT repeats with age (Weisburd et al., 2026). Overall, we have identified a subset of repeat motifs that may drive repeat loci to both germline and somatic instability.

## Discussion

In this work, we leveraged advances in personal genome assembly to reduce errors in studying instability at STRs. PGAs correct alignment errors, identifying flanking sequences around repeats and estimating the germline allelic structure at a repeat locus. By characterizing sequencing artifacts specific to long-read and short-read platforms, we can further identify technical errors that confound detection of repeat mutations. We also developed an improved approach to lift STR catalogs onto PGAs to tackle placement and representation errors from existing methods. Our optimizations, which we captured in a new pipeline called Pastri, yield more accurate estimates of *de novo* instability at STRs transmitted across family trees and somatic instabilities at STRs in human tissues.

Through developing Pastri, we have observed how PGAs can clarify platform-specific errors in estimating repeat instabilities. ONT and HiFi reads differ in their false genotypes due to phasing errors, the dropout rate of reads harboring long expansions, and stutter artifacts when identifying true sequence interruptions in repeat alleles. Although ONT reads alone can build near-complete PGAs (Cheng et al., 2026; Stanojević et al., 2026), HiFi remains critical for refining assemblies, calling mutations, and measuring chromatin modifications (Keskus et al., 2025; Krebs et al., 2026). Pastri can minimize platform discrepancies in phasing and genotyping repeat alleles, and our further efforts to model stutter error and quantify dropout across platforms are necessary additions for robust analyses.

Pastri’s estimates indicate that the rate of de novo repeat instabilities is underestimated, sometimes dramatically, in well-established pedigrees. Our results indicate more recurrent de novo instability at the FGF14 locus in CEPH-1463, among other genes in other trios. Our results also recapitulate the paternal bias in repeat instabilities, the increased rate of germline expansions at purer repeats, and elevated somatic mosaicism at repeats with high length polymorphism. With Pastri, we also identified repeat interruptions in the ATXN7 locus that differed across ancestral groups in HPRCr2 samples. Expanding Pastri to larger and more diverse biobanks of PGAs and germline structural and tandem repeat variants (Collins et al., 2020; Logsdon et al., 2025; Ziaei Jam et al., 2023) would help genotype ancestry-specific STR variation carefully.

We found that repeat loci that acquire recurrent *de novo* mutations are significantly more somatically unstable than other non-recurrent *de novo* loci or loci where we did not identify germline transmissions of repeat mutations. Nevertheless, the effect size of somatic instability at specific loci may be modest, although Pastri identified extremely large expansions of TCF4 in solid tissues outside of corneal epithelium (Wieben et al., 2017; Zarouchlioti et al., 2024). We have also identified basic properties of somatically unstable repeat loci: increased length polymorphism in the human population, long uninterrupted runs of 3-4 bp motifs, and homopurine motifs. The latter two properties also predispose repeat loci to elevated germline instability, while the first suggests that repeats that generate a wide range of lengths across the human population may do the same within a human. Our findings suggest a profile of repeats, independent of genomic location, that drive instability. One caveat is that our pedigrees and trios from which we have studied *de novo* repeat instability do not contain individuals diagnosed with or who are carriers of repeat expansion-driven disease or who harbor pathogenic mutations in DNA repair genes. Thus, our results may represent a benchmark of somatic instability at germline-unstable repeat loci in otherwise healthy patient populations. These estimates provide insights for future work into somatic instability rates in disease and carrier cohorts.

As long-read sequencing and assembly algorithms improve in precision and scale, PGA-based analysis of many types of somatic mutations may become necessary to detect complex repeat instabilities at low somatic cell fractions or across larger and more diverse biobanks. When individuals show extensive deviations from a standard reference genome, PGAs tailor germline repeats for each of them, solving problems in representing a reference sequence for genotyping. We envision that our approaches will be necessary for accurately analyzing repeat instabilities.

## Methods

### Datasets

We analyzed long-read WGS (PacBio HiFi and standard ONT R10.4.1) of the 25 SMaHT p25 donors and 4 SMaHT benchmarking donors. Eleven donors from p25 had Verkko v2.2.1 personalized assemblies available, built from PacBio HiFi, ultra-long ONT, and Hi-C sequencing data. Our somatic analyses used the 14 donors with blood HiFi WGS data available (to provide a stable germline estimate), and at least one other tissue with HiFi WGS (133 donor-tissue pairs from 18 tissues, excluding fibroblast). HG002 benchmarking was done using the Q100 v1.1 diploid assembly (Hansen 2026) with HiFi, ONT, Element Aviti, and Illumina read sets that were not used in its polishing. *De novo* germline calling was done using the 23 members of the CEPH-1463 pedigree publicly available from S3, and the 13 children from 12 public trios across GIAB, HGSVC3, 1000 Genomes, HPRC, and SG10K. Population-scale analyses were done using the 232 HPRCr2 diploid assemblies (Lucas et al., 2026) and the published GRCh38 Minigraph-Cactus VCFs (Hickey et al., 2024).

### Catalog Construction

Our primary catalog contained 332,320 GRCh38 loci, consisting of tandem repeat loci with 3-6 bp motifs. It was compiled from:

1. TRExplorer v2.1: 3-6 bp canonical motif, tract length ≥ 15 bp, no overlap with CenSat v1.0 regions, and having an allele-length standard deviation at least 0.2 in HPRC256 or AoU1027

2. EnsembleTR: 3-6 bp motifs, ≥ 15 bp in length, and no overlap with CenSat v1.0 regions

3. STRchive v2.27 (Hiatt et al., 2025): We kept all 82 pathogenic loci regardless of motif in the catalog. Figures used the 75 loci with 3-6 bp motifs only (with the other 7 being VNTRs).

Loci were filtered if the highest-scoring Tandem Repeats Finder v4.09 call (*parameters 2 7 7 80 10 30 500 -r*) on its coordinates was covered by a 1-2 bp motif with a higher score, or if they fell within an encompassing VNTR. After filtering, loci were extended to include any nearby “in-frame” copies of their motif based on the composition of intervening sequence (<u>Supplementary Methods S1.1</u>). For some repeat loci in our catalogs, the GRCh38 reference genome may contain only a single motif copy, while other common haplotypes include 2+ copies at the equivalent coordinates. These loci were tested against all HPRCr2 haplotypes, and maintained their original coordinates if >1% of haplotypes contained two or more copies of that motif.

### Phasing Benchmarks on HG002

For PGA-based haplotype assignments, reads were aligned to each assembly haplotype separately with minimap2 v2.30 (*map-hifi* for HiFi, *lr:hq* for ONT). HipHap v0.2.0 assigned each read to the haplotype where it aligned with the higher score and reported a haplotype quality (HapQ) based on the confidence of assignment (analogous to BWA’s MapQ). A read’s haplotype was used only at HapQ ≥ 20; other reads were unassigned but still genotyped by *Pastri*. We excluded unmapped, secondary, supplementary, duplicate, and QC-fail reads, as well as reads with MAPQ < 20. A read aligned to both haplotypes had its repeat tract extracted from its alignment record on the assigned haplotype. Ground truth was the Q100 v1.1 diploid assembly (Hansen 2026) at autosomal loci where the repeat locus was identified on both haplotypes.

### Pastri-Lift (Liftover Pipeline)

*Pastri-Lift* placed each *LocusCluster* between two GRCh38-unique 50 bp anchors on the target haplotype, without using an assembly-to-reference alignment file (.paf, .chain, etc.). It then extended the transferred coordinates through any adjacent repeats matching each locus to avoid repeat insertions being ambiguously assigned to flanks (**Fig. 4B**).

During the initial locus preparation stage, each locus was widened in GRCh38 coordinates while any 21-mer from its 250 bp flank overlapped with a 21-mer from the repeat tract (adapted from Lu 2021 for VNTRs). We then additionally extended past any overlapping UCSC simpleRepeat tract to further ensure our flank anchors were not in repetitive sequence that was likely to deviate across haplotypes. The anchor was the nearest 50 bp sequence to the widened locus that occurred only once across GRCh38. If multiple loci shared an anchor, they joined a single *LocusCluster*.

A *LocusCluster* was placed on a target haplotype when the anchors on both sides each matched a single copy on the haplotype, within one edit distance, on the same contig and strand, and in the same relative order. When such an anchor did not exist, or multiple copies existed, a chain of flanking 21-mers built from the original GRCh38 boundaries of the locus was used to place it on the haplotype (<u>Supplementary Methods S2.3</u>). If this chain placement failed a synteny check between its neighboring *LocusClusters*, we re-assigned it within the region between them if it contained a placement with nearly the same chain score (<u>Supplementary Methods S2.4</u>).

Once the *LocusCluster* had been placed between anchors, we aligned it to its original intra-anchor GRCh38 sequence to re-separate individual loci. We then ran the same extension logic to include any additional matching repeats that were inserted between the anchors on the new haplotype, while avoiding crossing into a neighbor’s tract. When a new sequence could be attributed to either of two neighboring loci, the bases were assigned to the locus whose motif they continued “in-frame”.

### Pastri-Lift Benchmarking on HGSVC3 Assemblies

We benchmarked catalog transfer on Verkko assemblies of nine HGSVC3 samples (HG00512, HG00513, HG00731, HG00732, HG00733, HG03520, NA19238, NA19239, NA19240; 18 haplotypes), lifting the catalog from GRCh38 to each haplotype with *Pastri-Lift*, *paftools liftover, impg, UCSC liftOver, BCFtools +liftover, dipcall* v0.3, the assembly-concordance method of Aliyev et al. (2026), and *Minigraph-Cactus (v3.3.0, halLiftover)*. Placements were judged based on reads aligning to the transferred site on the assembly. HiFi reads spanning the locus on GRCh38 (MAPQ ≥ 20) and assigned to the haplotype by HipHap (HapQ ≥ 20) were measured against the assembly. A lift was correct when more than 90% of these reads spanned the placed locus and a wrong copy when fewer than 50% did. Haplotype-loci with fewer than three reads, or at identical copies within the haplotype, were left undecided and excluded for all methods, as were non-autosomes on male haplotypes. A lift counted as misplaced if it was not lifted or was a wrong copy.

### Pastri-Genotype

*Pastri* was built to leverage high-quality personalized assemblies, but did not assume every locus was assembled correctly. Heterozygous STRs are frequently sites of assembly collapse: in 11 public HG002 assemblies, 52,480 loci had Q100 haplotypes which differed in length, while these loci collapsed into a single tract length at 3.5–5.5% of loci in *hifiasm* builds, and at 1.1–1.8% for *Verkko* builds (Supplementary Fig. S19). For each haplotype, *Pastri* compared the assembly tract as one candidate allele with another candidate allele generated from the reads. If HipHap was able to confidently assign at least 2 reads to each haplotype, the read-based allele came from an abPOA consensus of those assigned reads. Otherwise read-based alleles were called without a prior haplotype split: repeat sequences supported by at least 3 reads became candidates, and the single allele or pair of alleles that best explained the reads was kept (minimized summed edit distance, with read bases below Q40 adding no cost and ties going to the single allele; a second allele had to be the nearest allele for at least 3 reads and 20% of reads (chosen by sweeping 10–30% against Q100), then refined as an abPOA consensus of its matched reads). To decide between the assembly’s allele or the read-based allele, we tested whether most of the haplotype’s reads (at least 50% of those that fit one allele better, and at least 5) aligned to the generated consensus better than they did to the assembly. In the case of assembly collapse, the read alleles were used only if at least 60% of each haplotype’s reads aligned with a higher score to their haplotype’s allele than to the other haplotype’s allele (to avoid false heterozygous calls). If *Pastri-Lift* failed to transfer a locus, or we ran in non-PGA mode, the read alleles generated by *Pastri* were used directly.

### De novo mutation calling with Pastri-Trio

For *Pastri-Trio*, we compared the child alleles as genotyped by *Pastri* with their transmitted parental haplotypes to identify *de novo* mutation candidates at STRs. The parent-of-origin was determined via phased SNVs and HipHap assignment using an available assembly as a fallback for G3 and the public trios; G4 used phased SNVs only. A de novo allele was callable in a child if it had at least 2 reads, *Pastri-Genotype* called both of the origin parent’s alleles, the child and both parents each had at least 10 spanning reads, and the candidate child allele matched neither of the origin parent’s alleles. The following filters were then applied:

1. Read Support: ≥ 2 reads on the child’s *de novo* haplotype, and ≥ 20% of its reads at the locus aligned more closely to the candidate allele than the transmitted allele (mirrored from Porubsky et al. 2025)
2. Parent-of-Origin: <5% of the originating parent’s reads from the transmitted haplotype supported the same repeat sequence as the de novo candidate allele (<u>Supplementary</u> <u>Methods S5.1</u>).
3. Validation:
  a. Short Reads: For candidate alleles < 120 bp and ≥ 10 spanning short reads in every member, the child was required to have ≥ 1 short read within 1 bp of the candidate allele, and neither parent could have an unexplained short read within 1 bp of it (for this test, parental reads that were phased to the untransmitted haplotype were not counted, though these were labeled during validation). Calls ≥ 120 bp were kept by default. Short reads were Element for CEPH-1463 and HG002, and Illumina NovaSeq for the remaining public trios (GIAB PCR-free 50× for HG005, NYGC 30× for all others).
  b. Transmission: For G3 members with sequencing available from G4 children (NA12879 and NA12886), transmission of a de novo allele to G4 on the matching haplotype was used as validation (Supplementary Fig. S20).
  c. Phasing: Candidates where parent-of-origin was conflicting between read-based phasing and assembly haplotypes were filtered (<u>Supplementary Methods S6.3</u>).
  d. Additional QC checks were applied to assign confidence to calls retained after the above checks (<u>Supplementary Methods S5.2</u>).

A locus was considered to demonstrate recurrent *de novo* mutations if it had calls in ≥ 2 individuals from CEPH-1463; we reported the 66 with at least one validated call and no contradicted calls.

### Assessing Somatic Instability

*Pastri-Genotype* was used to call each haplotype’s germline allele for a SMaHT donor using its HiFi WGS reads from blood. Non-blood tissues were then compared against their corresponding haplotype’s blood-identified allele. We considered a read to be somatically expanded/contracted if its repeat allele deviated from its germline by at least 2 full motif units. In our benchmark of HiFi Revio reads against the Q100 assembly, reads deviating from the true allele by two or more whole motif units made up 0.0024% of reads at uninterrupted 3-6 bp repeats shorter than 25 bp, 0.016% at 25-49 bp, and 0.10% at 50-99 bp (Supplementary Fig. S21). In SMaHT, 92.5% of germline alleles for our loci were shorter than 50 bp and 98.9% shorter than 100 bp (Supplementary Fig. S22). A whole-unit change of at least two units lay well above HiFi sequencing deviation for nearly all alleles we measured.

For the 5 donors with both high-quality Verkko assemblies and blood HiFi WGS, our pipeline used those personalized genome assemblies to identify each individual’s flanking sequence and resolve repeat alleles; the other 9 donors were genotyped from GRCh38 alignments. Genotyping was done on blood tissue samples to serve as a stable germline; the remaining 11 donors in p25 did not have both blood HiFi and non-blood tissue HiFi sequencing data.

We defined the somatic rate as the fraction of somatically deviating (expanding or contracting) reads, pooled over each donor, non-blood tissue sample, locus, and haplotype. Reads deviating by partial units without two full motif units were not considered. A haplotype was QC-flagged if at least 25% of its blood reads shared one length at least one motif from the germline call, as this indicated that the motif was either highly unstable in blood or the germline allele may have been assessed incorrectly.

### Per-Run Stutter Model

We measured read-level deviations and sequencing artifacts at HG002 against the Q100 v1.1 diploid assembly using read sets from four different platforms: HiFi, ONT, Illumina, and Element. To characterize these artifacts, we identified a set of homozygous, autosomal loci within our primary STR catalog. Reads were aligned separately to each Q100 haplotype, using *minimap2 v2.30* for long reads (*map-hifi* for HiFi, *lr:hq* for ONT) and *bwa-mem2 v2.2.1* for short reads, with loci and reads screened for paralogous mismapping (<u>Supplementary</u> <u>Methods S4.2–S4.3</u>).

We then extracted the repeat tracts bounded by 20 bp of uniquely placed matching flank sequence on either side for spanning reads. Each read and Q100 tract was then decomposed into segments of 1) uninterrupted repeat runs (at least 2 consecutive exact copies of one motif rotation), 2) interruptions, and 3) edges (sequence between tract boundary and proximal repeat run). Motif units from individual reads and the Q100 assembly were paired with abPOA, anchoring on interruptions while indels were assigned to the appropriate segment.

For our stutter model design, we extended the geometric form of HipSTR (Willems 2017) to include partial-unit length changes. The model included parameters for whole-unit repeat expansion (u) and contraction (d) rates and partial-unit expansion (p^+^) and contraction (p^-^) rates, along with geometric parameters 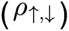 and 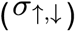 for the step size of each event, respectively. For a run of L copies of an *m* bp motif, the run’s bp change, δ, was modeled with step size up to K=10 motif units as follows:

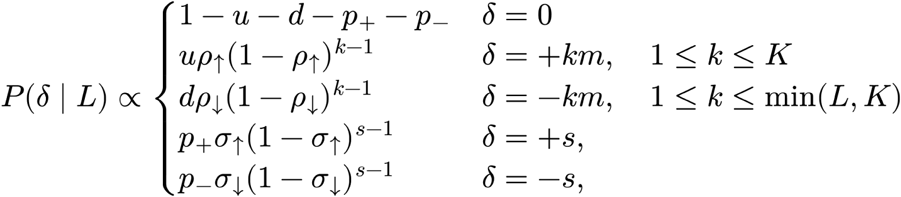

Rather than total repeat tract length, our stutter rates were tied to individual uninterrupted run lengths. Parameters were fit by maximum likelihood using L-BFGS-B per-platform and motif length on even autosomes, and the best model variant was chosen based on a log-likelihood score on held-out odd autosomes.

Locus-to-locus overdispersion was modeled as a beta-binomial, with an intra-locus correlation parameter *ϕ*, bounded to [10^-7^, 0.5], and *p*, the probability that a read falls into the class being tested. A separate value of *ϕ* was fit on each combination of platform, motif length, run-length bin (starting at 1, 4, 6, 8, 12, 20, and 40 copies), and change class (+1 unit, -1 unit, partial), using runs supported by more than 10 reads.

A read’s whole-tract change was predicted by convolving its segments’ change distributions in tract order. Interruptions and edges used empirical distributions, created by pooling all reads per platform and per motif length at interruption/edge sites. Edge sites were necessary to account for boundary sequences that could be similar to a repeat unit without matching the exact motif.

## Data and Code Availability

Pastri is available at https://github.com/suhas-r/pastri. The CEPH-1463, trio data, HPRCr2, HGSVC, and cell line datasets analyzed in this study were downloaded per their respective publications’ data access instructions. All SMaHT data are available at phs004193 and at https://data.smaht.org/.

## References

1000 Genomes Project Consortium, Abecasis, G. R., Altshuler, D., Auton, A., Brooks, L. D., Durbin, R. M., Gibbs, R. A., Hurles, M. E., & McVean, G. A. (2010). A map of human genome variation from population-scale sequencing. Nature, 467(7319), 1061–1073.

Aliyev, E., Avvaru, A., De Coster, W., Arner, G. M., Nyaga, D. M., Gibson, S. B., Weisburd, B., Gu, B., Gonzaga-Jauregui, C., 1000 Genomes Long-Read Sequencing Consortium, Chaisson, M. J. P., Miller, D. E., Ostrowski, E., & Dashnow, H. (2026). A comprehensive assessment of tandem repeat genotyping methods for Nanopore long-read genomes. In bioRxivorg. bioRxiv. 10.64898/2026.02.28.708646

Antipov, D., Rautiainen, M., Nurk, S., Walenz, B. P., Solar, S. J., Phillippy, A. M., & Koren, S. (2025). Verkko2 integrates proximity-ligation data with long-read De Bruijn graphs for efficient telomere-to-telomere genome assembly, phasing, and scaffolding. Genome Research, 35(7), 1583–1594.

Arslan, S., Garcia, F. J., Guo, M., Kellinger, M. W., Kruglyak, S., LeVieux, J. A., Mah, A. H., Wang, H., Zhao, J., Zhou, C., Altomare, A., Bailey, J., Byrne, M. B., Chang, C., Chen, S. X., Cho, B., Dennler, C. N., Dien, V. T., Fuller, D., … Previte, M. (2024). Sequencing by avidity enables high accuracy with low reagent consumption. Nature Biotechnology, 42(1), 132–138.

Aston, A. N., & Dion, V. (2025). Interruptions impact clinical features of repeat expansion diseases, but how are they gained and lost? Trends in Genetics: TIG, 41(12), 1056–1067.

Aziz, N. A., van Belzen, M. J., Coops, I. D., Belfroid, R. D. M., & Roos, R. A. C. (2011). Parent-of-origin differences of mutant HTT CAG repeat instability in Huntington’s disease. European Journal of Medical Genetics, 54(4), e413–8.

Bohrson, C. L., Barton, A. R., Lodato, M. A., Rodin, R. E., Luquette, L. J., Viswanadham, V. V., Gulhan, D. C., Cortés-Ciriano, I., Sherman, M. A., Kwon, M., Coulter, M. E., Galor, A., Walsh, C. A., & Park, P. J. (2019). Linked-read analysis identifies mutations in single-cell DNA-sequencing data. Nature Genetics. 10.1038/s41588-019-0366-2

Cheng, H., Qu, H., McKenzie, S., Lawrence, K. R., Windsor, R., Vella, M., Park, P. J., & Li, H. (2026). Efficient near-telomere-to-telomere assembly of nanopore simplex reads. Nature, 655(8121), 166–173.

Choudhry, S., Mukerji, M., Srivastava, A. K., Jain, S., & Brahmachari, S. K. (2001). CAG repeat instability at SCA2 locus: anchoring CAA interruptions and linked single nucleotide polymorphisms. Human Molecular Genetics, 10(21), 2437–2446.

Chung, M. Y., Ranum, L. P., Duvick, L. A., Servadio, A., Zoghbi, H. Y., & Orr, H. T. (1993). Evidence for a mechanism predisposing to intergenerational CAG repeat instability in spinocerebellar ataxia type I. Nature Genetics, 5(3), 254–258.

Collins, R. L., Brand, H., Karczewski, K. J., Zhao, X., Alföldi, J., Francioli, L. C., Khera, A. V., Lowther, C., Gauthier, L. D., Wang, H., Watts, N. A., Solomonson, M., O’Donnell-Luria, A., Baumann, A., Munshi, R., Walker, M., Whelan, C. W., Huang, Y., Brookings, T., … Talkowski, M. E. (2020). A structural variation reference for medical and population genetics. Nature, 581(7809), 444–451.

Danzi, M. C., Xu, I. R. L., Fazal, S., Dolzhenko, E., Pellerin, D., Weisburd, B., Reuter, C., Sampson, J., Folland, C., Wheeler, M., O’Donnell-Luria, A., Wuchty, S., Ravenscroft, G., Eberle, M. A., All of Us Research Program Long Read Working Group, & Zuchner, S. (2025). Detailed tandem repeat allele profiling in 1,027 long-read genomes reveals genome-wide patterns of pathogenicity. In bioRxivorg. bioRxiv. 10.1101/2025.01.06.631535

Delahaye, C., & Nicolas, J. (2021). Sequencing DNA with nanopores: Troubles and biases. PloS One, 16(10), e0257521.

Dolzhenko, E., English, A., Dashnow, H., De Sena Brandine, G., Mokveld, T., Rowell, W. J., Karniski, C., Kronenberg, Z., Danzi, M. C., Cheung, W. A., Bi, C., Farrow, E., Wenger, A., Chua, K. P., Martínez-Cerdeño, V., Bartley, T. D., Jin, P., Nelson, D. L., Zuchner, S., … Eberle, M. A. (2024). Characterization and visualization of tandem repeats at genome scale. Nature Biotechnology. 10.1038/s41587-023-02057-3

Freed, D., Rowell, W., Wenger, A., & Li, Z. (2022). Sentieon DNAscope LongRead – A highly Accurate, Fast, and Efficient Pipeline for Germline Variant Calling from PacBio HiFi reads. In bioRxiv. 10.1101/2022.06.01.494452

Fungtammasan, A., Ananda, G., Hile, S. E., Su, M. S.-W., Sun, C., Harris, R., Medvedev, P., Eckert, K., & Makova, K. D. (2015). Accurate typing of short tandem repeats from genome-wide sequencing data and its applications. Genome Research, 25(5), 736–749.

Gao, Y., Liao, W.-W., Qin, Q., Hall, I., & Li, H. (2026). LongcallD: joint calling and phasing of small, structural and mosaic variants from long reads. In bioRxiv. bioRxiv. 10.64898/2026.03.20.713111

Genetic Modifiers of Huntington’s Disease (GeM-HD) Consortium. (2019). CAG repeat not polyglutamine length determines timing of Huntington’s disease onset. Cell, 178(4), 887-900.e14.

Gymrek, M. (2016). PCR-free library preparation greatly reduces stutter noise at short tandem repeats. In bioRxiv (p. 043448). 10.1101/043448

Gymrek, M., Willems, T., Guilmatre, A., Zeng, H., Markus, B., Georgiev, S., Daly, M. J., Price, A. L., Pritchard, J. K., Sharp, A. J., & Erlich, Y. (2016). Abundant contribution of short tandem repeats to gene expression variation in humans. Nature Genetics, 48(1), 22–29.

Handsaker, R. E., Kashin, S., Reed, N. M., Tan, S., Lee, W.-S., McDonald, T. M., Morris, K., Kamitaki, N., Mullally, C. D., Morakabati, N. R., Goldman, M., Lind, G., Kohli, R., Lawton, E., Hogan, M., Ichihara, K., Berretta, S., & McCarroll, S. A. (2025). Long somatic DNA-repeat expansion drives neurodegeneration in Huntington’s disease. Cell. 10.1016/j.cell.2024.11.038

Hannan, A. J. (2018). Tandem repeats mediating genetic plasticity in health and disease. Nature Reviews. Genetics. 10.1038/nrg.2017.115

Hansen, N. F., Dwarshuis, N., Ji, H. J., Rhie, A., Loucks, H., Logsdon, G. A., Vollger, M. R., Storer, J. M., Kim, J., Adam, E., Altemose, N., Antipov, D., Asri, M., Barreira, S., Bohaczuk, S. C., Bzikadze, A. V., Carioscia, S. A., Carroll, A., Chao, K.-H., … Phillippy, A. M. (2026). A complete diploid human genome benchmark for personalized genomics. Cell, 189(16), 4857–4875.e31.

Hiatt, L., Weisburd, B., Dolzhenko, E., Rubinetti, V., Avvaru, A. K., VanNoy, G. E., Kurtas, N. E., Rehm, H. L., Quinlan, A. R., & Dashnow, H. (2025). STRchive: a dynamic resource detailing population-level and locus-specific insights at tandem repeat disease loci. Genome Medicine, 17(1), 29.

Hickey, G., Monlong, J., Ebler, J., Novak, A. M., Eizenga, J. M., Gao, Y., Human Pangenome Reference Consortium, Marschall, T., Li, H., & Paten, B. (2024). Pangenome graph construction from genome alignments with Minigraph-Cactus. Nature Biotechnology, 42(4), 663–673.

Hujoel, M. L. A., Handsaker, R. E., Tang, D., Kamitaki, N., Mukamel, R. E., Rubinacci, S., Palamara, P. F., McCarroll, S. A., & Loh, P.-R. (2026). Insights into DNA repeat expansions among 900,000 biobank participants. Nature, 1–10.

Iruzubieta, P., Pellerin, D., Ashton, C., Villa, F., Renaud, M., Dicaire, M.-J., Danzi, M. C., Aldecoa, M., Mathieu, J., Massie, R., Chalk, C. H., Lafontaine, A.-L., Evoy, F., Rioux, M.-F., Brisson, J.-D., Boycott, K. M., Houlden, H., Synofzik, M., La Piana, R., … Brais, B. (2025). Delineating the pathogenic threshold and phenotypic spectrum of SCA27B: findings from a large French-Canadian cohort. Journal of Neurology, 272(9), 636.

Jeanjean, S. I., Shen, Y., Hardy, L. M., Daunay, A., Delépine, M., Gerber, Z., Alberdi, A., Tubacher, E., Deleuze, J.-F., & How-Kit, A. (2025). A detailed analysis of second and third-generation sequencing approaches for accurate length determination of short tandem repeats and homopolymers. Nucleic Acids Research, 53(5), gkaf131.

Joosten, I. B. T., Hellebrekers, D. M. E. I., de Greef, B. T. A., Smeets, H. J. M., de Die-Smulders, C. E. M., Faber, C. G., & Gerrits, M. M. (2020). Parental repeat length instability in myotonic dystrophy type 1 pre- and protomutations. European Journal of Human Genetics, 28(7), 956–962.

Kashin, S., Lee, W.-S., McDonald, T. M., Morris, K., Handsaker, R. E., Mello, C. J., Spina, L., Reed, N. M., de Rivera, H., Jana, S. H., Hogan, M., Berretta, S., & McCarroll, S. A. (2026). Somatic DNA-repeat expansions initiate distinct yet analogous changes in Huntington’s disease cortical and striatal neurons. Cell, S0092-8674(26)01212-2.

Keskus, A. G., Bryant, A., Ahmad, T., Yoo, B., Aganezov, S., Goretsky, A., Donmez, A., Lansdon, L. A., Rodriguez, I., Park, J., Liu, Y., Cui, X., Gardner, J., McNulty, B., Sacco, S., Shetty, J., Zhao, Y., Tran, B., Narzisi, G., … Kolmogorov, M. (2025). Severus detects somatic structural variation and complex rearrangements in cancer genomes using long-read sequencing. Nature Biotechnology, 1–11.

Kim, J. (2026). MosaicTR: tandem repeat somatic instability quantification from long-read sequencing. In bioRxiv (p. 2026.03.16.712141). bioRxiv. 10.64898/2026.03.16.712141

Kim, J. H., Koh, I. G., Lee, H., Lee, G.-H., Song, D.-Y., Kim, S.-W., Kim, Y., Han, J. H., Bong, G., Lee, J., Byun, H., Son, J. H., Kim, Y. R., Lee, Y., Kim, J. J., Park, J. W., Kim, I. B., Choi, J. K., Jang, J.-H., … An, J.-Y. (2024). Short tandem repeat expansions in cortical layer-specific genes implicate in phenotypic severity and adaptability of autism spectrum disorder. Psychiatry and Clinical Neurosciences, 78(7), 405–415.

Krebs, A. R., Altemose, N., Churchman, L. S., Greenleaf, W. J., Ramani, V., Stadler, M. B., & Stergachis, A. B. (2026). A practical guide to studying genome function using single-molecule genomics. Nature Reviews. Molecular Cell Biology, 1–16.

Kronenberg, Z., Nolan, C., Porubsky, D., Mokveld, T., Rowell, W. J., Lee, S., Dolzhenko, E., Chang, P.-C., Holt, J. M., Saunders, C. T., Olson, N. D., Steely, C. J., McGee, S., Guarracino, A., Koundinya, N., Harvey, W. T., Watkins, W. S., Munson, K. M., Hoekzema, K., … Eberle, M. A. (2025). The Platinum Pedigree: a long-read benchmark for genetic variants. Nature Methods, 22(8), 1669–1676.

Lamkin, M., & Gymrek, M. (2024). The emerging role of tandem repeats in complex traits. Nature Reviews. Genetics, 25(7), 452–453.

Li, H. (2018). Minimap2: pairwise alignment for nucleotide sequences. Bioinformatics, 34(18), 3094–3100.

Liao, W.-W., Asri, M., Ebler, J., Doerr, D., Haukness, M., Hickey, G., Lu, S., Lucas, J. K., Monlong, J., Abel, H. J., Buonaiuto, S., Chang, X. H., Cheng, H., Chu, J., Colonna, V., Eizenga, J. M., Feng, X., Fischer, C., Fulton, R. S., … Paten, B. (2023). A draft human pangenome reference. Nature, 617(7960), 312–324.

Logsdon, G. A., Ebert, P., Audano, P. A., Loftus, M., Porubsky, D., Ebler, J., Yilmaz, F., Hallast, P., Prodanov, T., Yoo, D., Paisie, C. A., Harvey, W. T., Zhao, X., Martino, G. V., Henglin, M., Munson, K. M., Rabbani, K., Chin, C.-S., Gu, B., … Marschall, T. (2025). Complex genetic variation in nearly complete human genomes. Nature, 644(8076), 430–441.

Lougheed, D. R., Pastinen, T., & Bourque, G. (2025). STRkit: precise, read-level genotyping of short tandem repeats using long reads and single-nucleotide variation. In bioRxiv. 10.1101/2025.03.25.645269

Lucas, J. K., Hebbar, P., Liao, W.-W., Macias-Velasco, J. F., Novak, A. M., Asri, M., Balacco, J. R., Blair, A. P., Bolognini, D., Ebler, J., Gardner, J. M. V., Geleta, M., Groza, C., Guarracino, A., Heringer, P., Hickey, G., Koren, S., Lu, S., Marin, M. G., … Paten, B. (2026). HPRC2: A human pangenome reference with near-complete coverage of common genetic variation. In bioRxivorg (p. 2026.07.21.739710). bioRxiv. 10.64898/2026.07.21.739710

Mitra, I., Huang, B., Mousavi, N., Ma, N., Lamkin, M., Yanicky, R., Shleizer-Burko, S., Lohmueller, K. E., & Gymrek, M. (n.d.). Patterns of de novo tandem repeat mutations and their role in autism. Nature. 10.1038/s41586-020-03078-7

Pellerin, D., Del Gobbo, G. F., Couse, M., Dolzhenko, E., Nageshwaran, S. K., Cheung, W. A., Xu, I. R. L., Dicaire, M.-J., Spurdens, G., Matos-Rodrigues, G., Stevanovski, I., Scriba, C. K., Rebelo, A., Roth, V., Wandzel, M., Bonnet, C., Ashton, C., Agarwal, A., Peter, C., … Danzi, M. C. (2024). A common flanking variant is associated with enhanced stability of the FGF14-SCA27B repeat locus. Nature Genetics, 56(7), 1366–1370.

Pellerin, D., Méreaux, J.-L., Boluda, S., Danzi, M. C., Dicaire, M.-J., Davoine, C.-S., Genis, D., Spurdens, G., Ashton, C., Hammond, J. M., Gerhart, B. J., Chelban, V., Le, P. U., Safisamghabadi, M., Yanick, C., Lee, H., Nageshwaran, S. K., Matos-Rodrigues, G., Jaunmuktane, Z., … Brais, B. (2025). Somatic instability of the FGF14-SCA27B GAA•TTC repeat reveals a marked expansion bias in the cerebellum. Brain: A Journal of Neurology, 148(4), 1258–1270.

Porubsky, D., Dashnow, H., Sasani, T. A., Logsdon, G. A., Hallast, P., Noyes, M. D., Kronenberg, Z. N., Mokveld, T., Koundinya, N., Nolan, C., Steely, C. J., Guarracino, A., Dolzhenko, E., Harvey, W. T., Rowell, W. J., Grigorev, K., Nicholas, T. J., Goldberg, M. E., Oshima, K. K., … Eichler, E. E. (2025). Human de novo mutation rates from a four-generation pedigree reference. Nature, 643(8071), 427–436.

Rajan-Babu, I.-S., Chiu, R., Weisburd, B., Caglayan, I., Birol, I., & Friedman, J. M. (2026). Population-scale disease-associated tandem repeat analysis reveals locus and ancestry-specific insights. Nature Communications, 17(1), 9439.

Rajan-Babu, I.-S., Dolzhenko, E., Eberle, M. A., & Friedman, J. M. (2024). Sequence composition changes in short tandem repeats: heterogeneity, detection, mechanisms and clinical implications. Nature Reviews. Genetics. 10.1038/s41576-024-00696-z

Rautila, O. S., Kiviharju, A., Jansson, L., Gen, F., Kaivola, K., & Tienari, P. J. (2026). Intergenerational instability of the C9orf72 hexanucleotide repeat. In bioRxiv (p. 2026.09.10.750611). bioRxiv. 10.64898/2026.09.10.750611

Sehgal, A., Ziaei Jam, H., Shen, A., & Gymrek, M. (2024). Genome-wide detection of somatic mosaicism at short tandem repeats. *Bioinformatics (Oxford*, England), 40(8), btae485.

Simpson, J. T. (2024). Detecting Somatic Mutations Without Matched Normal Samples Using Long Reads. In bioRxiv (p. 2024.02.26.582089). 10.1101/2024.02.26.582089

Sina Booeshaghi, A., & Pachter, L. (2022). Pseudoalignment facilitates assignment of error-prone Ultima Genomics reads. In bioRxiv (p. 2022.06.04.494845). 10.1101/2022.06.04.494845

Somatic Mosaicism across Human Tissues Network. (2026). Comprehensive benchmarking of somatic mutation detection by the SMaHT Network. Cell, 189(21), 6594–6612.e21.

Somatic Mosaicism across Human Tissues Network, Sedlazeck, F. J., Coorens, T. H. H., Park, P. J., & Stergachis, A. B. (2026). Integrated map of somatic mosaicism across human tissues in 25 individuals. In bioRxivorg. bioRxiv. 10.64898/2026.09.01.748636

Stanojević, D., Lin, D., Nurk, S., de Sessions, P. F., & Šikić, M. (2026). Telomere-to-telomere assembly using HERRO-corrected Simplex nanopore reads. Nature, 1–3.

Tanudisastro, H. A., Deveson, I. W., Dashnow, H., & MacArthur, D. G. (2024). Sequencing and characterizing short tandem repeats in the human genome. Nature Reviews. Genetics, 25(7), 460–475.

Tesi, N., Salazar, A., Zhang, Y., van der Lee, S., Hulsman, M., Knoop, L., Wijesekera, S., Krizova, J., Schneider, A.-F., Pennings, M., Sleegers, K., Kamsteeg, E.-J., Reinders, M., & Holstege, H. (2024). Characterizing tandem repeat complexities across long-read sequencing platforms with TREAT and otter. Genome Research, 34(11), 1942–1953.

Uguen, K., Michaud, J. L., & Génin, E. (2024). Short Tandem Repeats in the era of next-generation sequencing: from historical loci to population databases. European Journal of Human Genetics, 32(9), 1037–1044.

Vinther-Jensen, T., Ek, J., Duno, M., Skovby, F., Hjermind, L. E., Nielsen, J. E., & Nielsen, T. T. (2013). Germ-line CAG repeat instability causes extreme CAG repeat expansion with infantile-onset spinocerebellar ataxia type 2. European Journal of Human Genetics, 21(6), 626–629.

Weisburd, B., Dolzhenko, E., Bennett, M. F., Danzi, M. C., Xu, I. R. L., Tanudisastro, H., Gu, B., English, A., Hiatt, L., Mokveld, T., De Sena Brandine, G., Chiu, R., Kurtas, N. E., Jam, H. Z., Brand, H., Rajan-Babu, I.-S., Bahlo, M., Chaisson, M. J. P., Züchner, S., … Rehm, H. L. (2026). Defining a tandem repeat catalog and variation clusters for genome-wide analyses and population databases. American Journal of Human Genetics, 113(5), 915–928.

Wenger, A. M., Peluso, P., Rowell, W. J., Chang, P.-C., Hall, R. J., Concepcion, G. T., Ebler, J., Fungtammasan, A., Kolesnikov, A., Olson, N. D., Töpfer, A., Alonge, M., Mahmoud, M., Qian, Y., Chin, C.-S., Phillippy, A. M., Schatz, M. C., Myers, G., DePristo, M. A., … Hunkapiller, M. W. (2019). Accurate circular consensus long-read sequencing improves variant detection and assembly of a human genome. Nature Biotechnology, 37(10), 1155–1162.

Wieben, E. D., Aleff, R. A., Tang, X., Butz, M. L., Kalari, K. R., Highsmith, E. W., Jen, J., Vasmatzis, G., Patel, S. V., Maguire, L. J., Baratz, K. H., & Fautsch, M. P. (2017). Trinucleotide repeat expansion in the transcription factor 4 (TCF4) gene leads to widespread mRNA splicing changes in Fuchs’ endothelial corneal dystrophy. Investigative Ophthalmology & Visual Science, 58(1), 343–352.

Willems, T., Zielinski, D., Yuan, J., Gordon, A., Gymrek, M., & Erlich, Y. (2017). Genome-wide profiling of heritable and de novo STR variations. Nature Methods. 10.1038/nmeth.4267

Zarouchlioti, C., Efthymiou, S., Facchini, S., Dominik, N., Bhattacharyya, N., Liu, S., Costa, M. A., Szabo, A., Sadan, A. N., Jun, A. S., Bugiardini, E., Houlden, H., Cortese, A., Skalicka, P., Dudakova, L., Muthusamy, K., Cheetham, M. E., Hardcastle, A. J., Liskova, P., … Davidson, A. E. (2024). Tissue-specific TCF4 triplet repeat instability revealed by optical genome mapping. EBioMedicine, 108(105328), 105328.

Zhang, X., Ji, X., Wang, L., Chi, L., Li, C., Wen, S., & Chen, H. (2024). STRsensor: a computationally efficient method for STR allele-typing from massively parallel sequencing data. Briefings in Bioinformatics, 26(1), bbae637.

Zheng, Z., He, M., Yu, X., Li, J., Chen, L., Wong, A. O. K., Zhang, J., Zhou, Y., & Luo, R. (2026). Accelerated long-read variant calling with Clair3 for whole-genome sequencing. *Bioinformatics (Oxford*, England), 42(5). 10.1093/bioinformatics/btag181

Zhou, Z.-D., Jankovic, J., Ashizawa, T., & Tan, E.-K. (2022). Neurodegenerative diseases associated with non-coding CGG tandem repeat expansions. Nature Reviews. Neurology, 18(3), 145–157.

Ziaei Jam, H., Li, Y., DeVito, R., Mousavi, N., Ma, N., Lujumba, I., Adam, Y., Maksimov, M., Huang, B., Dolzhenko, E., Qiu, Y., Kakembo, F. E., Joseph, H., Onyido, B., Adeyemi, J., Bakhtiari, M., Park, J., Javadzadeh, S., Jjingo, D., … Gymrek, M. (2023). A deep population reference panel of tandem repeat variation. Nature Communications, 14(1), 6711.

Zook, J. M., Catoe, D., McDaniel, J., Vang, L., Spies, N., Sidow, A., Weng, Z., Liu, Y., Mason, C. E., Alexander, N., Henaff, E., McIntyre, A. B. R., Chandramohan, D., Chen, F., Jaeger, E., Moshrefi, A., Pham, K., Stedman, W., Liang, T., … Salit, M. (2016). Extensive sequencing of seven human genomes to characterize benchmark reference materials. Scientific Data, 3(1), 160025.

