## Supplemental Figures for "*Pastri*: Haplotype-resolved detection of short tandem repeat instability using personalized genome assemblies"

Table of Contents

Supplementary Fig. S1 - Distribution of Lengths across the Catalog

Supplementary Fig. S2 - Diagram of Physical Linkage Phasing

Supplementary Fig. S3 - Heterozygous SNV Density at STRs, Unique Sequence and Segmental Duplications

Supplementary Fig. S4 - Long-Read Deviations at Interrupted and Uninterrupted Tracts

Supplementary Fig. S5 - Paralogs increase stutter estimate on haploid assembly

Supplementary Fig. S6 - Post-Repeat Substitution Rate

Supplementary Fig. S7 - Interruption-Loss Base Quality

Supplementary Fig. S8 - Recurrent Gains Shared by HiFi and ONT

Supplementary Fig. S9 - BQ Difference at Stutter Artifact

Supplementary Fig. S10 - Interruption patterns separate repeat genotypes

Supplementary Fig. S11 - Missed De Novo from Flank Misalignment, chr13 TTA locus

Supplementary Fig. S12 - De novo calls in CEPH-1463 across length and STR category

Supplementary Fig. S13 - Paternal Share by Call Set

Supplementary Fig. S14 - Somatic Reads by Germline Longest Uninterrupted Run

Supplementary Fig. S15 - SHROOM2: germline-hypermutable, unstable across tissues (including testis)

Supplementary Fig. S16 - KCNIP4: germline-hypermutable and testis-unstable

Supplementary Fig. S17 - Pathogenic Instability vs. Background, across cohorts

Supplementary Fig. S18 - Somatic Rate Ratio by Motif

Supplementary Fig. S19 - Measuring Collapse/STR errors across 11 HG002 assemblies

Supplementary Fig. S20 - De Novo Change Against the Transmitted Haplotype

Supplementary Fig. S21 - HiFi Reads Two Units from Q100 Truth by Tract Length

Supplementary Fig. S22 - SMaHT Germline Allele Lengths

### Supplementary Fig. S1 - Distribution of Lengths across the Catalog

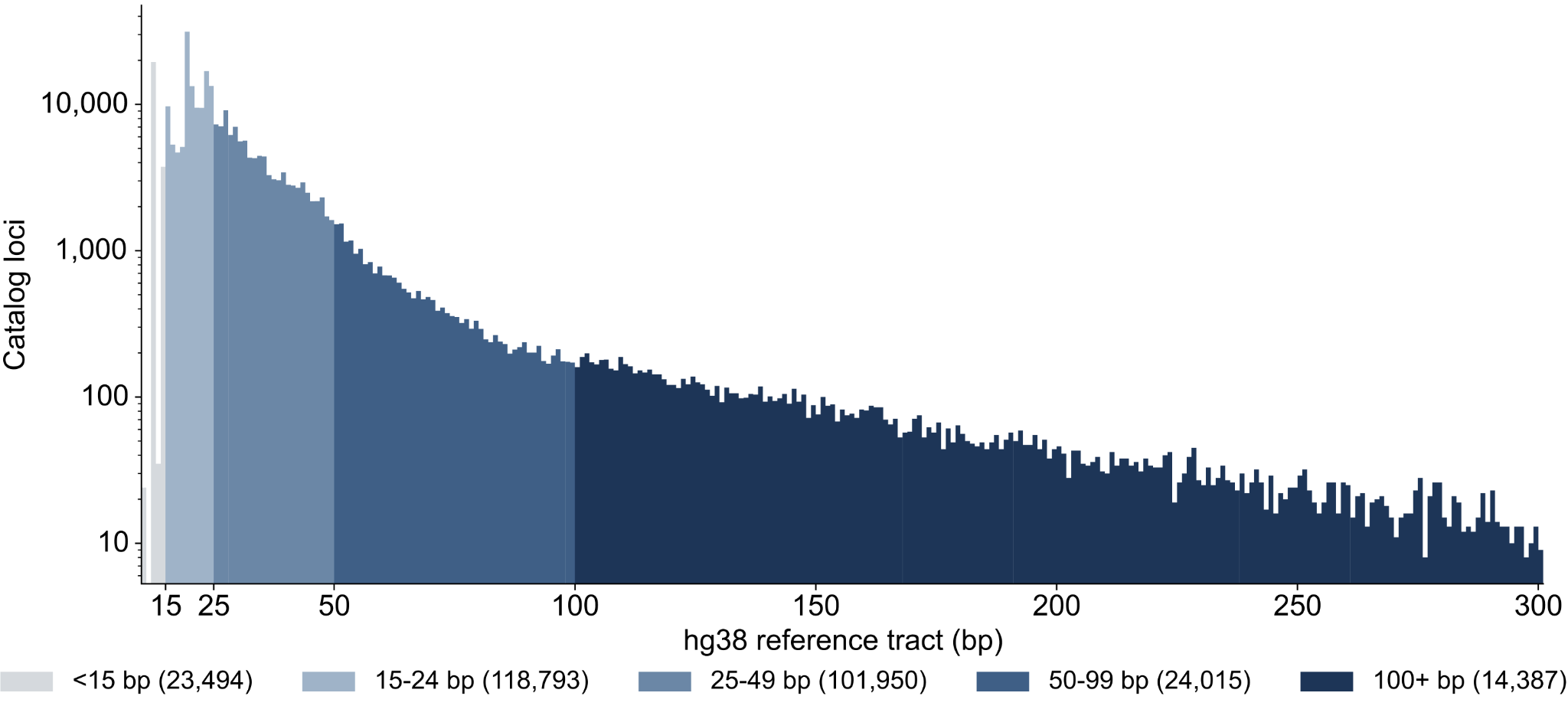

Distribution of GRCh38 reference tract lengths across the 332,320 loci of the 3–6 bp STR catalog (median 20 bp; 1,423 loci under 10 bp and 56 over 300 bp not shown). Loci were selected with a TRExplorer or EnsembleTR interval of at least 15 bp, and each tract was then trimmed or extended to whole motif copies. Trimming left 30,750 loci (9%) under 15 bp (in gray).

### Supplementary Fig. S2 - Diagram of Physical Linkage Phasing

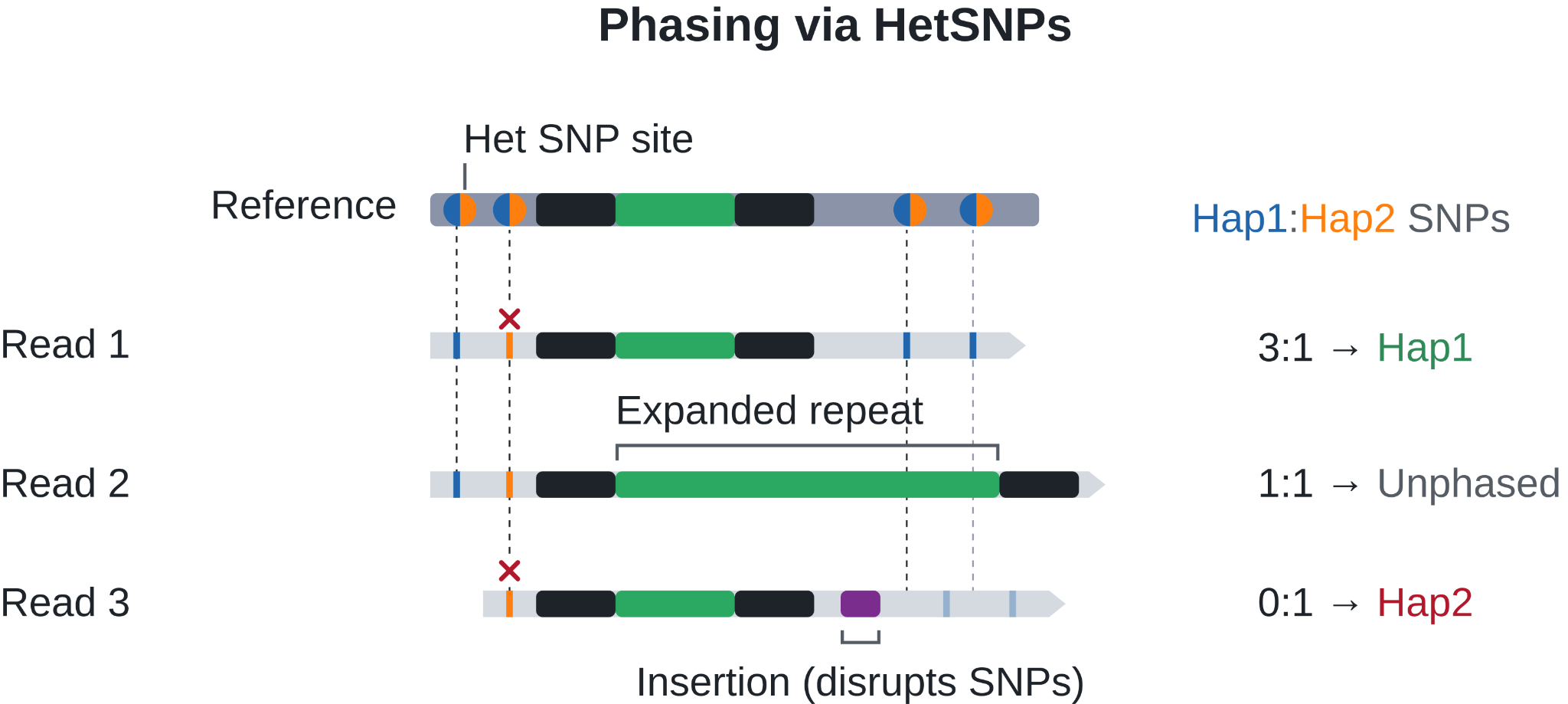

A diagram of phasing via heterozygous SNPs: each read is assigned to the haplotype whose SNP alleles it matches (Hap1:Hap2 ratio); expanded repeats and insertions that disrupt SNP matching leave reads unphased or misassigned.

### Supplementary Fig. S3 - Heterozygous SNV Density at STRs, Unique Sequence and Segmental Duplications

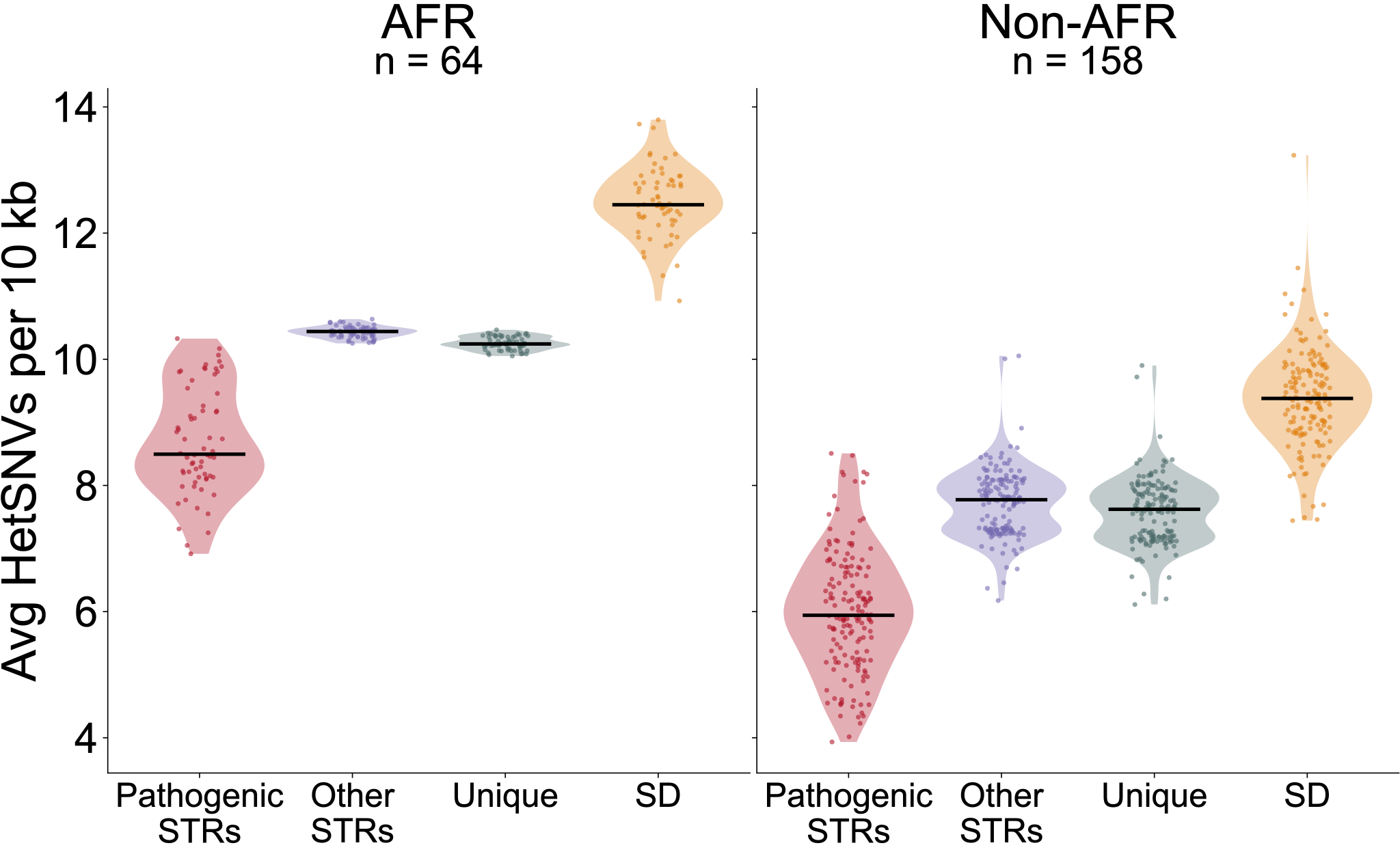

HetSNV density per 10 kb from pathogenic STRchive sites (n = 82) / our STR loci (n = 332,320) / unique sequence / segmental duplications, across 222 HPRCr2 samples with superpopulations identified from 1000 Genomes.

### Supplementary Fig. S4 - Long-Read Deviations at Interrupted and Uninterrupted Tracts

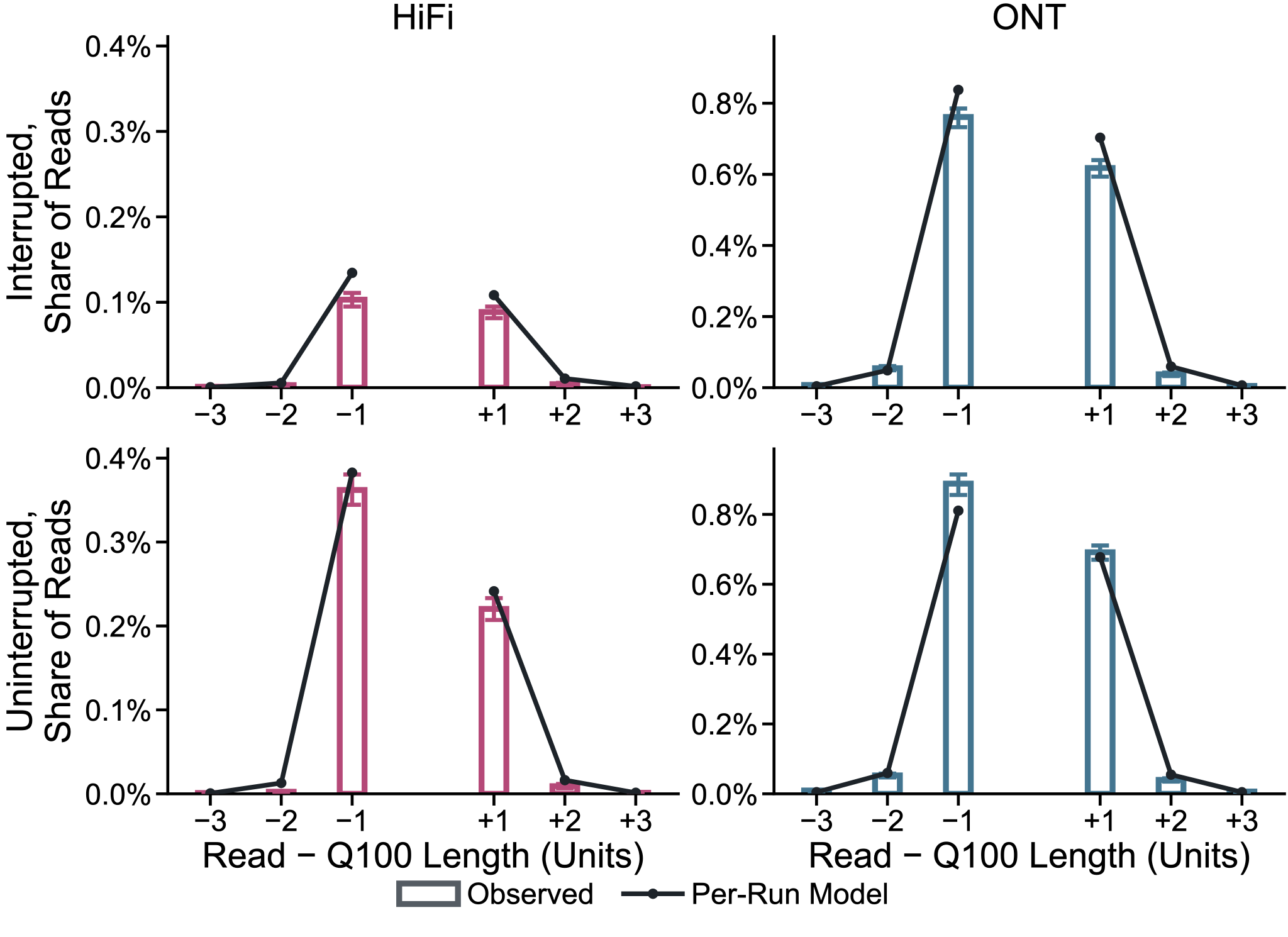

Share of HG002 HiFi and ONT reads by length difference from their Q100 allele, in whole motif units, at interrupted (top) and uninterrupted (bottom) 3-6 bp tracts in our primary catalog; bars are observed reads and lines are the per-run model. Matched on motif length and Q100 tract length, interrupted tracts have 0.33× (HiFi) and 0.87× (ONT) the ±1-unit reads of uninterrupted tracts. The per-run model predicts ±1-unit read rates within 9% (HiFi) and 2% (ONT) for all tracts.

### Supplementary Fig. S5 - Paralogs increase stutter estimate on haploid assembly

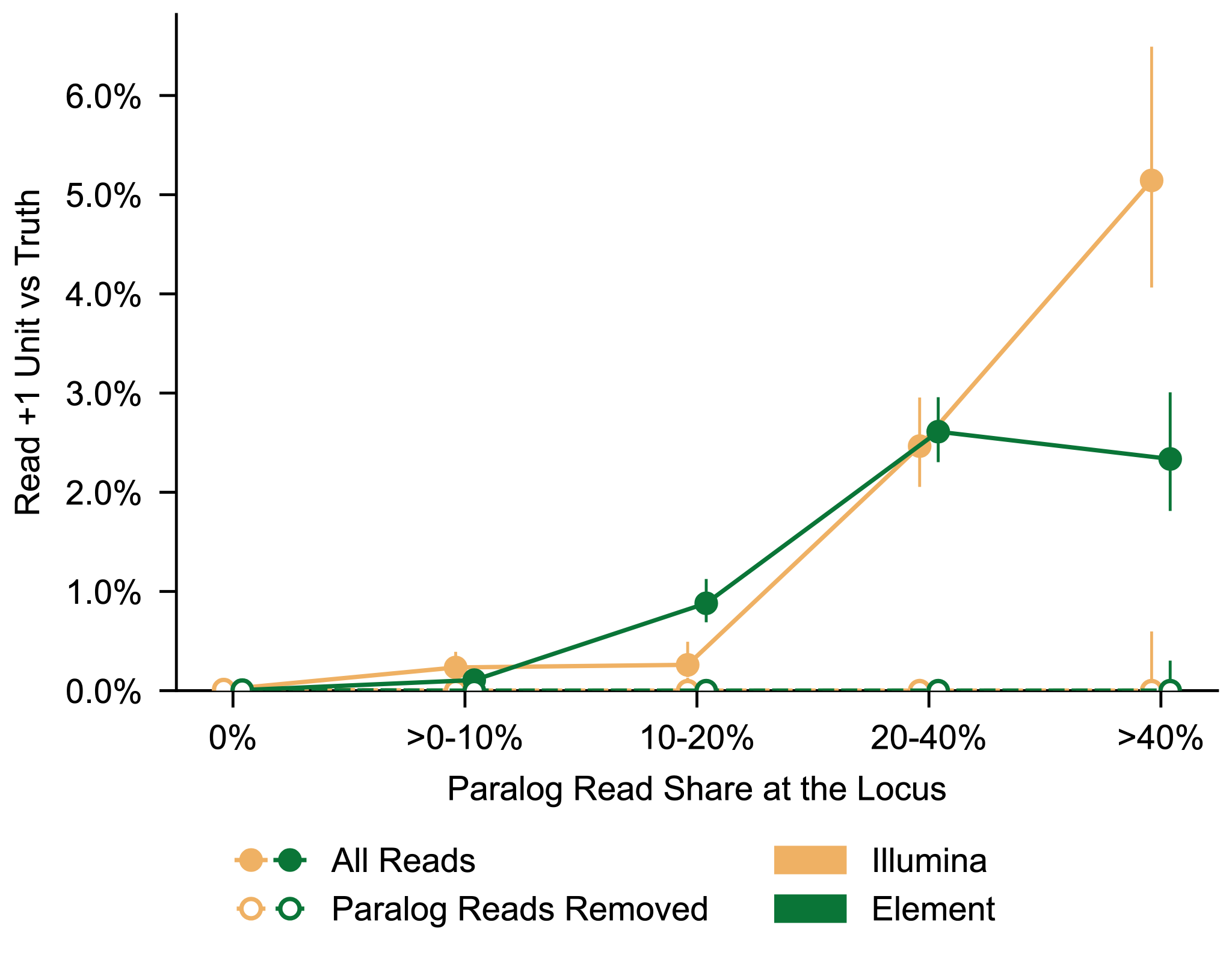

At 3-6 bp loci whose tract ± 40 bp overlaps a UCSC segmental duplication, paralogous HG002 short reads account for 93% (Illumina) and 96% (Element) of +1 unit reads when aligned to the maternal haplotype of Q100. The +1 unit rate rises from 0.01% at loci with no paralog reads to 2.5-5.1% (Illumina) and 2.3-2.6% (Element) at loci with 20% or more paralog reads. Poor resolution at segmental duplications can inflate stutter estimates, but this can be resolved by comparing alignment scores on each haplotype.

### Supplementary Fig. S6 - Post-Repeat Substitution Rate

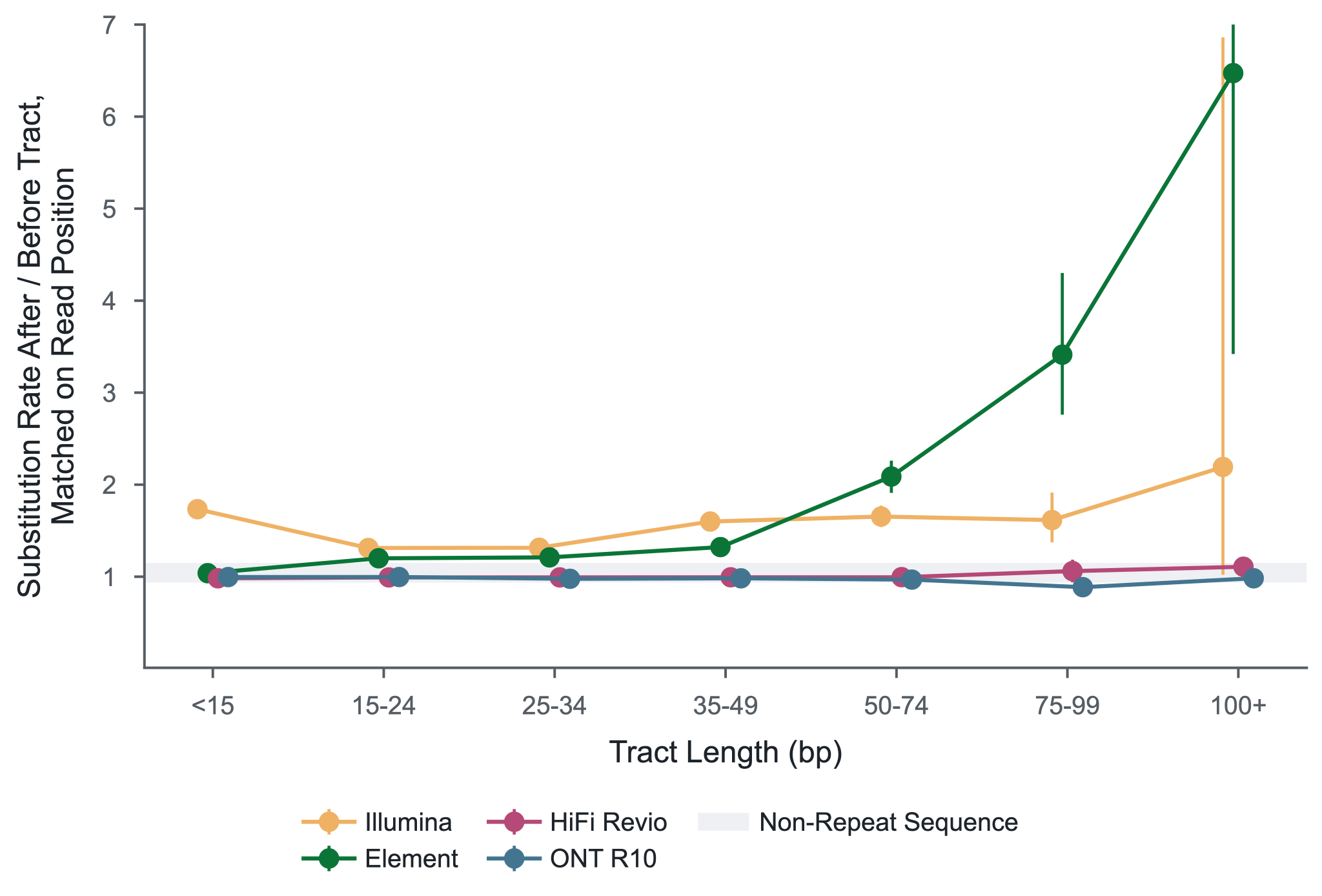

When comparing substitutions in the 20 bp after a repeat tract with the 20 bp before, short-read platforms display “read-through” errors across our 3-6 bp loci, where substitution errors increase immediately after sequencing a repeat (on both strands). Illumina shows 1.3–1.7× more substitutions after repeat tracts of lengths up to 100 bp, and 2.2× (1.0–6.9) at 100 bp or longer. Element exhibits 6.5× for tracts 100 bp or longer, while HiFi/ONT exhibit no notable difference before/after the repeat.

### Supplementary Fig. S7 - Interruption-Loss Base Quality

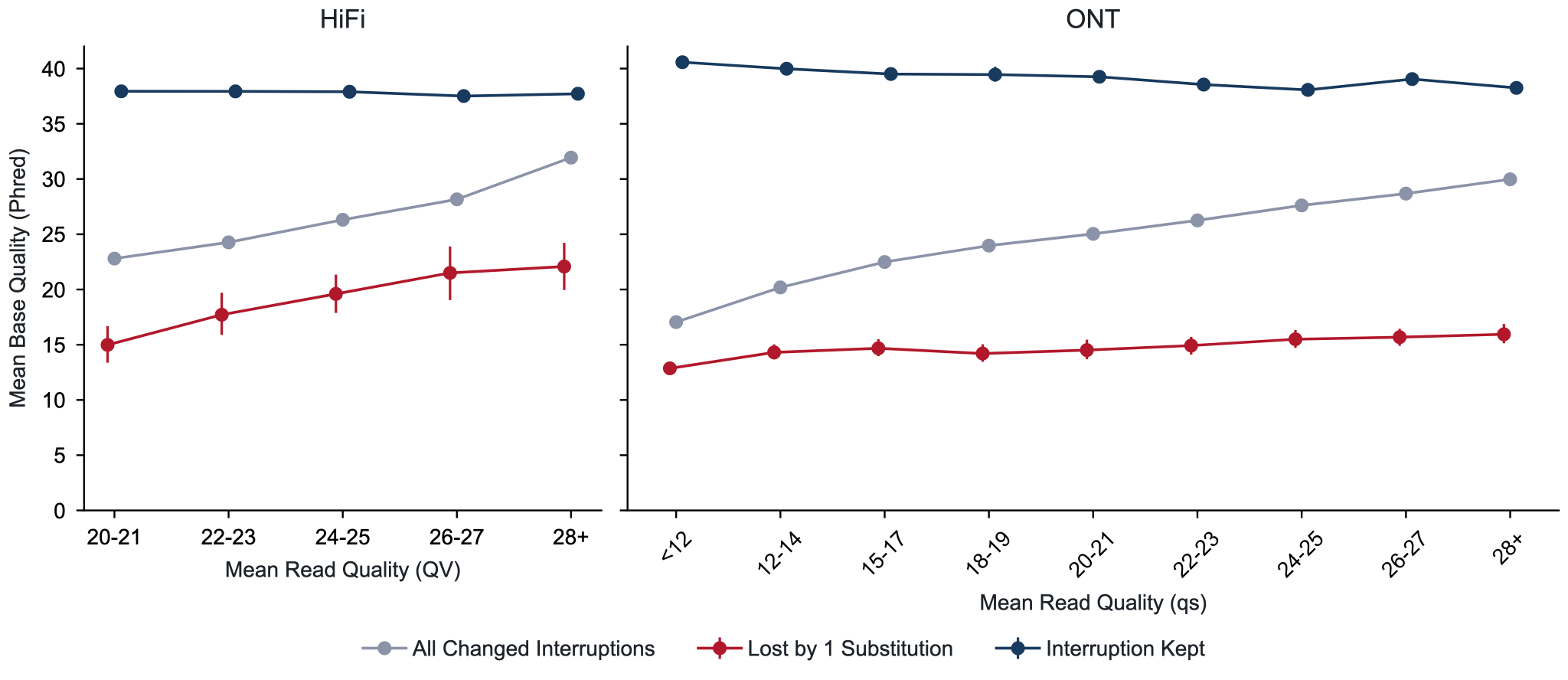

Mean base quality score at interruption sites separates HG002 reads supporting false loss-of-interruptions (from 1 bp substitution error) versus reads with the interruption preserved. Reads that lose the interruption through a single-base substitution error have mean quality below Q30 in 78.0% of HiFi (n = 858) and 95.7% of ONT (n = 3,328) cases, compared to 4.9% (HiFi) and 5.6% (ONT) of reads that preserve the interruption.

Overall read quality did not affect this separation.

### Supplementary Fig. S8 - Recurrent Gains Shared by HiFi and ONT

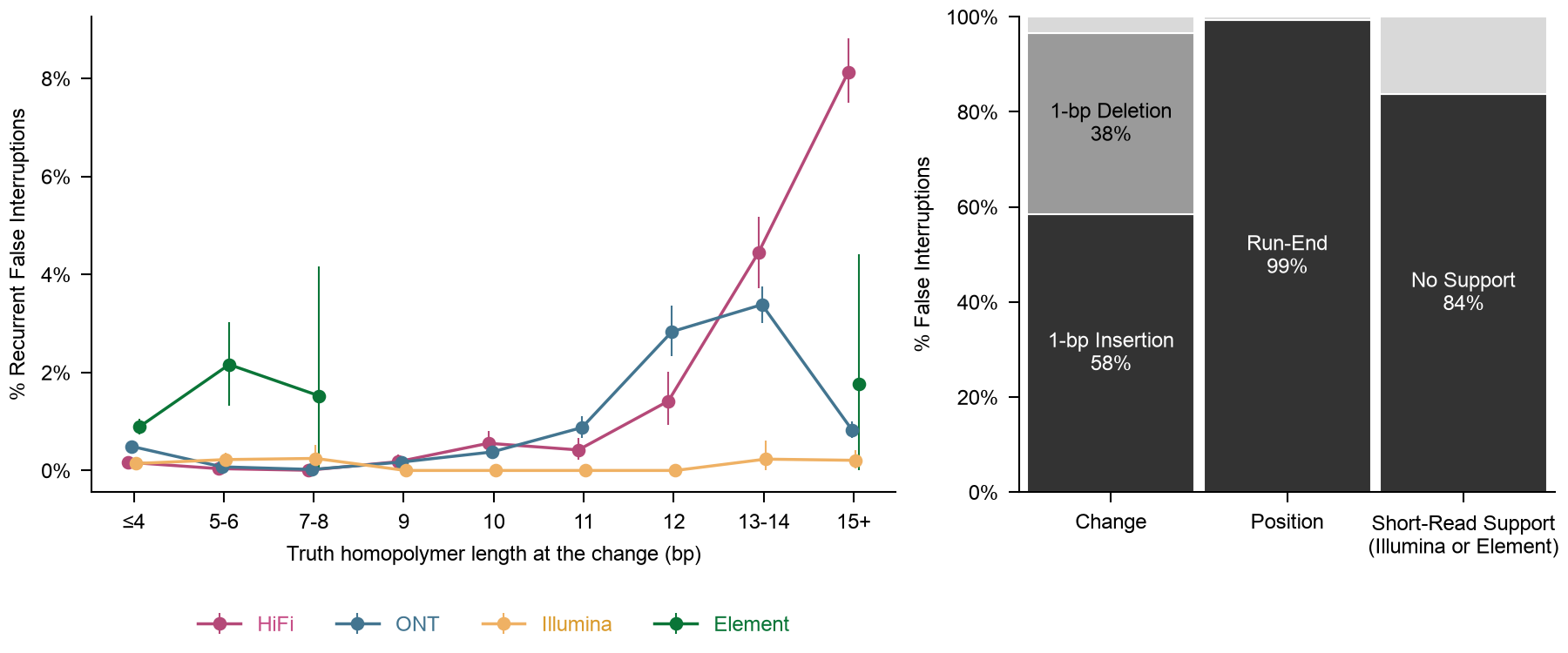
<http://10.120.16.67:9800/repeat-analysis/3d_recurrent_false_ints/#11_recurrent-false-interruption-gains-row_hg002-q100_supplement>

At 3,315 HG002 sites, HiFi and ONT reads recurrently gained the same non-motif segment, mostly a one-base insertion or deletion in a long homopolymer at the end of a motif run (right); when the gained segments were moved to random positions within their runs, 100 times, a mean of 118 sites were shared, 16% of them at a run end. At 84% of the 3,315 sites, no Illumina or Element read supported the gain (right). Across all single-base sites with a gain on each platform, the share that was recurrent rose with homopolymer length on HiFi, and on ONT up to 13-14 bp, but not on Illumina (left; 95% locus-bootstrap intervals; bins with fewer than 100 sites not drawn).

### Supplementary Fig. S9 - BQ Difference at Stutter Artifact

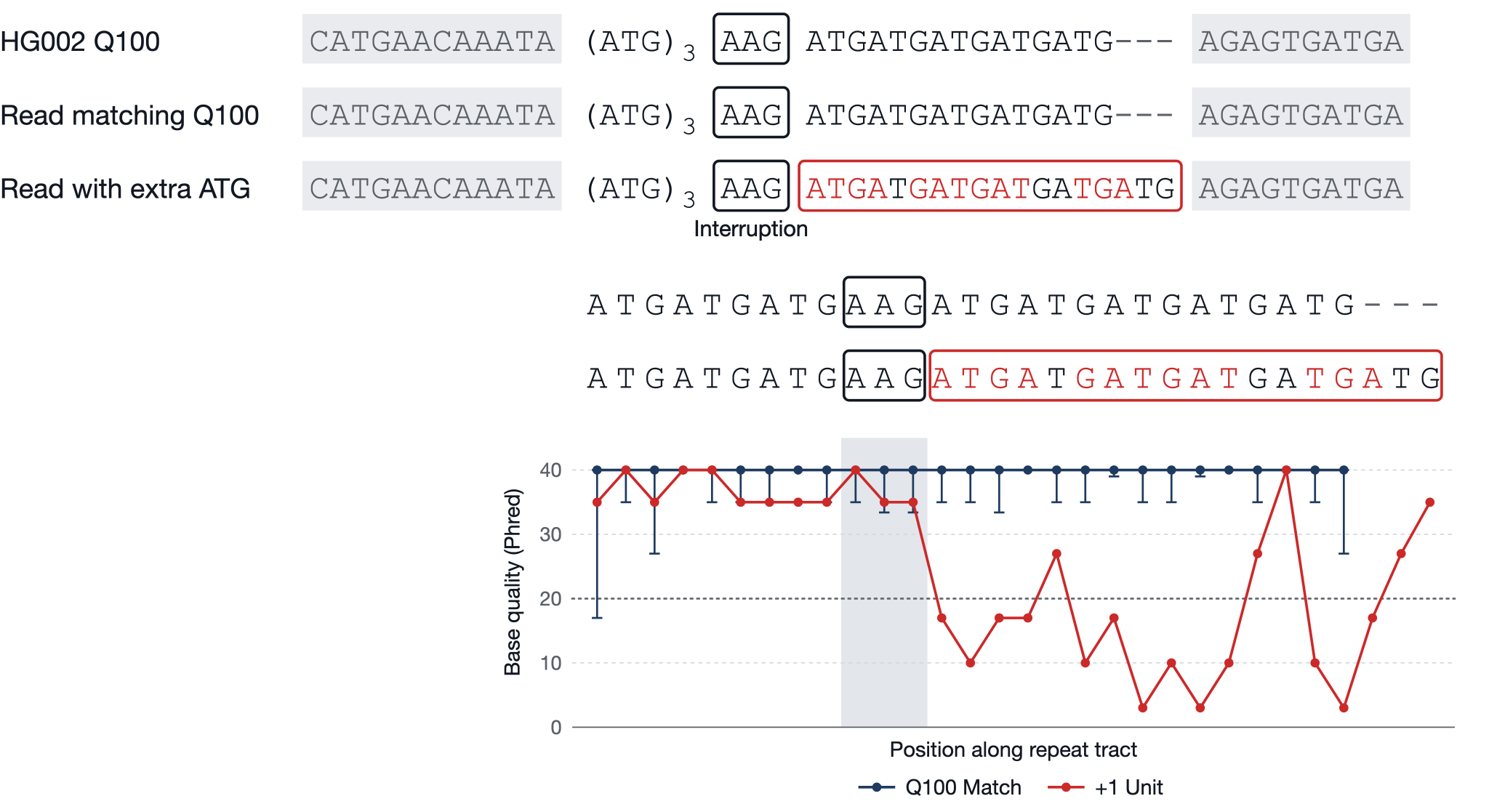

HG002 HiFi reads (GIAB 48× Revio) at the chr18:64,756,233-64,756,256 ATG repeat (GRCh38). 49 of 53 spanning reads match the Q100 allele exactly with median base quality Q40. A single read with an extra ATG (red) unit shows BQ under Q20 across the spurious expanded repeat run. Across homozygous loci, +1-unit HiFi reads have median tract base quality below the 20th percentile of germline-matching reads (matched on tract length, flank quality, and read position).

### Supplementary Fig. S10 - Interruption patterns separate repeat genotypes

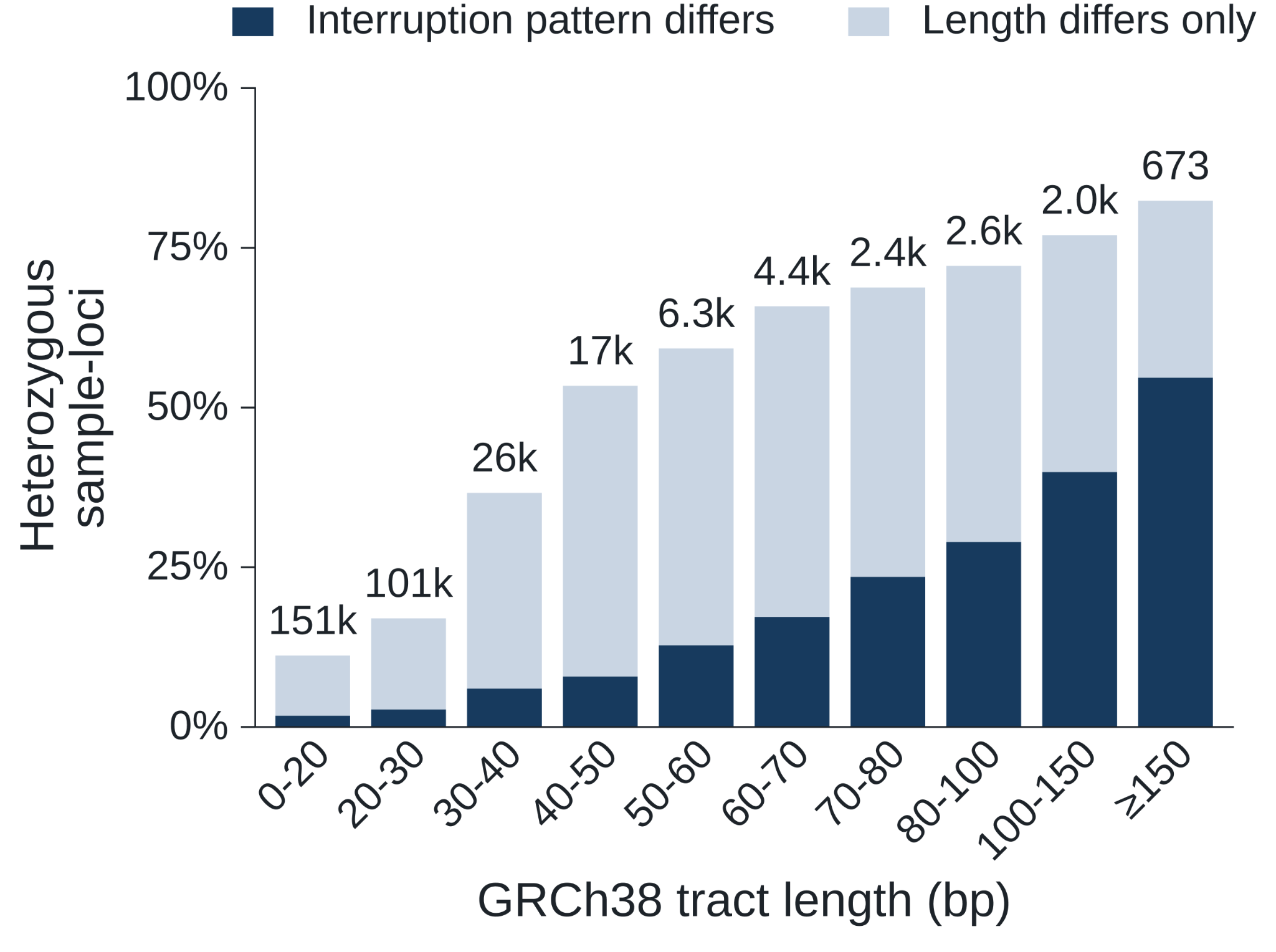

Interruption structures for each locus often separate heterozygous alleles, and the diversity of interruption haplotypes increases with allele length across HPRCr2 (231 samples). For all differing heterozygous repeat tracts from our samples, 22.5% of them exhibited a difference in interruption pattern which rose to 56% in tracts whose GRCh38 reference tract length is >100 bp. While long-read genotypers can often accurately resolve length, they can struggle to separate the exact sequence of heterozygous alleles. We built a database of these interruption structures per locus to rescue incorrect genotypes in the case of misassembly.

### Supplementary Fig. S11 - Missed *De Novo* from Flank Misalignment, chr13 TTA locus

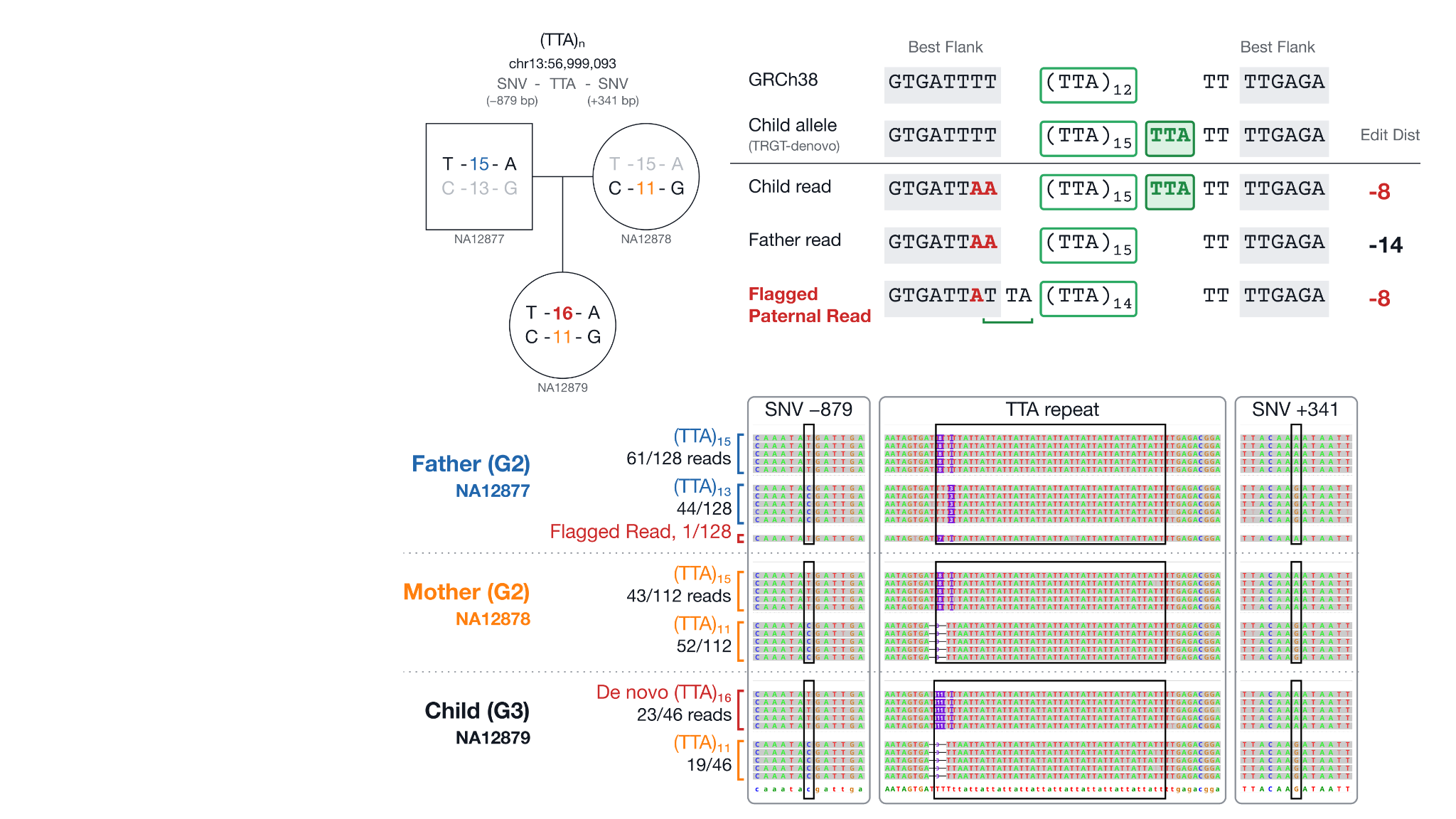

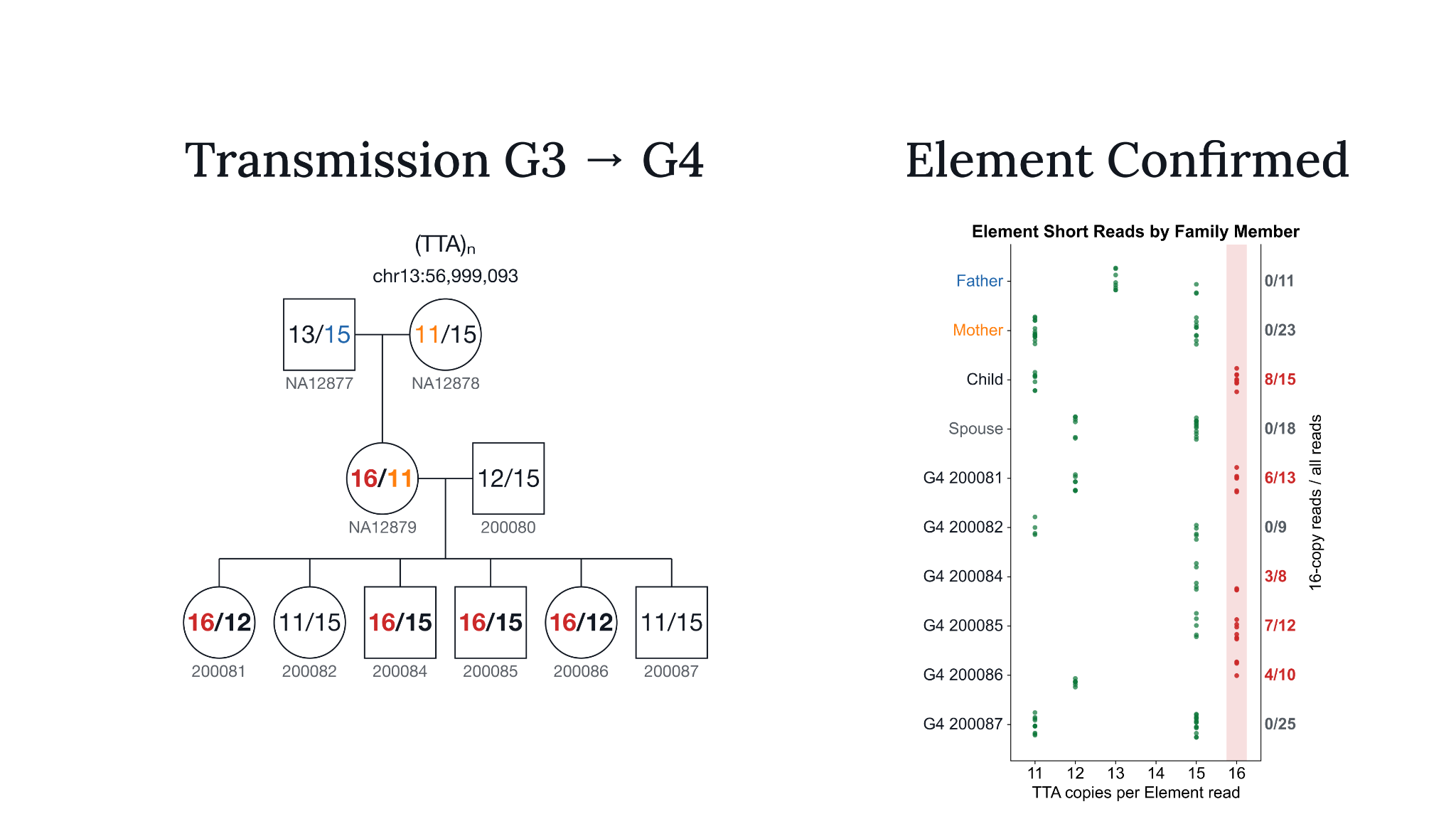

An example case where TRGT-denovo’s scoring mistakenly filters a *de novo* call by using GRCh38 reference flanks as part of the child’s candidate *de novo* allele. This causes a parental read wewith a 1 bp deletion of an A in the left flank to be scored as well as the best child read’s alignment to the candidate *de novo* allele, as all child reads are equally penalized due to their germline deviation from the GRCh38 flanks. The child demonstrates a *de novo* (TTA)₁₅ → (TTA)₁₆ mutation based on phasing, read alignments, transmission to G4, and Element validation.

### Supplementary Fig. S12 - *De novo* calls in CEPH-1463 across length and STR category

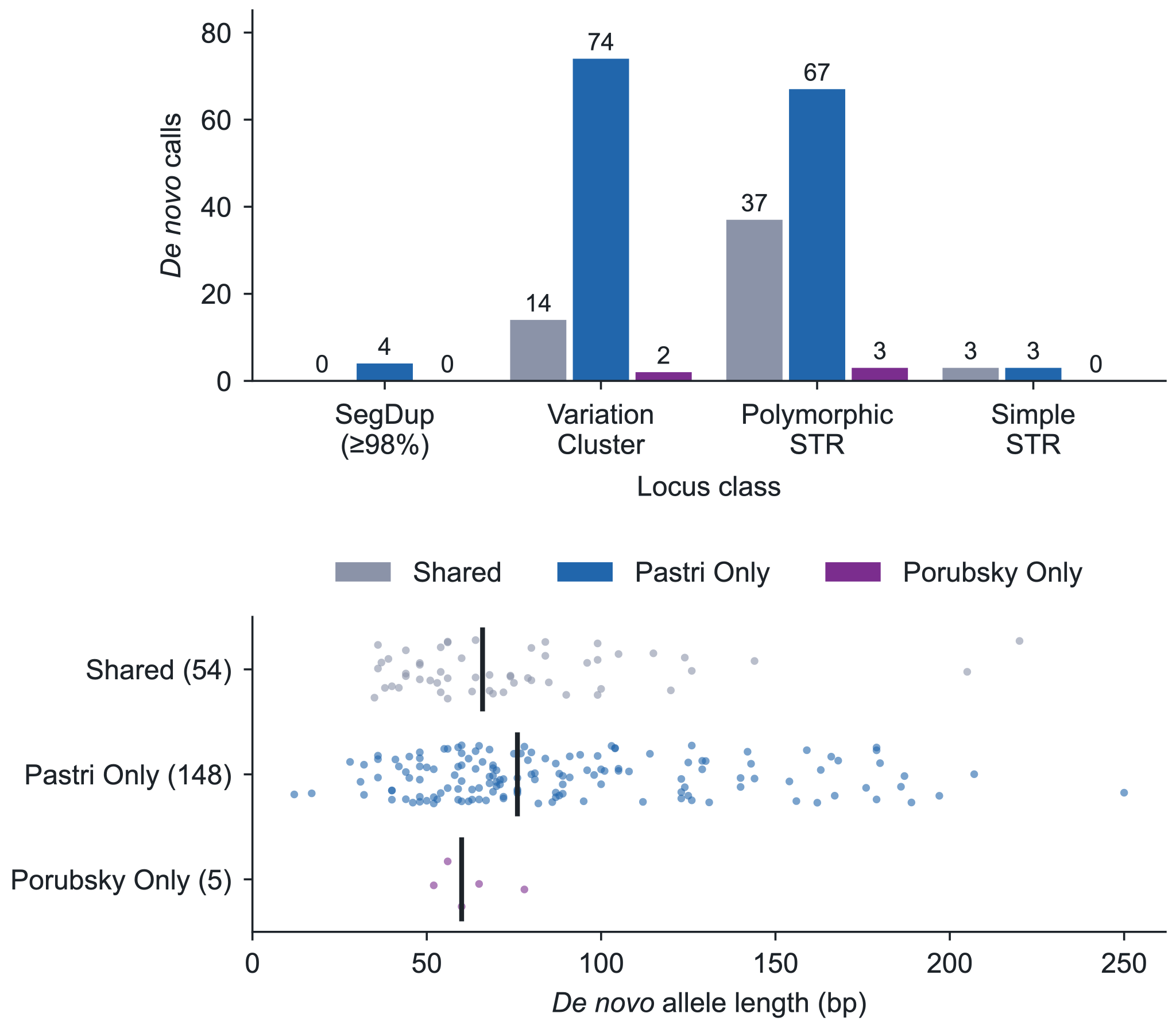

Locus categories and allele lengths for the 59 calls at our loci from previous callsets vs. 148 orthogonally-validated calls unique to our callset. *Pastri-Trio* is able to identify more *de novo* calls from variation clusters in particular, with the majority (74/90) of these calls being unique to our callset.

### Supplementary Fig. S13 - Paternal Share by Call Set

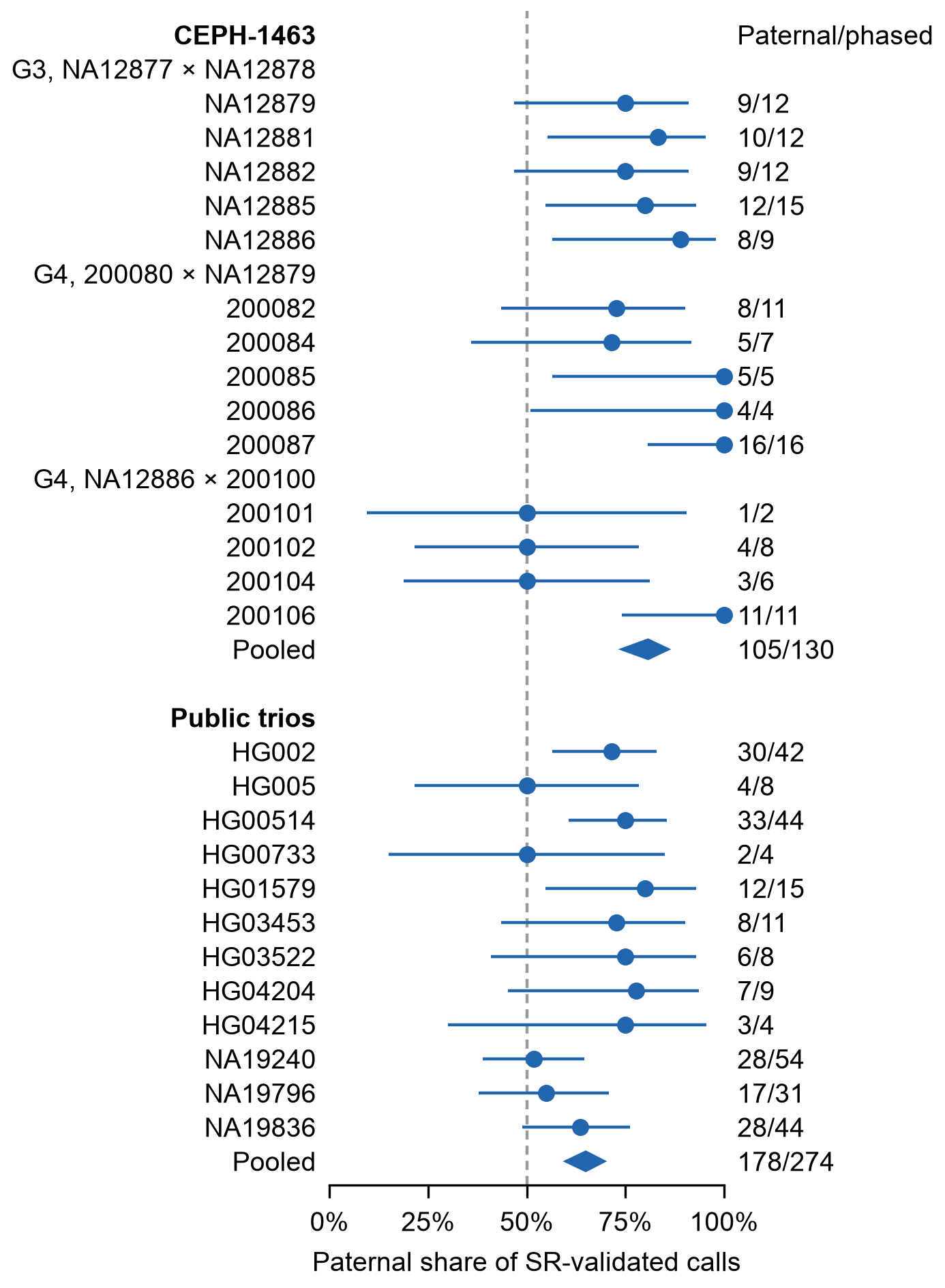
<http://10.120.16.67:9800/pastri/write_preprint/#04_paternal-share_ceph1463-public_sr-validated>

Paternal bias for DNMs found within each child of a trio, across all motifs. In CEPH-1463, 105/130 calls (80.8%) originated paternally, compared to 178/274 (65.0%) in our public trios.

### Supplementary Fig. S14 - Somatic Reads by Germline Longest Uninterrupted Run

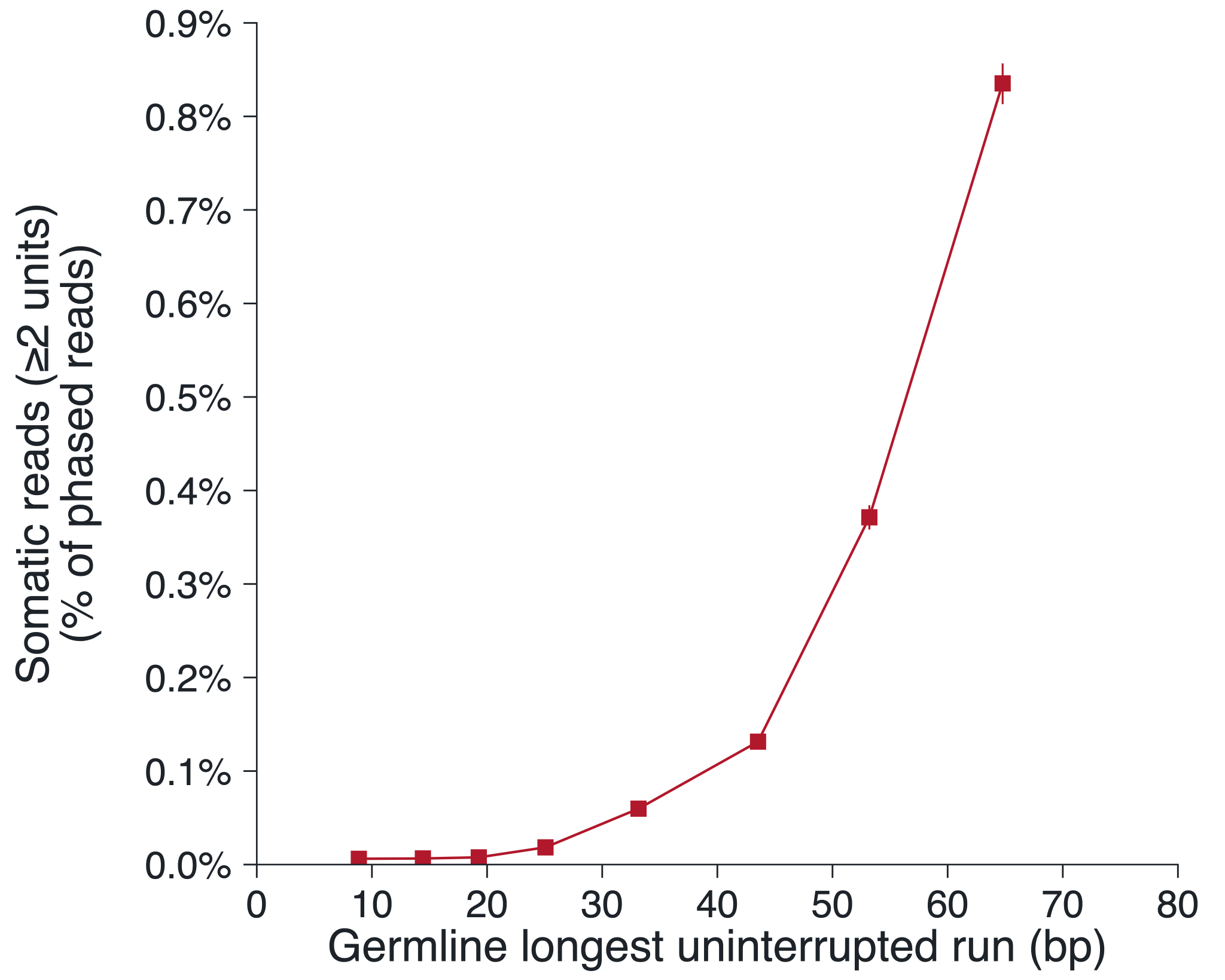

Somatic reads, deviating from the germline allele by at least 2 whole motif units in either direction, as a percentage of phased reads, by the germline's longest uninterrupted run (pooled across motifs). The germline was based on each haplotype's Pastri-called allele using its blood reads from SMaHT HiFi data of 14 donors. Somatic reads were assessed from non-blood tissues, at 325,061 catalog loci with an LUR of 6-80 bp, restricted to alleles passing the blood-germline QC (≥ 50% of blood reads at germline length, ≥ 10 tissue reads). LURs are binned as in **Fig. 5D**; points are pooled rates per bin at the bin's read-weighted mean LUR, with 95% locus-bootstrap intervals. The rate rises from 0.006% at 6-12 bp to 0.84% at 60-80 bp.

### Supplementary Fig. S15 - SHROOM2: germline-hypermutable, unstable across tissues (including testis)

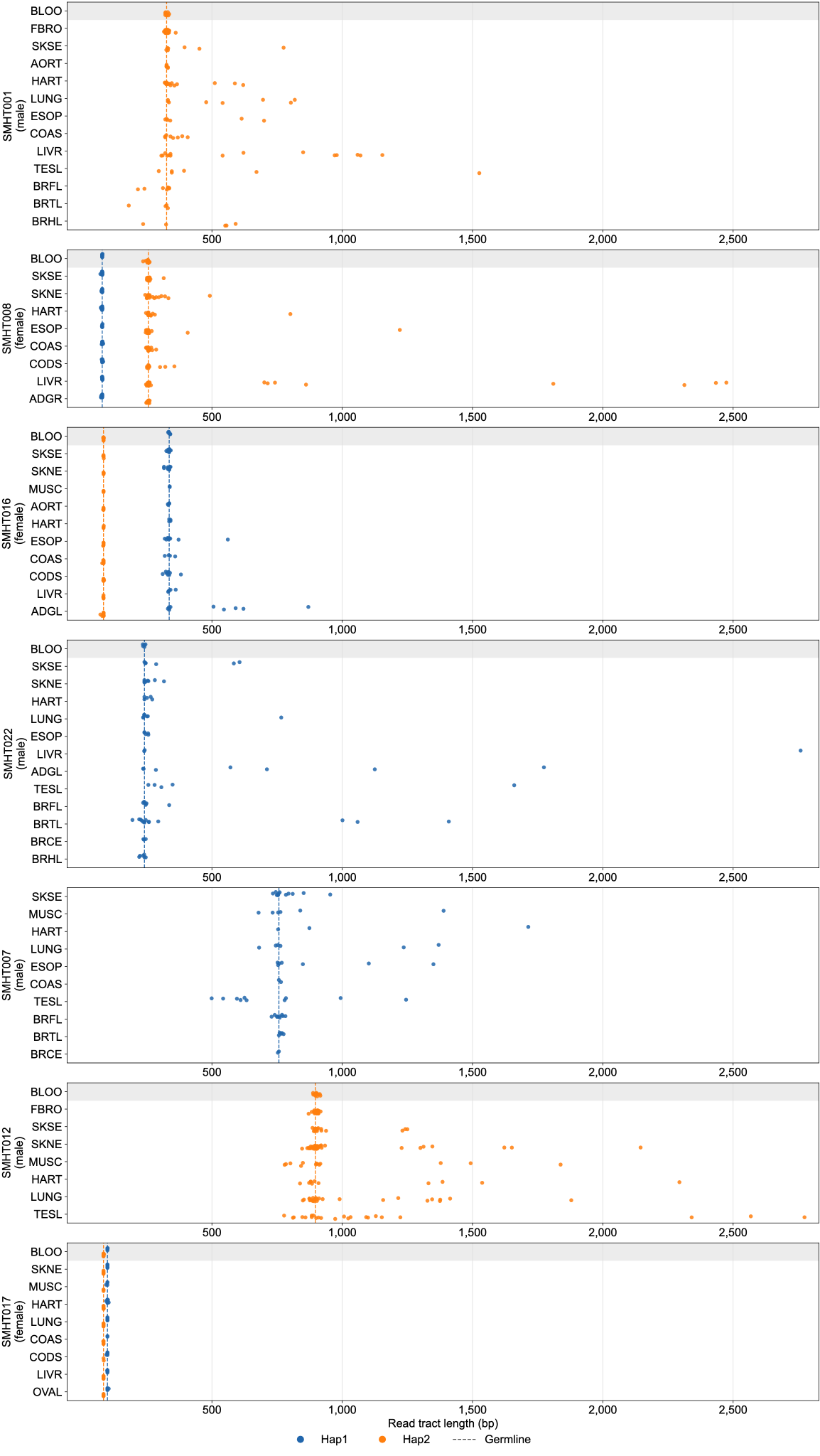

Using *Pastri-Trio*, we observed recurrent *de novo* mutations in CEPH-1463 at the AGAAT locus within the SHROOM2 intron at chrX:9,791,969-9,792,159, which were missing from prior callsets. The repeat also appeared somatically unstable across multiple tissues in SMaHT donors, with individual reads somatically expanding >1000 bp across donors.

### Supplementary Fig. S16 - KCNIP4: germline-hypermutable and testis-unstable

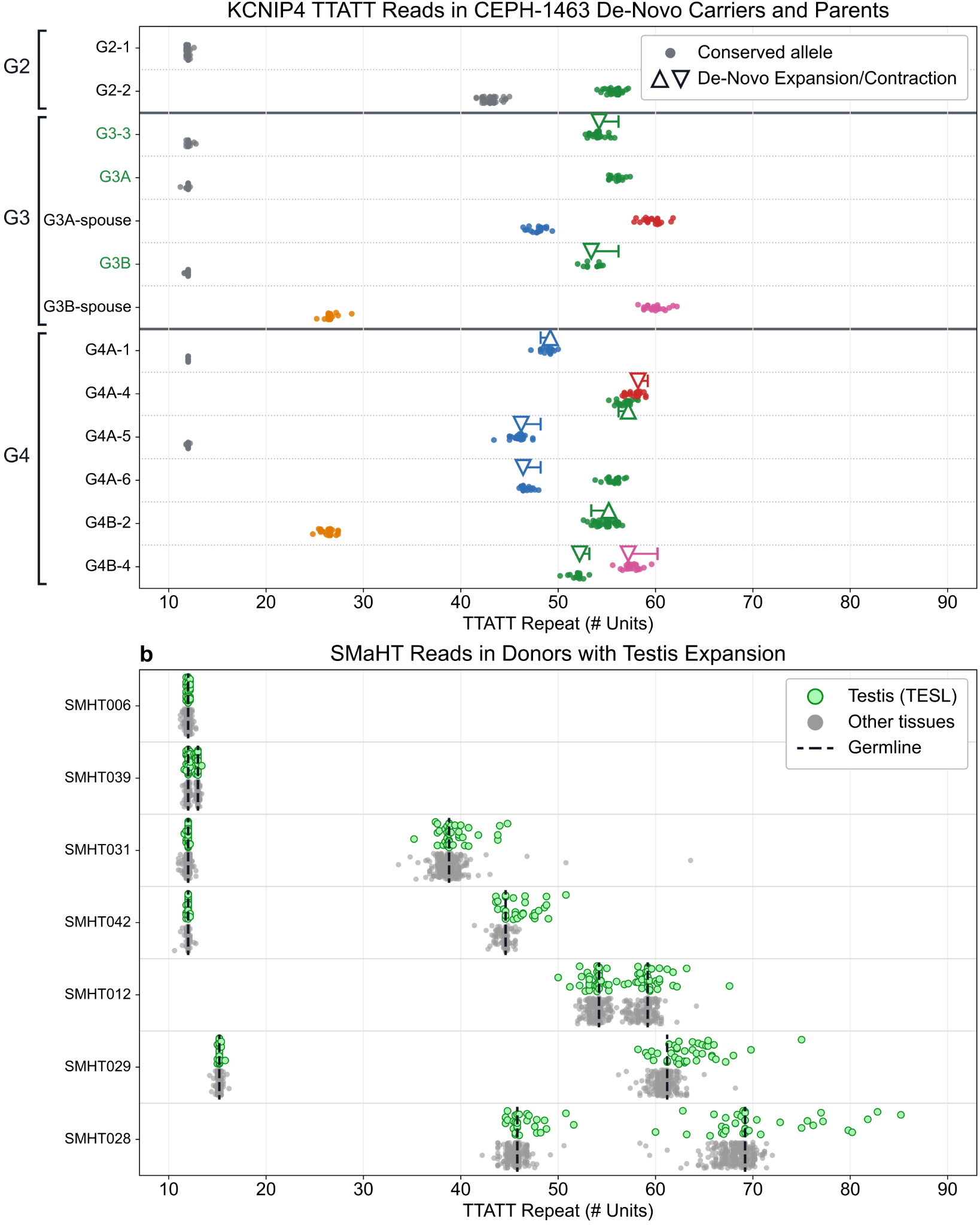

The TTATT repeat within the KCNIP4 locus (chr4:1.22 Mb) is germline-hypermutable across the CEPH-1463 pedigree, mutating 10 times across 18 transmissions. We find that the same locus also exhibits significant somatic instability within testis tissue in multiple donors from SMaHT p25. In SMHT029, 24 of 43 reads from their testis tissue on the long allele deviated at least 10 bp from germline (21 of them longer), against at most 5 of 61 in each of its other tissues.

### Supplementary Fig. S17 - Pathogenic Instability vs. Background, across cohorts

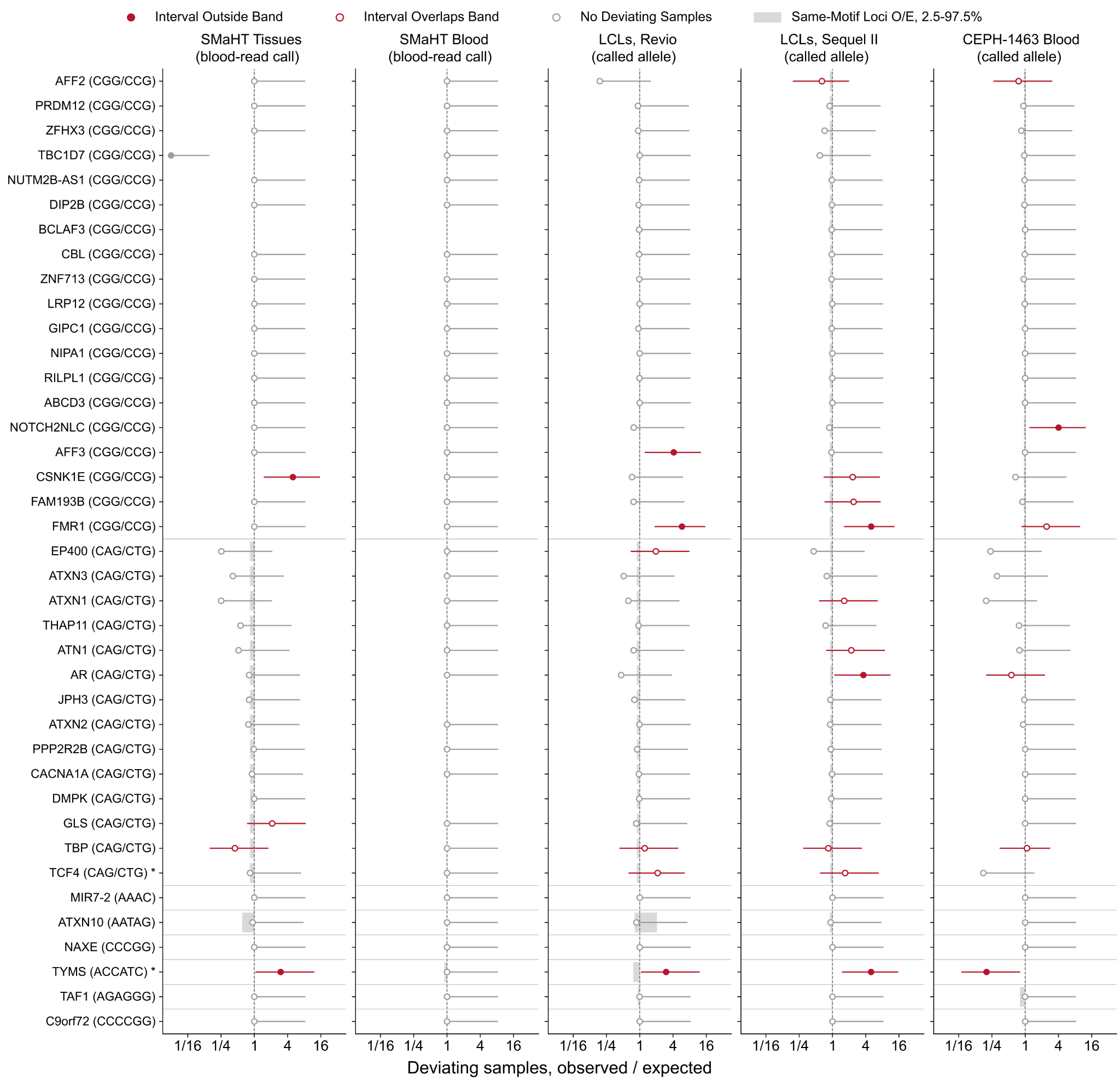

At matched motif size and allele length, disease loci did not appear more somatically unstable (compared to non-pathogenic loci) across our cohorts comprising lymphoblastoid cell lines (LCLs, from CEPH-1463 and HPRCr2), blood samples (SMaHT and CEPH-1463), and human tissues (SMaHT). Only 6 of 39 pathogenic loci lay above the background range of same-motif non-pathogenic loci (2.5–97.5th percentile) in at least one cohort: 2 in SMaHT tissues, 3 in each LCL cohort, 1 in CEPH-1463 blood, and FMR1 in both LCL cohorts.

### Supplementary Fig. S18 - Somatic Rate Ratio by Motif

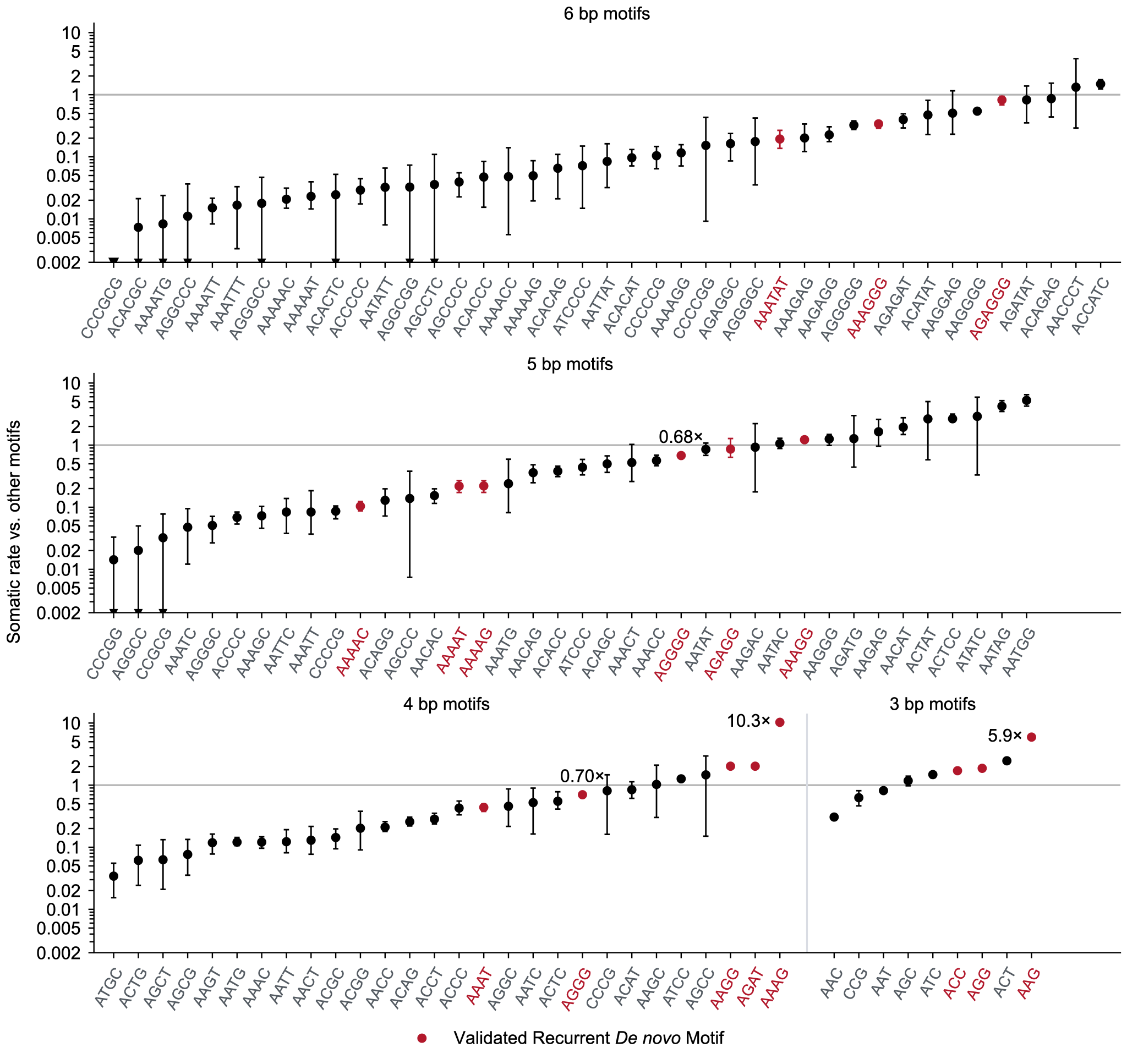

Somatic mutation rate of all 116 motifs covered by loci we analyzed, with motifs whose loci had more than 1 *de novo* mutation event called across our analyzed trios. AAAG (10.3×) and AAG (5.9×) showed the highest relative somatic rates.

### Supplementary Fig. S19 - Measuring Collapse/STR errors across 11 HG002 assemblies

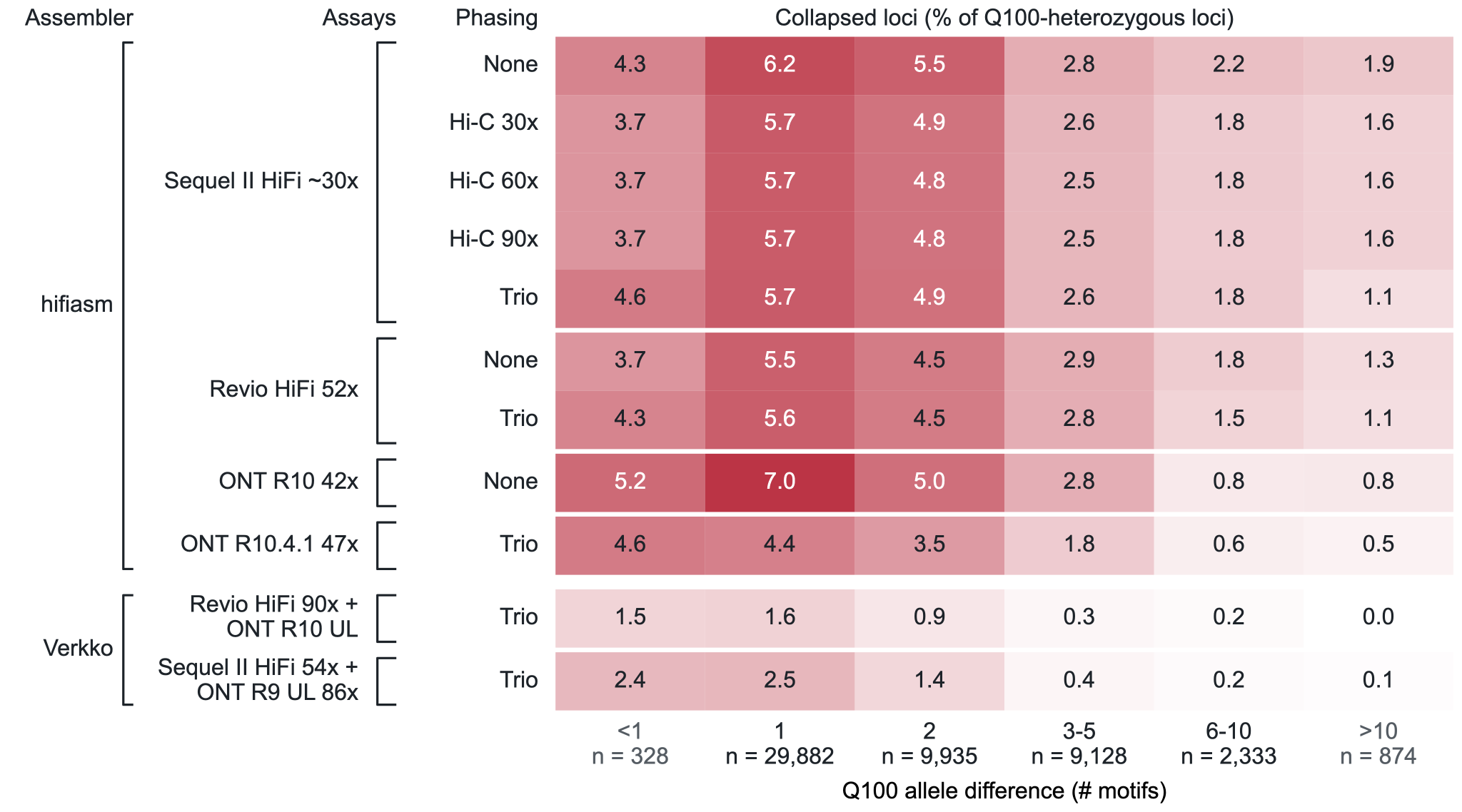
<http://10.120.16.67:9800/pastri/writesupps/#12_SX-collapse_assembly-collapse_hg002-11-builds_by-allele-difference>

Across 11 previously built HG002 assemblies, this shows the share of HG002 STR loci which are heterozygous in the Q100 assembly (52,480 autosomal loci, 3–6 bp motifs), but were collapsed by the corresponding assembly into one identical tract on both haplotypes. Loci were placed on each haplotype with *Pastri-Lift*.

### Supplementary Fig. S20 - *De Novo* Change Against the Transmitted Haplotype

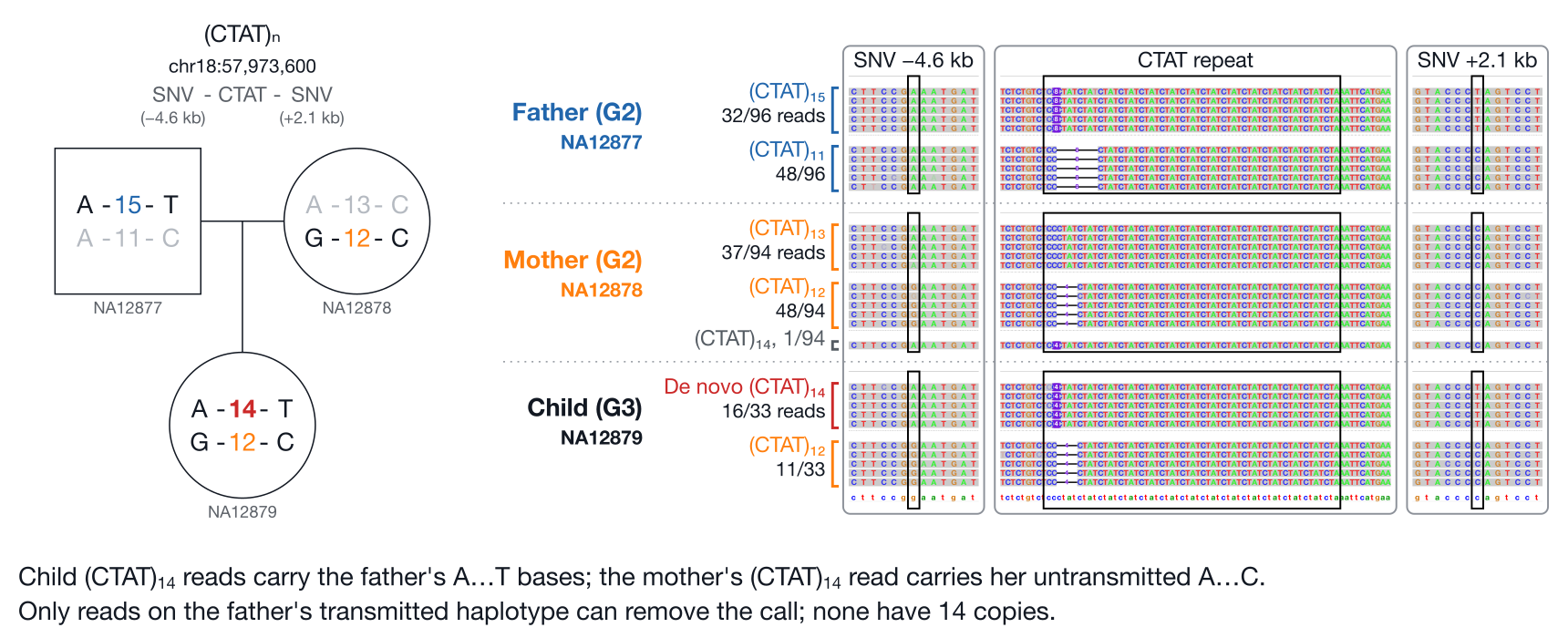
<http://10.120.16.67:9800/pastri/write_paper/#08_denovo-trio-slim_k1463-chr18-ctat_na12879>

In this example, a candidate *de novo* allele would be discarded by the previous pipeline’s filters, which filter any call that has a parental read with the same allele length as the *de novo* allele, regardless of whether phasing and transmission indicate the *de novo* allele could not have originated from the haplotype of that parental read. A maternal read from the A-13-C allele is used to flag this call, despite the child’s other inherited allele already coming from the mother, and the heterozygous sites on the allele matching a paternal allele (A / T).

### Supplementary Fig. S21 - HiFi Reads Two Units from Q100 Truth by Tract Length

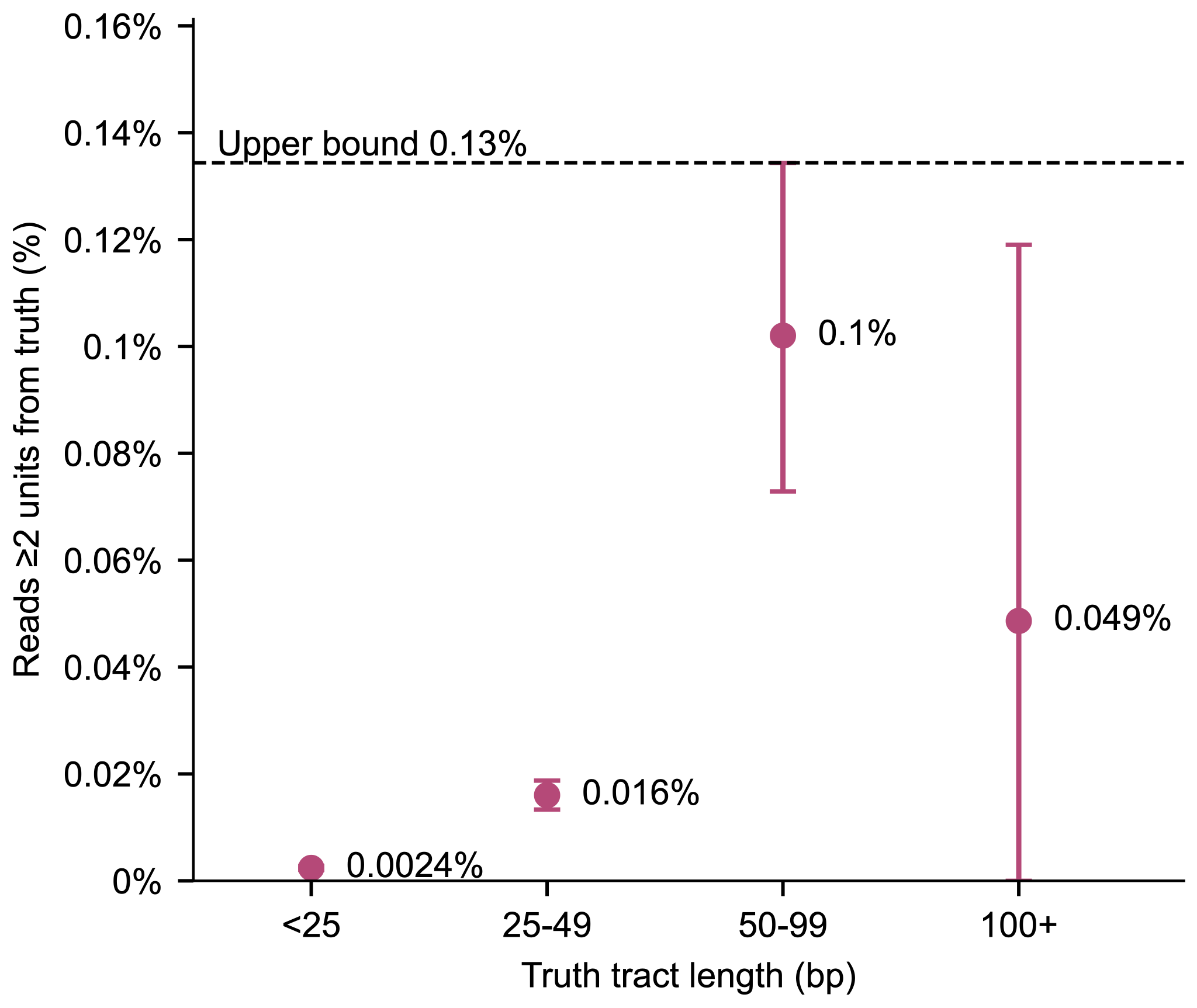

Percent of HG002 HiFi reads (GIAB, 48×) that deviate from their Q100 v1.1 allele by at least 2 whole motif units, at uninterrupted 3-6 bp tracts within our loci (autosomes, motifs pooled, 8.0 million reads). Rates are 0.0024% below 25 bp, 0.016% at 25-49 bp, and 0.10% at 50-99 bp. Error bars are 95% locus-bootstrap intervals, and the dashed line marks the largest upper bound of 0.13%.

### Supplementary Fig. S22 - SMaHT Germline Allele Lengths

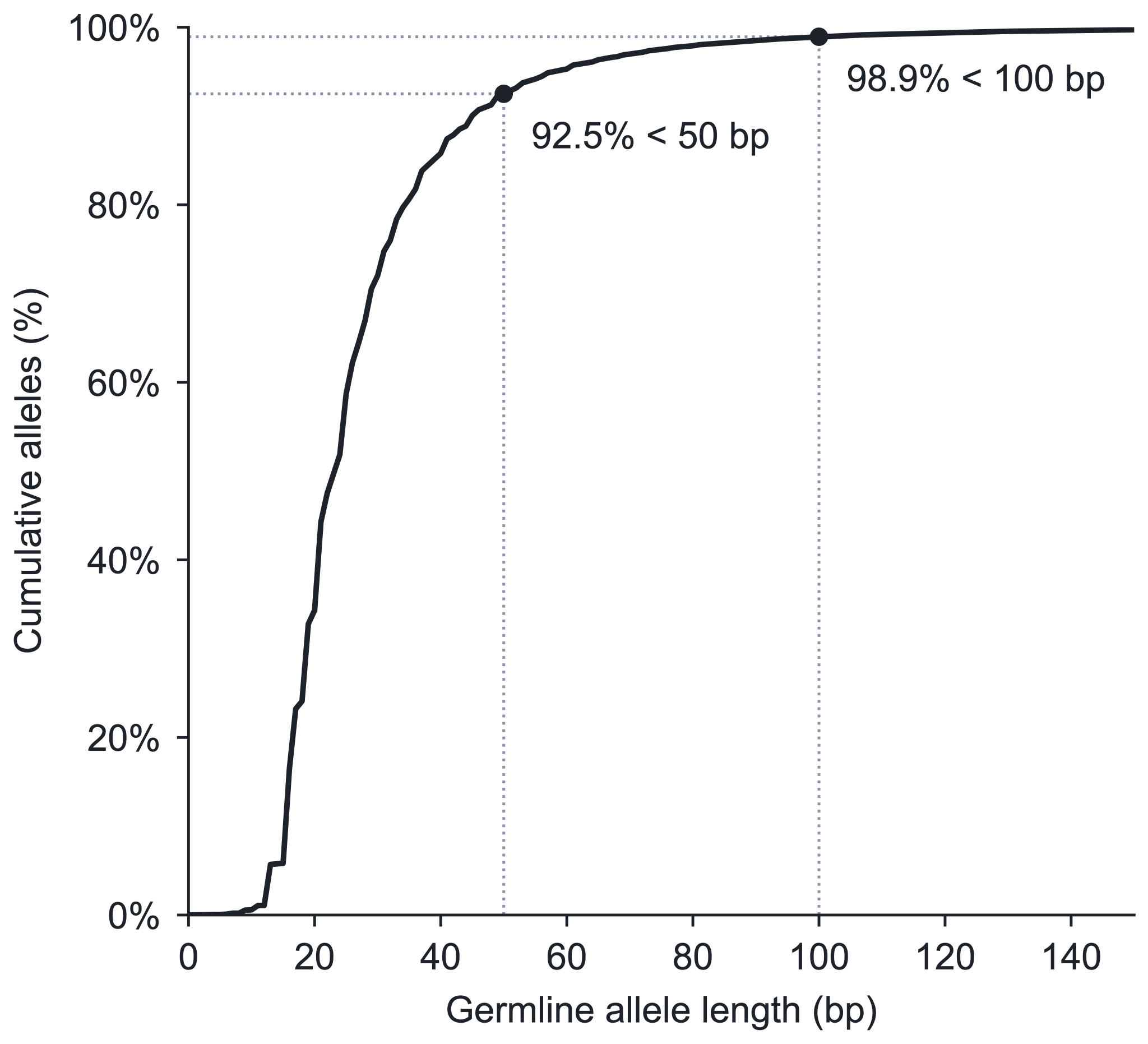

Across all loci in our 14 SMaHT donors with blood HiFi WGS data, 92.5% of germline alleles were shorter than 50 bp and 98.9% shorter than 100 bp; the 14 donors differed by under 0.2 points.
