## Supplemental Methods for "*Pastri*: Haplotype-resolved detection of short tandem repeat instability using personalized genome assemblies"

**Supplementary Methods**

S1. Catalog Construction

S1.1 Repeat Tract Growth

S1.2 Isolated Repeat Units

S2. Pastri-Lift Pipeline

S2.1 Identifying LocusClusters

S2.2 Anchor Search

S2.3 Flanking Chain Fallback

S2.4 Synteny Chain Rescue

S2.5 Interval Regrowth

S3. Pastri-Genotype

S3.1 Repeat Region Identification

S3.2 Paralog Filter

S3.3 False Duplications

S4. Per-Run Stutter Model

S4.1 Interrupted vs Uninterrupted Tract Deviation

S4.2 Locus Filtering

S4.3 Read Filtering

S4.4 Stutter Kernel Parameters

S4.5 Post-Repeat Substitutions

S4.6 Interruption Losses and Base Quality

S4.7 Recurrent Interruptions Introduced by HiFi and ONT

S5. Pastri-Trio

S5.1 Transmitted Haplotype

S5.2 Pastri-Trio Confidence Tiers

S6. De novo germline mutation calling

S6.1 G1 lineage

S6.2 De novo rates by longest uninterrupted run

S6.3 Comparison to the published CEPH-1463 pipeline

### S1. Catalog Construction

#### S1.1 Repeat Tract Growth

Loci boundaries were extended to include adjacent exact motif copies in their flanking sequence if they were in-frame (same rotation and periodicity). A gap of at most one motif length was tolerated if the adjacent run included ≤ 2 motif copies, while a gap of up to 10 bp (or 3 × motif length if longer) was tolerated to include uninterrupted runs of 3+ copies. A join was refused when the gap held a homopolymer of at least 6 bp or another repeat of at least 3 copies and 8 bp, and each side stopped at the first refused join or after 250 bp.

#### S1.2 Isolated Repeat Units

For repeat tracts of a single unit, we did not extend these across a gap longer than one motif length unless that gap was equivalent to a 1 bp substitution of the same motif. This extension decision was chosen based on substitutions forming the primary source of interruption polymorphisms within STRs in human populations (Ananda et al., 2014)*,* where an in-frame motif with a substitution would look like (CAG)(CAG)CAA(CAG). A lone repeat copy was allowed to serve as a bridge up to one time if its exclusion incorporated an additional run of at least 2 copies, to avoid generating arbitrarily long chains of degenerate repeats often found in low-complexity sequence.

### S2. Pastri-Lift Pipeline

Assembly-to-assembly alignment can often resolve germline sequences that are specific to one individual in multiple different ways that have equivalent alignment scores. This causes the same allele to be represented with different coordinates across different assemblies. Existing liftover tools handle this with different strategies for normalization of such indels (e.g. left-alignment, or maximal extension such as BCFtools/liftover; Genovese et al., 2024). Repeat callers such as LongTR account for deviations in an individual’s reference genome by “absorbing” nearby indels during read alignment to GRCh38 (via the *--indel-flank-len* parameter).

An input GRCh38 catalog was transferred to each assembly using Pastri-Lift, which identified groups of nearby tandem repeat loci between GRCh38-unique 50 bp anchors, aligned these anchors to the target personalized assembly, and then resplit the loci accordingly.

#### S2.1 Identifying LocusClusters

Each locus was first widened in GRCh38 coordinates to include additional repeat units that may have been defined outside of the original boundaries. Here we widened the locus’s boundaries while any 21-mer within the adjacent 250 bp flanks occurred among the repeat tract’s 21mers, up to 10 kb (adapted from Lu et al., 2021). We then compared against the UCSC simpleRepeats track, annotated by Tandem Repeats Finder (Benson, 1999), to also extend past any nearby encompassing VNTR.

#### S2.2 Anchor Search

For each target haplotype from a personalized assembly, all GRCh38-unique 50 bp anchors bounding any repeat locus or locus cluster were scanned across the haplotype. Anchors up to one-edit distance were tolerated, with a second copy within one edit distance of the best flagged the anchor as multi-copy.

#### S2.3 Flanking Chain Fallback

When an anchor was absent within one edit, had several copies, or the two anchors fell on different contigs or out of order, the LocusCluster was placed by chaining flank 21-mers. The 21-mers of 1 kb of GRCh38 outward from each widened edge (other catalog loci masked; 21-mers with more than 1,000 GRCh38 copies removed) were chained on the haplotype with minimap2's assembly-preset chaining parameters. A side was anchored when its best chain had more 21-mers than every competing chain more than 10 kb away, and both sides had to agree on contig, strand, and order. A placement's chain score was the number of chained 21-mers on its weaker side.

#### S2.4 Synteny Chain Rescue

A chain placement that lay outside the region between the nearest neighboring LocusClusters placed by single-copy anchors was rebuilt from the 21-mer hits inside that region. The rebuilt placement replaced the original only if it placed the LocusCluster, the member split succeeded, and its chain score was at least a minimum fraction of the original's. A placement inside the region on the opposite strand was left unchanged. We swept this fraction from 0% to 100% on nine HGSVC3 Verkko samples. Higher thresholds fixed fewer wrong-copy placements but broke fewer correct ones, and at every threshold Pastri-Lift’s liftover failure rate stayed below that of *paftools* and *impg*. Released runs used 96%, the lowest value giving at least ten wrong copies fixed per correct placement broken on five training samples (HG00512, HG00513, HG00731, HG00732, HG00733); on the held-out samples it fixed 1,167 wrong copies and broke 51 correct placements.

#### S2.5 Interval Regrowth

Members were split with WFA2 (Marco-Sola et al., 2023) using its default gap-affine scoring (mismatch 4, gap-opening 6, gap-extension 2). Each repeat indel was moved to its normalized placement, an indel that touched two members was assigned to one by motif phase, and insertions anchored at a tract edge counted toward that tract. Members whose GRCh38 interval was not itself a grown tract (STRchive and population-kept loci) kept their projected core.

### S3. Pastri-Genotype

#### S3.1 Repeat Region Identification

Each read's tract was extracted between the best matching anchor copies from the haplotype, rather than the original GRCh38 anchors, preventing reads from being unevenly penalized for germline deviations in anchors. Outside the pseudoautosomal regions, Pastri gave a male chrX or chrY locus one allele, copied from the haplotype that contained it, or called from all reads if the assembly left that haplotype unresolved. On HG002, calls were scored against Q100 truth tracts over the anchor-matched window rather than the catalog interval, so call and truth covered the same bases.

#### S3.2 Paralog Filter

As reads were aligned to each assembly haplotype separately, a read could align to a locus on one haplotype that best matches a paralog on the other haplotype. If a read’s primary alignment did not encompass the locus on the assigned haplotype, the read was removed from genotyping at that locus.

#### S3.3 False Duplications

A personalized assembly can occasionally duplicate sequence originating from one region twice due to misassembly. This causes a haplotype's reads to be split between these near-identical copies, with the Paralog Filter (S3.2) dropping reads aligned to the other copy. Pastri-Genotype therefore took, per haplotype, a list of catalog loci in extra-copy regions and kept the read's record on the other haplotype at those loci. The lists came from our false-duplication scan with the following steps:

1. Candidate regions: *LocusClusters* whose two 50 bp anchors each occurred at least twice on the haplotype and more often than on any other haplotype of its comparison set (the family's other assemblies plus the 20 HGSVC3 Verkko haplotypes); multi-copy anchors that occurred on every haplotype were considered segmental duplications and were not flagged.
2. Copy count: we mapped each candidate region to every haplotype of the set (*minimap2 -x asm5 -N 10 -p 0.5), counting copies that covered at least half the region.*
3. Depth: we aligned all of the individual's HiFi reads to that haplotype and measured depth over each copy relative to the flanking depth (mosdepth, all reads).
4. Loci: we listed every catalog locus inside a region with an extra copy for that haplotype.
5. A region was flagged as a false duplication if its copies each supported 0.2–0.8 of the flanking depth and summed to under 1.5× depth. Flagged regions covered under 0.07% of loci per haplotype.

### S4. Per-Run Stutter Model

#### S4.1 Interrupted vs Uninterrupted Tract Deviation

On held-out autosomes, we compared reads differing from Q100 by exactly one motif unit at interrupted tracts with those at uninterrupted tracts of the same motif length and Q100 tract length (Mantel-Haenszel rate ratio over the strata that contained both), with 95% intervals from 1,000 bootstrap replicates that reweighted each locus by a Poisson(1) draw. The HiFi comparison included 22,070 interrupted and 88,116 uninterrupted loci; ONT included 22,069 and 88,228.

#### S4.2 Locus Filtering

For all loci, we considered the maternal haplotype tract ± 250 bp of flank and aligned this sequence to both haplotypes with *minimap2*, keeping secondary alignments. Any alignments that were not within the window of sequence from the maternal locus itself were counted as a copy if they aligned to >90% of the considered sequence window with >85% matching bases. A locus was removed when a paternal copy had a whole-unit tract change that no maternal copy had.

#### S4.3 Read Filtering

For each locus, we considered every read whose primary alignment to the maternal haplotype spanned the repeat tract plus 20 bp of flank on each side. We then looked up the same read in the paternal alignment. The read was considered mismapped if its alignment did not overlap with the paternal copy of the same locus and scored higher than the maternal alignment.

#### S4.4 Stutter Kernel Parameters

To model stutter rates with respect to run length, the whole-unit expansion/contraction (u/d), partial-unit expansion/contraction (p^+^/p^-^), and whole-unit geometric step (
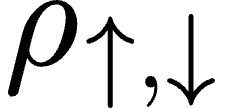
<https://saxarona.github.io/mathjax-viewer/?input=%5Crho_%7B%5Cuparrow%2C%5Cdownarrow%7D#0>) parameters were chosen to be functions of L (length of uninterrupted run in number of motif copies). Specifically, they were logistic in log(L) to smoothly bound the rates between 0 and 1 and allow for L-BFGS-B maximum likelihood fitting to search without bound and never produce a negative rate. During each step of L-BFGS-B, each geometric was renormalized over its support and the total rate (u + d + p^+^ + p^-^) was capped at 0.999; if it exceeded this, the four rates were scaled down together. The parameters σ↑ and σ↓ were chosen to be constants.

#### S4.5 Post-Repeat Substitutions

For each spanning read, we counted substitutions in the 20 bp immediately before and after the Q100 tract, in sequencing direction. Short-read substitution rates rise with read position regardless of context, so we computed the expected count in each window using plain-sequence control intervals (same length, 50-1000 bp away, no homopolymer ≥ 5 bp or short tandem repeat), binned by the base's offset from the read's first sequenced base (10 bp bins). We reported the ratio of observed-over-expected after the tract versus before it, per platform and tract-length bin, with 95% intervals from 500 Poisson-reweighted locus bootstrap replicates.

#### S4.6 Interruption Losses and Base Quality

At homozygous loci, we compared each read with the Q100 truth interruptions of its haplotype. A read lost an interruption when the read bases aligned to it were absent or were replaced with repeat units. The loss was a single-base substitution when the read segment had the interruption's length and differed from it at one base (e.g. CAA read as CAG). We took base quality at the interruption as the mean Phred quality of the read bases aligned to it, and flagged reads below Q30. For comparison, we sampled up to 5 unchanged reads per locus and haplotype at loci whose truth contained an interruption. The Q30 gate flagged 78.0% of HiFi (n = 858) and 95.7% of ONT (n = 3,328) single-base substitution losses, against 4.9% and 5.6% of unchanged reads.

#### S4.7 Recurrent Interruptions Introduced by HiFi and ONT

We scanned reads for non-motif segments introduced inside truth runs, and defined a site by its locus, the introduced sequence, and its distance from the nearest end of the run. A site was recurrent on a platform when at least 3 reads supported it and their count exceeded a binomial background (α = 0.01 across all tested sites), estimated per motif length, longest homopolymer in the unit, whole or partial unit, run interior or end, and substitution or length change. A site was shared when it was recurrent on HiFi or ONT, supported by at least 2 reads on the other platform, and covered by at least 10 reads of each. We removed 13 sites whose supporting long reads split between HipHap-assigned haplotypes differently from the locus's assigned reads (binomial p < 0.01), as candidate real alleles, leaving 3,315 shared sites. We counted Illumina and Element reads with the same introduced segment at the same position but did not use them to filter sites; at 2,776 sites (83.7%), no short read supported the new sequence.

### S5. Pastri-Trio

#### S5.1 Transmitted Haplotype

We phased each parent's heterozygous SNVs into phase blocks using its HiFi reads. In each block, the transmitted haplotype was the one supported by most of the child's reads (at least 2), and the same SNVs assigned each parental read to the transmitted or untransmitted haplotype. If most of the transmitted-haplotype reads supported one of the parent's two alleles, the parental read filters used only the transmitted-haplotype reads (2,093 of 2,508 G3 calls); otherwise we used all of the origin parent's reads.

#### S5.2 Pastri-Trio Confidence Tiers

Each call was given one confidence tier. A call was *Contradicted* if a parent had a short read within 1 bp of the *de novo* allele, the read-based and assembly-based phasing assignments disagreed, or G4 transmission contradicted the *de novo* haplotype. Otherwise, it was *Validated* if it passed the short-read check or short reads could not assess it and G4 transmission was consistent, and *Unvalidated* if neither held. The criteria below were QC flags and did not change the tier:

- Child reads: no child read at exactly the allele length, or fewer than 3 such reads
- Parental depth: a parent with fewer than 30 spanning reads
- Parental short reads: a parent with at least 2 unexplained short reads (≥ 5% of its spanning reads) at a call the short-read check could not assess
- Parental HiFi reads: either parent's reads supporting the new sequence at ≥ 5%
- Siblings: at least 2 siblings with at least 2 reads each supporting the new sequence
- Transmission: an unresolved transmitted haplotype (S5.1)
- Assembly: a false duplication on the call's haplotype (S3.3)
- Haplotype depth: fewer than half as many spanning reads on the child's lower-depth haplotype as on the other

### *S6. De novo* germline mutation calling

*Pastri-Genotype* was run using the previously documented assemblies for CEPH-1463 G3 and the public trios; G4 was called from reads aligned to GRCh38.

#### S6.1 G1 lineage

The called allele of the transmitted haplotype was compared with G1 genotypes called by Pastri. We QC-flagged calls whose allele was present in a G1 grandparent, as well as calls where a parental Pastri allele genotype disagreed with its assembly, or the same occurred between the child’s Pastri allele and assembly.

#### S6.2 *De novo* rates by longest uninterrupted run

De novo events were binned by the longest uninterrupted run of the origin parent's transmitted allele, with origin from read SNVs. Non-event transmissions had no read-based origin, so the denominator binned each transmission by the closer-length allele of the parent on the child's haplotype.

#### S6.3 Comparison to the published CEPH-1463 pipeline

We replicated the *TRGT* + *TRGT-denovo* pipeline of Porubsky et al. (2025) on the five CEPH-1463 G3 trios with GRCh38-aligned HiFi reads over our 3-6 bp catalog, to determine where the previous pipeline filtered calls that *Pastri-Trio* retained. The versions listed were *TRGT v0.7.0* and *TRGT-denovo v0.1.3*; we used *TRGT v0.7.0* and *TRGT-denovo v0.1.2* at default settings (50 bp flanks, parental quantile 1.0), as *v0.1.3* was not available on GitHub. The table below compares each stage with *Pastri-Trio*.

| **Stage** | **Porubsky et al. 2025** | ***Pastri-Trio*** |
| --- | --- | --- |
| **Callset Generation** | | |
| Read alignment | GRCh38 | Aligned to each PGA haplotype separately;  Reads assigned to haplotypes by HipHap |
| Allele genotyping | *TRGT* on GRCh38 | *Pastri-Genotype* (PGA allele, with read-based fallback when reads diverge from assembly) |
| Parental haplotype assignment | Informative SNVs within 500 kb in the same HiPhase block; reported after filtering | Phased SNVs, with HipHap as fallback; used by the filters below |
| **Candidate Filters** | | |
| Minimum depth | ≥ 10 HiFi reads in the child and both parents | |
| Child read support | ≥ 2 reads (and ≥ 20%) of the child's reads that align to the de novo allele better than every parental read, **using GRCh38 flanks** (*TRGT-denovo*, quantile 1.0) | ≥ 2 reads (and ≥ 20%) of the child's reads on the de novo haplotype, closer in length to the new allele than to the transmitted allele; **142 SR- or G4-validated G3 calls made only by *Pastri-Trio*** |
| Unique de novo length | Removed when *de novo* allele matches either parental allele length and the other allele also matches either from the other parent | Not applied; parent of origin comes from phasing |
| Length change | De novo allele length differs from the parental alleles | Child allele differs from both of the transmitted parental alleles |
| Parental reads | < 5% of parental reads at the de novo allele | < 5% of the origin parent's transmitted-haplotype reads support the new sequence (all parental reads if transmission unknown) |
| Disputed origin / phasing | Not applied | Filtered if read-based phasing conflicts with assembly haplotypes |
| **Validation** | | |
| Short reads: child | ≥ 1 child Element read within 1 bp of the de novo length | |
| Short reads: parents | No parental read within 1 bp | No parental read within 1 bp, excluding reads that are confidently phased to the untransmitted allele |
| Short reads: assessable calls | Reads fully spanning the locus at MAPQ 60 (80 of 613 STR calls assessable) | Allele < 120 bp and ≥ 10 spanning short reads in each member (at least half at MAPQ 60) |
| G4 transmission | Calls in NA12879 and NA12886 required to be transmitted to ≥ 1 G4 child | G4 children inheriting the de novo haplotype support the allele and none lack it; used as validation only |
| Recurrent loci | Kept only if every pedigree member has ≥ 10 HiFi reads, then reviewed in IGV | ≥ 2 CEPH-1463 individuals with calls, ≥ 10 HiFi reads in each affected trio, no pedigree-wide depth rule; manual IGV review |

Ananda, G., Hile, S. E., Breski, A., Wang, Y., Kelkar, Y., Makova, K. D., & Eckert, K. A. (2014). Microsatellite interruptions stabilize primate genomes and exist as population-specific single nucleotide polymorphisms within individual human genomes. *PLoS Genetics*, *10*(7), e1004498.

Benson, G. (1999). Tandem repeats finder: a program to analyze DNA sequences. *Nucleic Acids Research*, *27*(2), 573–580.

Genovese, G., Rockweiler, N. B., Gorman, B. R., Bigdeli, T. B., Pato, M. T., Pato, C. N., Ichihara, K., & McCarroll, S. A. (2024). BCFtools/liftover: an accurate and comprehensive tool to convert genetic variants across genome assemblies. *Bioinformatics (Oxford, England)*, *40*(2), btae038.

Lu, T.-Y., Human Genome Structural Variation Consortium, & Chaisson, M. J. P. (2021). Profiling variable-number tandem repeat variation across populations using repeat-pangenome graphs. *Nature Communications*, *12*(1), 4250.

Marco-Sola, S., Eizenga, J. M., Guarracino, A., Paten, B., Garrison, E., & Moreto, M. (2023). Optimal gap-affine alignment in O(s) space. *Bioinformatics (Oxford, England)*, *39*(2), btad074.
